# Genetic mapping of diapause termination in *Cydia pomonella*

**DOI:** 10.64898/2026.12.15.770991

**Authors:** Christian Oehlmann, David G. Heckel, Lea Dörsam, Peter Neulichedl, Jörg T. Wennmann, Roland Zelger, Katrin Janik, Johannes A. Jehle

**Affiliations:** Julius Kühn Institute (JKI) - Federal Research Centre for Cultivated Plants, Institute for Biological Control, Schwabenheimer Str. 101, 69221 Dossenheim, Germany; Laimburg Research Centre, Functional Genomics, Laimburg 6 - Pfatten (Vadena), 39040 Auer (Ora), BZ, Italy; Max Planck Institute for Chemical Ecology, Hans-Knöll-Str. 8, 07745 Jena, Germany; Laimburg Research Centre, Plant Protection, Laimburg 6 - Pfatten (Vadena), 39040 Auer (Ora), BZ, Italy

## Abstract

Diapause is a period of reduced growth and metabolic activity in an insect’s life cycle to overcome adverse environmental conditions, while its termination is characterized by the continuation of suspended development. As codling moth, *Cydia pomonella*, has one of the longest diapause termination phases known for Lepidoptera, which tremendously contributes to its capacity as the most important insect pest in pome fruits, the chromosomal influence was analysed using extensive crossing experiments of early (ES) and late (LS) pupating selection lines (Oehlmann et al., 2025). By mapping quantitative trait loci (QTLs) we demonstrate the influence of the Z chromosome. Full genome sequence comparisons of ES and LS further revealed a large Z chromosomal inversion potentially affecting one of the diapause phenotypes. Furthermore, chromosome 4 of *C. pomonella* was identified to have a significant impact on diapause termination. There, a novel clock gene called ‘*paratim*’, which is a paralogue of *timeless,* was discovered. These findings provide the genetic basis for further mapping and functional studies of candidate genes regulating the salient variation of codling moth diapause.

## Introduction

Winter diapause (= hibernation) of insects is a prolonged developmental arrest that allows overcoming low temperatures and harsh weather conditions during an insect’s life cycle. Insect diapause is conceptually divided into three phases (Koštál, 2006): the pre-diapause, the diapause itself and the post-diapause. According to this concept, the state of diapause is further divided into: (i) initiation, during which direct development ceases (usually followed by endogenous regulated metabolic suppression); (ii) maintenance, when the insect survives through most of the unfavourable period due to the persistent endogenous developmental arrest; and (iii) termination, which prepares the insect for the upcoming favourable conditions by loosening the endogenous developmental arrest. The duration of termination within an insect species varies. Some species, e.g. *Cydalima perspectalis* (Poitou et al., 2020) or *Ostrinia furnacalis* (Yang et al., 2014), have a rather fixed diapause duration, of about a week to a month, respectively, prompting the hibernating populations to synchronise the population´s development (Denlinger, 2022; Koštál, 2006). Short diapause termination phases are advantageous if food availability is limited in time and/or the populations needs a high density of individuals for reproduction.

An example for an unusual high temporal variability in diapause termination is the codling moth (CM), *Cydia pomonella* (Lepidoptera: Tortricidae), which diapause termination period under field conditions can last up to three months (Oehlmann et al., 2025). CM is a major pest of apples, pears, nashis, quinces and walnuts, which larvae feed inside the developing fruit. It is distributed across temperate regions worldwide (Beers et al., 2003; Franck et al., 2007; Jiang et al., 2018; Thaler et al., 2008). It overwinters in its final larval stage, before it pupates in next spring (Riedl, 1983). The mostly facultative diapause of CM is usually induced by external factors, such as short day lengths and low temperature (Ashby & Singh, 1990; Riedl, 1983), though a small proportion may also exhibit an obligatory univoltine lifecycle with a genetically fixed diapause after one generation (Steinberg et al., 1988). CM has one of the longest diapause termination phases known for Lepidoptera, ranging from early March up to the end of June in Central Europe (Oehlmann et al., 2025).

We have developed a system to study diapause termination under semi-field conditions, by observing pupation of diapausing CM larvae in glass tubes stored outside and exposed to natural light and temperature conditions. Thereby, the individuals are expected not to lose their adaption to environmental diapause terminating factors present in the field. By using this system, two CM strains, the Early Strain (ES) and the Late Strain (LS), which differed in diapause termination by up to three months were established. Both strains originated from a single field colony in South Tyrol and were selected over 15 years by inbreeding the earliest (for the ES strain) and the last (for the LS strain) pupating individuals each year (Oehlmann et al., 2025). By extensive crossing and backcrossing experiments between ES, LS and the F1 progeny we studied the underlying chromosomal influence on diapause termination in CM and predicted the involvement of the (i) Z chromosome, (ii) one or more autosomes, and (iii) a non-chromosomal factor (Oehlmann et al., 2025).

Current research on the molecular basis of diapause termination is diverse. It is generally accepted, that circadian clock genes are tightly intertwined with the regulation of diapause. Interacting feedback loops formed by core oscillator genes, including period*, cycle, cryptochrome2, clock* and *timeless* are entrained by daily light-dark cycles which - in many insects - influence the diapause state (Gotthard & Wheat, 2019; Ikeno et al., 2010; Kozak et al., 2019; Meuti & Denlinger, 2013; Ragland et al., 2019). Among these genes, it has been shown that *timeless* is a key player in the diapause induction of *Helicoverpa armigera* (Liu et al., 2023). It was found, that the Timeless protein levels exhibit rhythmicity based on day and night, and was sensitive to photoperiod and temperature. Knockout of *timeless* resulted in disrupted expression of other core clock genes, suggesting that an intact circadian network is required for proper progression into diapause (Liu et al., 2023).

Next to single genes, structural variations are able to influence diapause (Jin et al., 2024; Peng et al., 2024). For example, it was shown that a six Megabases (Mb) inversion on the Z chromosome is associated with diapause termination (Jin et al., 2024). This study compared a non-diapausing strain from northern China with a diapausing strain from southern China. Within the inversion, 33 genes were found that had non-synonymous mutations (mutations that change the amino acid sequence of the protein), including *period*, *clock* and *cycle*. Knocking out these three clock genes altered the diapause termination behaviour.

The aim of this study was to further map the genetic factors responsible for the large variation in diapause emergence time of the CM, using the F1 and F2 progenies of the previously described crossings and back crossings between ES and LS (Oehlmann et al., 2025). As there is no crossing over in female Lepidoptera (Heckel, 1993), we used male-informative F1 backcrosses to map quantitative trait loci (QTLs) on the Z chromosome and female-informative F1 backcrosses to screen for autosomes carrying a quantitative trait. Furthermore, we sequenced the whole genomes of ES and LS and discovered a new paralogue of the *timeless* clock gene, termed *paratim*.

## Material and Methods

### CM strains and populations used

The *C. pomonella* Early Strain (ES) and Late Strain (LS), their F1 and F2 progeny from various crossing and backcrossing experiments were used. ES and LS derived from one field population in northern Italy and being under continued laboratory selection for early and late pupation over 15 years. All strains are described in detail in (Oehlmann et al., 2025).

### DNA extraction and Nanopore sequencing of ES and LS

Twenty diapausing larvae of each of the ES and LS strains were randomly selected for DNA extraction. After larvae were frozen at -80 °C to ensure death, they were transversally cut into half, and the anterior halves were grinded under the addition of liquid nitrogen until homogenization. The homogenates were divided (∼80-100 mg each) into several Eppendorf vials and were either frozen at -20 °C until further use or directly subjected to DNA extraction. DNA was purified using the Monarch HMW DNA Extraction Kit for Tissue #T2060L (New England Biolabs). Concentration of DNA was measured using a Quantus™ Fluorometer (Promega, Wisconsin, WI, USA) using Quanti Fluor® ONE dsDNA system and the extracts of each strain were pooled.

Library preparation was done using Ligation Sequencing Kit (SQK-ULK114, Oxford Nanopore Technologies, Oxford, UK) according to manufacturer’s protocol. All clean-up steps during library preparation were conducted using Agencourt AMPure XP beads (Beckman Coulter, Indianapolis, IN) according to manufacturer’s protocol. Sequencing libraries were loaded on FLO-MIN114 (R10.4.1) flow cells on a MinION Mk1b device (Oxford Nanopore Technologies, Oxford, UK). The device was connected to a NVIDIA Jetson Xavier AGX Developer Kit (NVIDIA, Santa Clara CA, USA) running on Ubuntu (version 18.04.6) as operating system and serving as a control unit for the MinION Mk1b (Lim et al., 2024). Each sample was run on two flowcells producing around 15 GB of data for each of the strains.

### Whole genome assembly and quality assessment

Basecalling was performed in Guppy v4.5.3 (Oxford Nanopore Technologies). *De novo* whole genome assembly was done using flye (version 2.9.6-b1802) (Kolmogorov et al., 2019) with default parameters on 20 threads. Busco (v.5.5.0) (Simão et al., 2015) was used to calculate Benchmarking Universal Single-Copy Orthologs (BUSCO) scores of the polished assembly comparing to the lepidoptera_odb10 database. Next to the assemblies of the ES and LS, BUSCO genes were scored on the current *Cydia pomonella* reference genome iLCydPomo1 (GCA_033807575.1; Nov 11 2025), hereafter referred to as “Wapato2018A”. Since the Z chromosome was already identified to be involved in diapause termination, Z chromosomes of ES and LS were investigated for structural variations using D-GENIES (Cabanettes & Klopp, 2018).

### Mapping of inversion on the LS Z chromosome

Since the mapping of Z chromosomal contigs of ES and LS suggested a possible inversion within the LS Z chromosome, a second, more curated assembly of the ES and LS Z chromosomes was produced. Nanopore reads were quality assessed using *NanoPlot* (v 1.42.0) (De Coster et al., 2018) and filtered with *Filtlong* (v0.3.1) (Wick & Menzel, 2019) to retain reads longer than 3 kb with a minimum quality score of Q15. Filtered reads were mapped against the Wapato2018A reference genome using *Minimap2* (v 2.28) (Li, 2018) and only reads mapping to the Z chromosome were extracted using *SAMtools view* (v 1.22). The extracted reads were mapped against an in-house *C. pomonella* (CpS) Z-chromosome reference sequence (uploaded under BioProject number PRJNA1513154, Fan et al. unpublished). Afterwards, only mapped reads were extracted. The resulting reads were de novo assembled with *Flye* (v 2.9.6) under default parameters. Assembly polishing was performed using Illumina short reads and *Pilon* (v1.20) under default parameters for two consecutive rounds. Assembly quality and polishing improvement were assessed after each polishing cycle using *Quast* (v 5.3.0). Mapping statistics can be found in Supplementary Table S1. The assembled contigs of ES and LS were aligned separately to the Wapato Z Chromosome reference sequence using the online tool *D-Genies* (Cabanettes & Klopp, 2018). After these plots indicated two breakpoints and an inversion on the Z chromosome of LS in relation to ES and the Wapato2018A reference, the breakpoints were localized by a walking blastn analyses (Altschul et al., 1997) using ES and LS contig sequences as query along the Wapato2018 reference as subject using the local BLAST tool of the Bioedit 7.2.5 software package (Hall, 1999).To visualize the sequence structure at the located breakpoints of LS and the corresponding positions on ES a dot plot analyses of the 20 kb neighbouring area of these positions was performed using the on-line sequence-dot-plot tool of VectorBuilder (windows size = 10, mismatch limit = 0) at https://en.vectorbuilder.com/tool/sequence-dot-plot.

### Development of molecular markers

To develop molecular markers for ES and LS specific chromosomal segments, we made use of the general feature format (gff) file created within the BUSCO v5.5.0 analysis. The analysis was based on the lepidoptera_odb10 database. Each gff file contains - next to other information - all start and end position of each of the exons identified for each BUSCO gene. Based on this information, the intron size polymorphisms between ES and LS were analysed for the possibility to utilize them as molecular markers. For this purpose, all single gff files of single-copy sequences of each BUSCO group were concatenated into a single file for each population.

The three gff files (ES, LS, Wapato2018A) were filtered for the Target_ID (BUSCO gene single copied in the assembly) and exons contained, using a custom R script and Excel. The gff file of Wapato2018A was filtered for Target_IDs which are predicted on one of the chromosomes and not on other scaffolds, to ensure the correct assignment to a linkage group. Only Target_IDs that are present in ES, LS and Wapato2018A were considered. Relative exon position (Start of exon 0 (first exon) = start of base 1 of the gene) were calculated and lengths of introns were determined by subtracting the start of the following exon of the end of the current exon (if the gene was assembled on the forward strand). We defined every sequence range which is not an exon as intron. Exon distribution (relative length and position) was plotted using ggplot2 (version 3.5.2). A gff file only containing the filtered Target_IDs was used to annotate chromosomes of the Wapato2018A genome in Geneious prime (V.2025.0.2). Intron size polymorphism markers (different intron sizes between ES and LS, which were in the range of 30 bp and 3000 bp, for ensuring stable PCR products) were designed on suitable Target_IDs. In total, we designed ten evenly spaced markers for the Z-chromosome and one marker for each of 18 out of 27 autosomes (Table 1). For some autosomes it was not possible to identify suitable markers. All marker were validated using PCR on different ES and LS parents of single pair backcrosses. If the marker showed homozygosity (single PCR fragment for the homozygous parent) and heterozygosity (two PCR fragments for the hybrid parent) and the predicted length for ES and LS in the respective families, the marker was considered as informative.

**Table 1:**
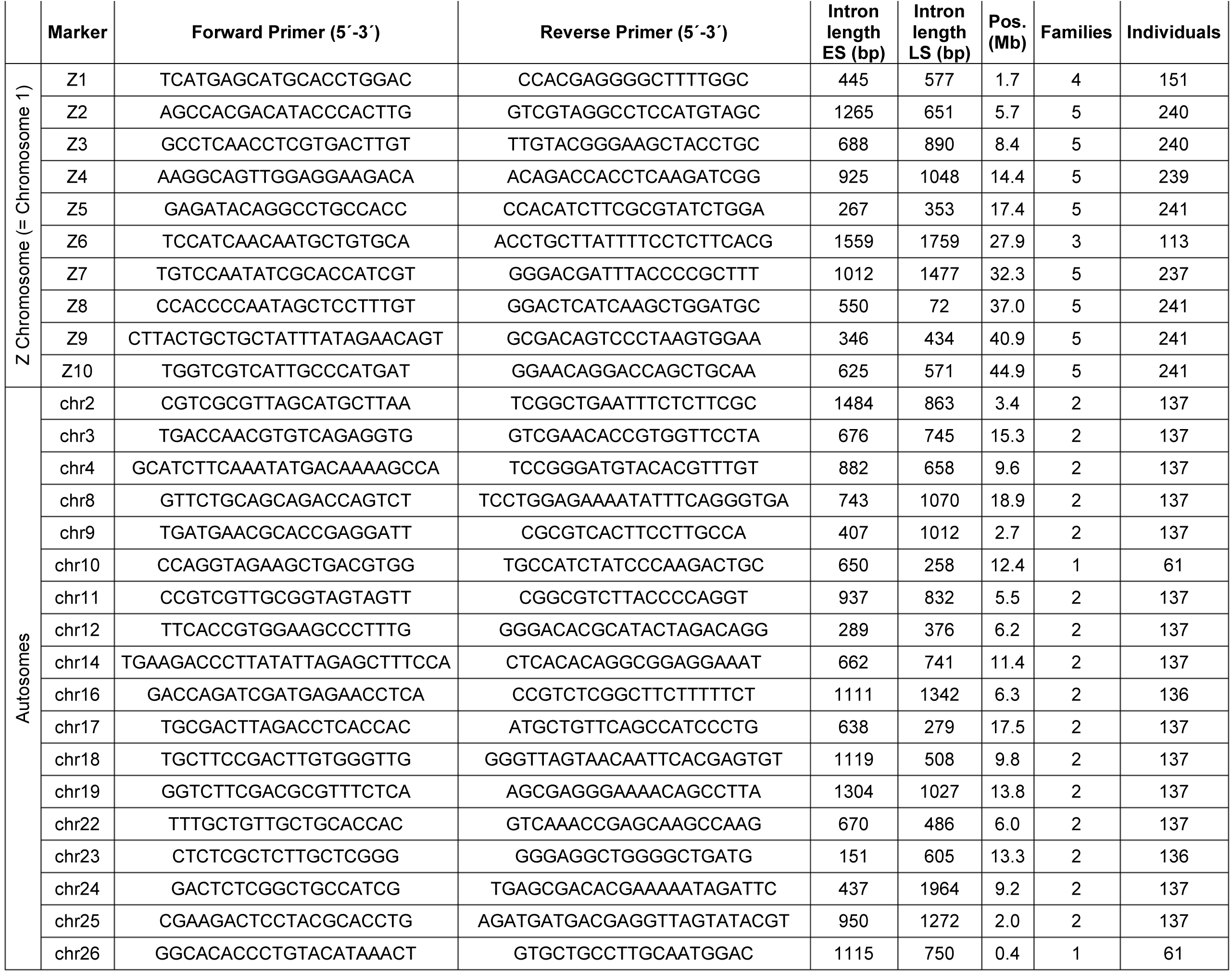
Markers on the Z chromosome and autosomes. Forward and reverse primer sequences, intron length in the ES and LS, position in megabases (Mb) on the Z chromosome, number of tested families and individuals for each marker are given.

### Polymerase Chain Reaction (PCR)

All PCRs were conducted following the standard protocol for GoTag® G2 Flexi DNA polymerase (Promega Corporation, Madison, USA). PCR reactions were performed in 25 µl total volume. After an initial step of denaturation (95 °C for 5 min), 35 cycles of denaturation (95 °C for 30 sec), primer annealing (59 °C for 30 sec) and elongation (72 °C for 2 min) were performed, followed by a final elongation step at 72 °C for 5 min. The successful amplification of PCR fragments was checked by gel electrophoresis (1% agarose, TAE buffer, 80 V for 1 h). Gels were stained using Midori Green Advanced (Nippon Genetics Europe, Düren, Germany).

### Selection of families for QTL mapping

For QTL mapping, F2 progenies from the original parental crossing female ES x male LS were chosen (cross C in Oehlmann et al., 2025). In this crossing scheme the A cross is consisting of crosses between two ES parents. The C crosses consisted between a female ES and a male LS. Progenies of the C cross should in principle possess a copy of an ES derived autosome (A_E_) and a copy of a LS derived autosome (A_L_). Furthermore, males should have a Z chromosome gained from the ES parent and one Z chromosome gained from the LS parent (Z_E_Z_L_), while females only inherit a Z chromosome from their LS father and a W chromosome from the ES mother (Z_L_W) (Figure1). Since it was shown that the Z chromosome is involved in the genetics of diapause determination (Oehlmann et al., 2025) the progeny of male-informative backcrosses (female F1A x male hybrid F1C) were used to fine-map the Z chromosome. In total 241 CM individuals from five families were tested with 10 PCR primer pairs informative for the Z chromosome; backcross family AC15 (Lineage 1) had different grandparents than AC2, AC3, AC4 and AC5 (Lineage 2) (Figure 1). Since crossing over is absent in female Lepidoptera, one marker per autosome was sufficient to score whole autosomes in female-informative crosses (hybrid F1 female x male F1A) (Lineage 3). Hence, 137 individuals from two families (CA11 and CA14) originating from the same grandparental cross were analysed for 18 autosomes (Figure 1). Thus, 378 individuals from backcrosses described in Oehlmann et al., 2025 were tested in the whole analysis. Pupation curves of all tested backcross families are shown in Supplementary Figure S1 and Supplementary Figure S2. All other pupation curves are given in Supplementary Figure S3 to Supplementary Figure S24. Total DNA of individual larvae was extracted using Ron’s Tissue DNA Mini Kit (Bioron GmbH, Römerberg, Germany). DNA extraction was performed according to the manufacturer’s protocol. Extracted DNA was stored at -20 °C.

**Figure 1:**
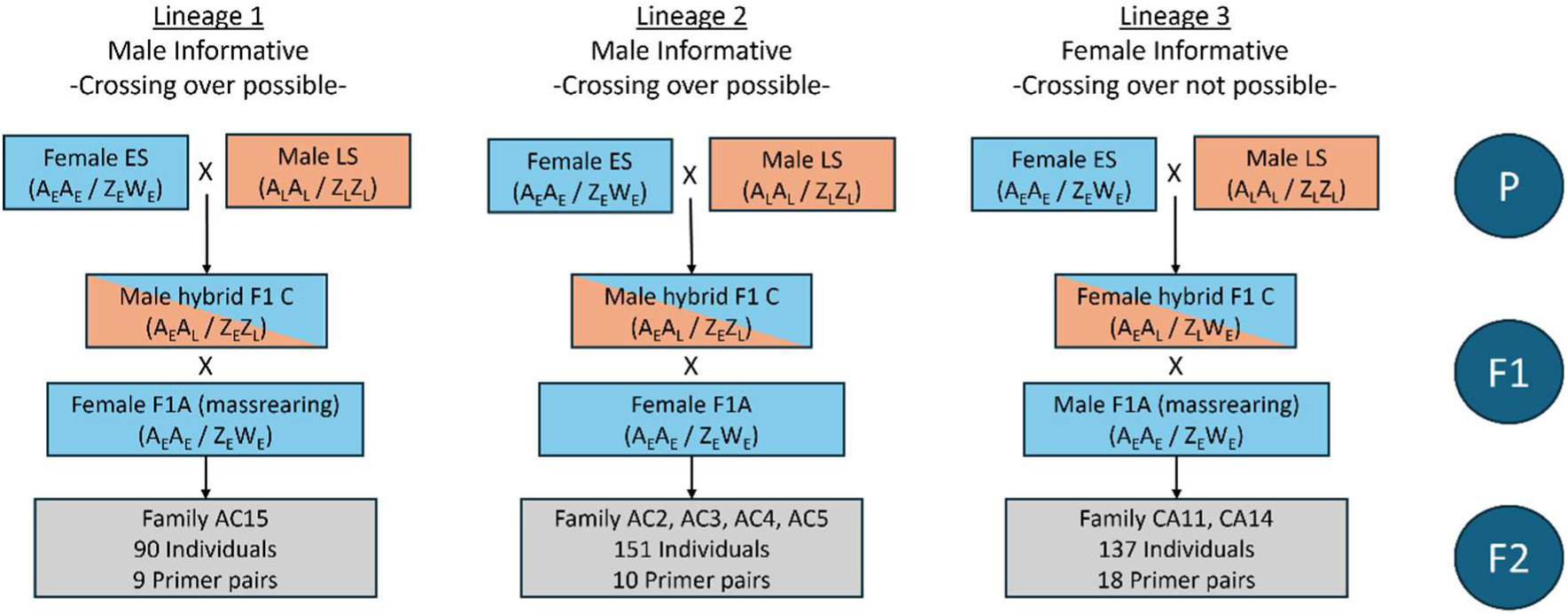
Mapping diapause termination traits using backcrosses from Oehlmann et al., 2025. Male-informative (Lineage 1 and 2) backcrosses were used for fine mapping of the Z chromosome, while female-informative (Lineage 3) backcrosses were used for autosomal mapping. F1A individuals were obtained from single pair crossings of female ES x male ES (Oehlmann et al., 2025). In total three lineages were analysed. For two of them (lineage 1 and 3) the homozygote backcross partner of the F1 generation originated from a mass propagation of the F1A cross (direct descendants of the ES), while for lineage 1 the backcross partner of the F1 generation was not mass propagated and originated directly from a single pair cross, consisting of two ES parents as well. Given are the numbers of tested individuals in the F2 progeny, numbers of PCR markers and the name of tested families. For chromosomal configurations, A_E_A_E_ indicates two ES autosomes, A_E_A_L_ indicates one ES and one LS autosome, Z_E_Z_E_ two ES Z chromosomes, Z_E_Z_L_ one ES and one LS Z chromosome and Z_E_W_E_ one ES Z chromosome and one ES W chromosome and Z_L_W_E_ one LS Z chromosome and on ES W chromosome. P and F1 represent the parental and F1 crossings.

### QTL detection workflow and statistics

The date of diapause termination was used as the quantitative trait for QTL mapping of the male-informative and female-informative back crosses. All QTL analyses were performed in RStudio (version 2025.05.1, R version 4.5.1, 13 June 2025) using R/qtl (version 1.70) (Broman et al., 2003). Markers were coded as “E” or “L” alleles depending on whether they originated from the ES or the LS strain. Since male-informative backcrosses were analysed, genotypes were encoded as EE, EL for males, or EW or LW for female sex-chromosomal systems. Crosses were individually analysed, based on their grandparental line. The cross was imported into R using the command ‘read.cross(crosstype = “bc”)’, which enabled the treatment of the sex chromosomes with ‘convertXdata = TRUE’. Map distances were estimated using ‘est.map’ with Kosambi mapping and a genotyping error rate of 0.01. The genotype probabilities were calculated every 1 cM. Genome scans used ‘scanone’ with the EM algorithm (’method = “em”’). Since there were no individuals, in which for both, the Z chromosome and the autosomes could be tested, a model to determine single QTLs (function ‘scanone’) was used. Logarithm of the Odds (LODs) between markers were computed using the ‘calc.genoprop’ command, using an error rate of 0.001. The genome-wide significance thresholds were obtained by 1000 permutations. The α = 0.01 threshold is reported. Deviations from mendelian segregation was assessed using a chi^2^-test within the ‘geno.table’ function and highest likelihood of marker order was assessed using the highest likelihood method in the ‘ripple’ command. Genotype–phenotype associations were assessed using pairwise t-tests. Residuals were visually inspected using Q–Q plots and showed only moderate deviations from normality. Given the sample sizes (22–47 individuals per genotype for the Z chromosome and 22-48 individuals per genotype for the autosome), parametric tests were considered appropriate. P-values were adjusted using the Bonferroni correction.

### Detection of a potentially novel clock gene *paratim*

Predicted amino acid sequences of different clock genes of *C. pomonella* were searched against the Wapato2018A reference using TBLASTN at NCBI. Hits were sorted by query start position to identify start and stop positions. The first high-scoring segment pair (HSP) recovered did not always include the start methionine, because the first exon was often too small for a significant HSP. A paralog of *timeless* was found. We named it *paratim*, <u>para</u>log of *<u>tim</u>eless*.

After identifying the putative protein sequence of *paratim*, we used it as the query sequence in tblastn searches of lepidopteran genomes with GenBank default parameters, to search for orthologs. We scored the ortholog of *paratim* to be present in genomes when the TBLASTN query recovered two different hits, where the best hit (presumably *paratim*) translated into a predicted amino acid identity (aa ID) of 90% or greater per HSP, and where the second-best hit (presumably *timeless*) showed a lower aa ID. When the TBLASTN query recovered only one hit, we assumed that it was *timeless*, and that *paratim* was absent. We used the list of genera in the moth family Tortricidae, (https://en.wikipedia.org/wiki/List_of_Tortricidae_genera), as a guide to searching the subfamilies and tribes, on 30 September 2025. Details are given in the Supplementary Table S2.

For comparison of the gene structure, the exons for *Cp-paratim* and *Cp-timeless* were downloaded from https://www.ncbi.nlm.nih.gov/gene/133517429 and from https://www.ncbi.nlm.nih.gov/gene/133518255, respectively. These were predictions based on the *C. pomonella* Annotation Release GCF_033807575.1-RS_2023_12 of the Wapato2018A genome sequence.

To compare the sequences of *timeless*, its ancient paralog *timeout*, and the newly discovered *paratim*, the predicted amino acid sequences were downloaded from GenBank, aligned in MAFFT v7, selecting the optimal algorithm tool automatically. Alignment quality was inspected manually and trimming was required to remove some intron sequences. A maximum-likelihood phylogenetic reconstruction was performed with IQ-TREE v1.6.12. Modelfinder was used to select JTT+G4 as the best-fitting amino acid substitution model according to the Bayesian Information Criterion (BIC) and 1000 ultrafast bootstrap replicates were done for branch-support estimation.

### Construction and analysis of *paratim* consensus sequences in ES and LS

For the construction of a *Cp-paratim* consensus sequence, another set of 25 ES and 25 LS pupae were subjected to DNA extraction. These individuals pupated after diapause in 2019 and were frozen until 2020, when the first 25 pupated ES individuals and the last 25 pupated LS individuals were used for DNA extraction. The pupae of each sample were grinded into fine powder in liquid nitrogen using a mortar and pestle. The homogenates (∼25 mg each) were transferred to several chilled Eppendorf vials in order to prevent overloading of the column. DNA was extracted using the Ron’s Tissue DNA Mini Kit (Bioron GmbH, Römerberg, Germany). DNA quantity was confirmed using a NanoDrop 2000 (Thermo Fisher Scientific, USA) and the extracted DNA was pooled equimolar for each origin. Illumina sequencing (paired-end, 150 nt) was done on a NextSeq 2000 (StarSeq GmbH, Mainz, Germany) and 85.72 M reads were obtained for the ES and 98.85 M reads were obtained for the LS.

In the following, every tool was run on default parameters if not stated otherwise. Illumina reads of ES and LS were adapter- and quality-trimmed using *Trim Galore!* (v0.6.10) (Krueger, 2015) (Q ≥ 30, minimum read length 50 bp). Filtered reads were mapped against chromosome 4 of the Wapato2018A reference genome using *BWA-MEM2* (v2.2.1) (Li, 2013). Reads mapping to the predicted *paratim* locus with a minimum mapping quality of 25 were extracted using *SAMtools* (v1.21) (Li et al., 2009). Variants were called using *BCFtools mpileup and call* (v1.15.1) employing the multiallelic and rare-variant calling model. Consensus sequences of the *paratim* locus were generated with *BCFtools consensus* (v1.22) using the Wapato chromosome 4 sequence as reference. Predicted exon sequences of the Wapato2018A *paratim* gene were mapped to the ES and LS consensus sequences in *Geneious Prime* (v2026.0.2). Coding sequences (CDS) were manually reconstructed in accordance to the predicted Wapato2018A *paratim* exons and inspected for potential frameshifts or disruptions of the open reading frame before translation. Nucleotide and amino acid identities of the complete gene and CDS, respectively, were calculated relative to the Wapato2018A reference sequence in *Geneious Prime*.

## Results

Genome sequencing of the ES and LS larvae resulted a total of 13.1 GB in 1.25 M reads for the ES and 12.3 GB in 1.3 M reads for the LS. Assembling this data resulted in 15,325 contigs with an N50 of 137 kb for the ES and 18,400 contigs with an N50 of 197 kb for the LS. Since long-range data, such as Hi-C or physical maps were not available, no scaffolding was possible. Hence, the number of contigs and scaffolds were the same between in the ES assembly and the LS assembly. The total length of the assembly of the ES and LS genomes was about 961 Mb and 931 Mb, respectively. This finding hinted a substantial amount of assembly errors resulting in duplications, as the CM genome has been predicted to be between ∼640 Mb (Wapato2018A) and ∼770 Mb in total (Wan et al., 2019). Nevertheless, contigs were big enough to contain whole genes as seen in the BUSCO analysis stats (Table 2). In total 97.3% and 97.2% complete BUSCO genes were found for the ES and LS, respectively. Compared with Wapato2018A (97.8% complete BUSCO genes), the assembly quality appeared to be similarly, though the duplication rate of BUSCO genes in Wapato2018A was substantial lower (0.039) compared to the assemblies of the ES (0.18) and LS (0.15).

**Table 2:** Genome assembly statistics for Nanopore sequenced *C. pomonella* ES and LS, and the Wapato2018A reference genome (GCA_033807575.1). BUSCO statistics are given in the last row with (C = complete, S = single-copy, D = duplicated, F = fragmented, M = missing, n = number of genes used for the analysis)

| Assembly | ES | LS | Wapato2018A |
|---|---|---|---|
| Number of scaffolds | 15,326 | 18,400 | 217 |
| Number of contigs | 15,326 | 18,400 | 451 |
| Total length | 961,241,603 | 931,217,170 | 642,261,429 |
| Scaffold N50 | 137 Kb | 107 Kb | 23 Mb |
| Contigs N50 | 137 Kb | 107 Kb | 3 Mb |
| BUSCO stats | C:97.3%[S:79.2%,D:18.1%],<br>F:1.3%,M:1.4%,n:5286 | C:97.2%[S:81.9%,D:15.3%],<br>F:1.3%,M:1.5%,n:5286 | C:97.8%[S:93.9%,D:3.9%],<br>F:0.6%,M:1.6%,n:5286 |

After the ES and LS assemblies were filtered for single copy and complete BUSCO genes shared with the Wapato2018A reference, a total of 2,331 candidate BUSCO genes were identified on the 28 chromosomes of *C. pomonella*, with a major share of 365 BUSCO genes on the Z chromosome (Figure 2 A). In the next step, strain specific Intron Size Polymorphism (ISP) markers were selected for being used in for the QTL analysis. ISPs are polymorphisms, that occur between two exons (Figure 2 B). Since exons are more conserved than any other structure in genes, ISPs were chosen as markers, because they allow designing oligonucleotide primer pairs targeting the adjacent exons. Candidate ISPs with a size difference of at least 30 bp between ES and LS were used, to be able to differentiate homozygous and heterozygous alleles inherited from the ES and LS ancestors after PCR amplification and agarose gel electrophoresis.

**Figure 2:**
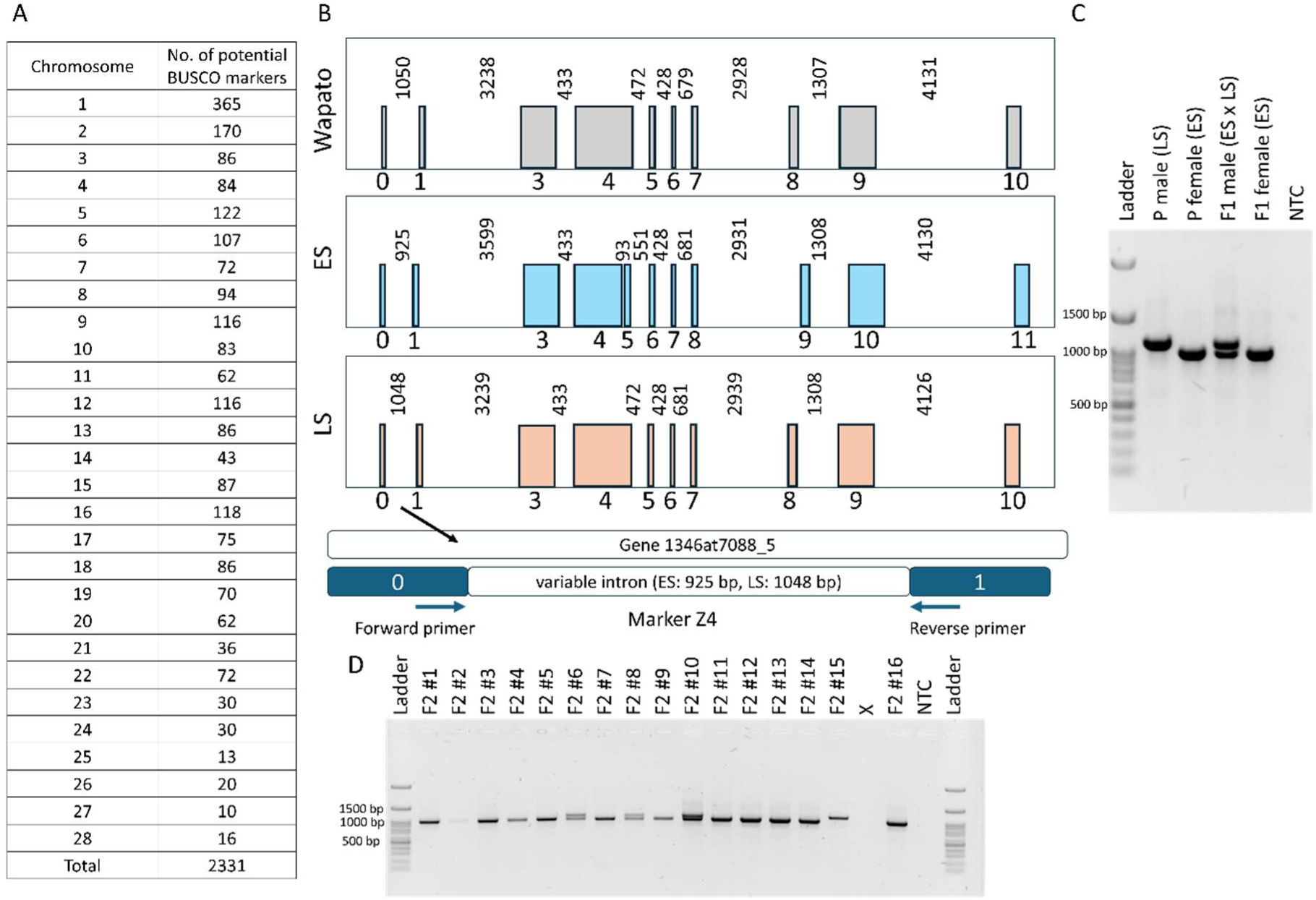
(A) Number of identified complete BUSCO genes on chromosomes 1 (= Z) to 28 that could be used as potential markers for inheritance of diapause termination. (B) Comparison of intron size structure of a single copy BUSCO (Target_ID 1346at7988_5) on the Z chromosome in Wapato2018A (top), the ES (middle) and the LS (bottom). Exons are indicated by the coloured bars, exon numbers are shown below each plot. Intron sizes are given in the top part of each plot between the respective exons. Below the plots, an example is given (ISP Z4 marker) how the primer pairs of the marker were designed. Forward and reverse oligonucleotide primers bind to the highly conserved exon 0 and exon 1, respectively and amplify the intron, which varies in size between ES and LS. (C) Gel electrophoresis of PCR products of Z4 marker. The male P (LS) and the female P (ES) grandparents as well as the female F1 (ES) backcross-partner parent show bands of 1048 and 925 bp (plus primer lengths), respectively, while the heterozygous male F1 parent exhibits a double band. (D) Example of scoring genotypes using 15 individuals (F2#1 to F2#15) of the segregating F2 generation and the marker Z4. NTC = non template control, X = not loaded. Ladder = Quantitas Pro DNA Marker 100 bp – 3 kb (Biozym Scientific GmbH, Germany).

Accordingly, oligonucleotide primer pairs on adjacent exon ends with a melting temperature of ∼60 °C for uniform PCR reaction conditions over all selected markers were designed (Table 2). As an example, the development of the marker Z4 located on the Z chromosome is given in Figure 2. The marker Z4 is localised between exon_0 and exon_1 on Target_ID gene 1346at7088_5 of the Z chromosome, in which Wapato2018A has an intron size of 1050 bp, while the ES and the LS have an intron size of 925 bp and 1048 bp, respectively. The PCR of the Z4 marker amplified with genomic DNA of the parental ES female and LS male grandparent resulted in a band of 998 bp and 1121 bp, respectively. Both bands differ in 123 bp in size. The difference of the predicted and observed band sizes is that some adjustments had to be made for designing optimum primers. This resulted in an inclusion of some additional bases of the exons. The F1 male parent, which derived from parental cross C (female ES x male LS), was heterozygous as it is indicated by the double band, while the F1 female parent used in the backcrossing was a descendant of the homozygous ES and only produces a hemizygous, single band (Figure 2 C). When testing 16 F2 progeny of F1C single pair crosses (female F1A (=ES) x male F1C (female ES x male LS)), 12 larvae carried the Z4 ES allele, three individuals were heterozygous, while one individual (F2#15) carried the LS Z4 allele (Figure 2 D). Since the Z4 marker is located on the Z chromosome, all F2 females inherit their Z chromosome genotype from their heterozygous F1 father, wherefore only F2 females can be hemizygous LS.

To assess the inheritance of diapause termination traits, ten markers for the Z chromosome as well as one marker for each of 18 out of 27 autosomes were designed (Table 2, Supplementary Table S3) For another 9 autosomes it was not possible to identify suitable markers. The selected markers on the Z chromosome were spaced every 4–7 Mb (Figure 3 A). With the exception of marker Z6 which was only informative for three out of five single-pair crosses (= families) including 113 individuals and Z1 which was not informative for family CA15 and therefore only for 151 individuals, a total of 241 individuals originating from five families’ crosses were tested with the remaining 8 markers (Table 1). The conserved order of the markers´ position Z1 to Z10 on the Z chromosome was confirmed by using tblastn against the *Bombyx mori* genome, where they hit in the same order to the chromosomes 1 and 15, since the Z chromosome of Tortricidae is a fusion of the ancestral chromosomes 1 and 15 of *B. mori* (see Supplementary Table S4). The ripple() command of r/qtl showed in the analysis later some variability in the potential marker order of the backcrosses which were insignificantly more likely than the marker order in Wapato2018A (Supplementary Table S5). Markers for the autosomes were tested on a total of 137 individuals originating from two families (Table 2). However, markers for chromosomes 10 and 26 were only informative for one family with 61 progenies. Since only female-informative backcrosses, where no crossing-over occurred, were tested with these primer pairs, only one marker per autosome was required. In these crosses, linkage groups are inherited as a single chromosomal block (Heckel, 1993). All Z markers and autosomal markers did segregate in accordance to Mendelian expectation rates (Supplementary Table S6).

**Figure 3:**
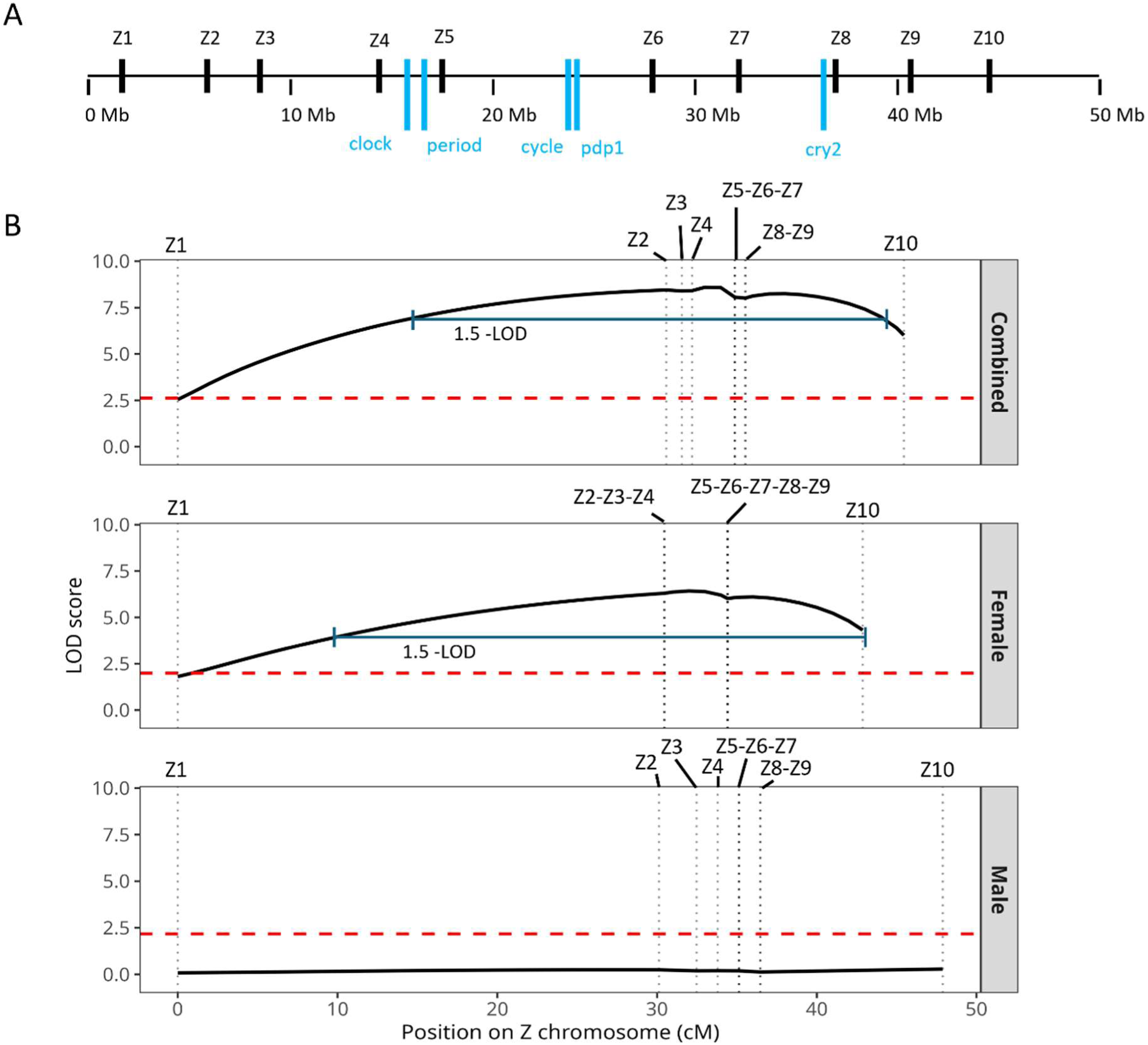
(A) Physical position of marker Z1-Z10 on the Z chromosome of the Wapato2018A reference genome. In blue are some prominent clock genes given. (B) LOD (Logarithm of the Odds) score of the markers Z1 to Z10 on the Z chromosome with males and females combined (upper panel) and females and males separated (two lower panels). The red line indicates the 0.01 significance level, tested by 1000 permutation tests. Markers which do not segregate in the crosses are connected through a dash (-). The 1.5-LOD interval is indicated by a blue line.

### QTL detection on the Z Chromosome

QTL detection on the Z chromosome was performed on male-informative backcrosses (Figure 1, Oehlmann et al., 2025). In this cross, recombination occurs only in the males’ gametes. Since AC15 had derived from a different grandparental lineage, progenies of this cross were analysed separately. Surprisingly, in AC15 no reliable significant effect of the Z chromosome could be found (Supplementary Figure S25). However, when analysing offspring of the crosses AC2, AC3, AC4 and AC5 a different picture occurred (Figure 3). The crossing over rate between markers Z1 and Z2 was 30.57 centiMorgan (cM) corresponding to a recombination probability of around 0.30. Afterwards the recombination rate dropped: only 4.95 cM were observed across the interval from Z2 and Z9 (approximately 0.05 recombination probability). Several parts of the Z chromosome did not show any recombination at all (between Z5-Z6-Z7 and Z8-Z9), whereas at the distal end (Z10) of the chromosome, the recombination rate increased slightly to 9.92 cM.

Despite the highly uneven recombination, the QTL scans across the entire Z chromosome exceeded the Z chromosome-wide significance threshold of an LOD of 2.97 (p < 0.01, 1000 permutation tests) with the highest point of the curve being between marker Z4 and the markers Z5-Z6-Z7, with an LOD of ∼8. The LOD scores represent the log10 likelihood ratio in support of a QTL at a given position. However, it has to be noted, that the 1.5-LOD interval, which is an approximate for confidence of the given LOD interval carrying the trait, is spanning an area including Z2 to Z9. These results confirm that the Z chromosome is strongly associated with diapause termination, however, the lack of recombination across large regions limits the mapping resolution and complicates the identification of the underlying responsible genes.

When splitting the dataset into F2 females and F2 males (Figure 3 B lower panels), females exhibited three blocks in between recombination occurs. Nevertheless, as with the combined dataset, the LOD peak was in the middle of the chromosome and the 1.5-LOD interval spans from Z2 to Z10. Again, the QTL analysis confirms a strong effect of the Z chromosome on diapause termination. Interestingly, for males, the LOD curve consistently stayed below the p<0.01 LOD threshold indicating that none of the markers contributed to diapause termination in this specific backcross.

Considering the potential outcome of the male-informative backcross AC, four genotype compositions were possible: two ES alleles in homozygous males (EE), one ES and one LS allele in heterozygous males (EL), one ES allele in hemizygous females (EW), or one LS allele in hemizygous females (LW). In the following, the contribution of each marker of the different genotypes was compared to the diapause termination phenotype (Figure 4). Across most markers, EE and EL males showed highly similar diapause termination timing, suggesting that the ES allele is dominant over the LS allele in heterozygous males. Interestingly, looking at the differences of the means of each marker it seems, that EL males are even showing a 2.4-day earlier diapause termination than EE males, though this trend was statistically not significant (Table 3). Nevertheless, this finding suggests an epistatic effect of the different heterozygotic Z chromosomes or of the sex chromosomes and the autosomes in this genotype compositions. Females carrying the ES-derived Z chromosome (EW) terminated diapause at comparable times to EE and EL males. In contrast, females carrying only the LS-derived Z chromosome (LW) consistently exhibited a pronounced shift toward later diapause termination of up to 23 days when compared to EE and EL males and EW females (Table 3). All of the differences in mean of the pairwise comparisons involving the LS-derived Z chromosome are highly statistically significant (Table 3). This indicates that the delayed termination phenotype is expressed primarily in the absence of the ES allele, supporting dominance of ES-linked variation at the major Z-associated QTL. Furthermore, it strengthens the hypothesis, that in this particular genotype composition, only females are substantially affected by the Z chromosome.

**Figure 4:**
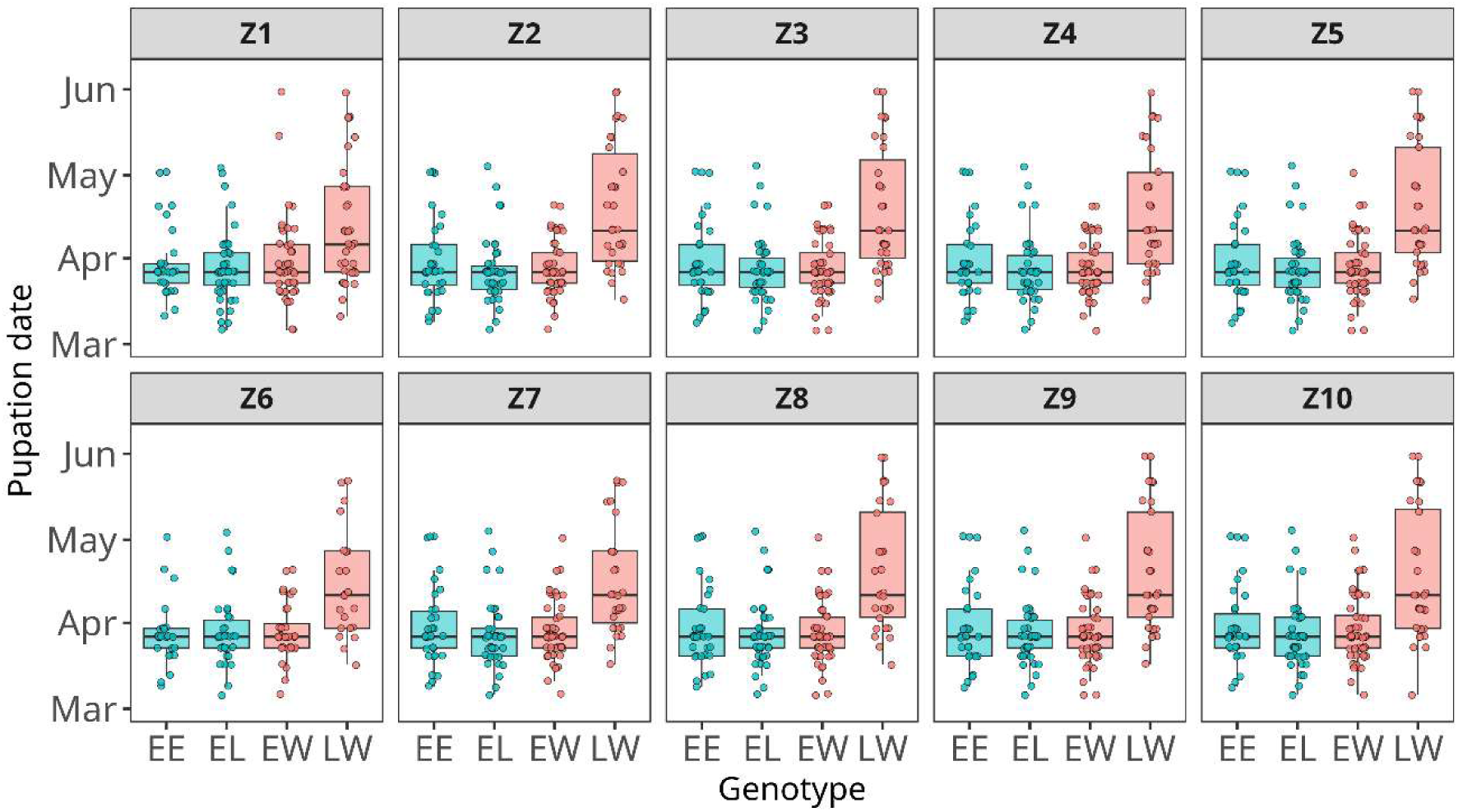
Boxplot of Z chromosome genotype contribution to the phenotype (pupation date). Data of AC2, AC3, AC4 and AC5 is shown. In total four genotypes were possible (EE = homozygous ES allele, EL = heterozygous of the ES and the LS allele, EW = hemizygous ES allele and a W chromosome, LW = hemizygous LS allele and a W chromosome). Each dot represents a single individual. Markers Z1 to Z10 are shown. Females are shown in pink, males are shown in turquoise.

**Table 3:** Pupation date differences between genotypes on the Z chromosome for each marker. Given are the differences between the mean pupation dates of individual genotypes. Numbers below 0 indicate the first genotype terminating earlier than the second genotype, while numbers above 0 indicate the first genotype terminating later than the second genotype. Numbers written in italic are tested highly significant in a pairwise t-test with a Bonferroni corrected p-value (p < 0.01). All other values were not found to be significant (p>0.05)

| Marker | **EL-EE** | **EW-EE** | **EW-EL** | **LW-EE** | **LW-EL** | **LW-EW** |
|---|---|---|---|---|---|---|
| **Z1** | -1.8 | 1.0 | 2.7 | *13.5* | *15.3* | *12.5* |
| **Z2** | -3.3 | -2.3 | 1.0 | *19.7* | *23.0* | *22.0* |
| **Z3** | -2.8 | -2.7 | 0.1 | *19.4* | *22.2* | *22.1* |
| **Z4** | -2.8 | -2.1 | 0.8 | *18.5* | *21.3* | *20.6* |
| **Z5** | -2.8 | -2.2 | 0.6 | *20.0* | *22.8* | *22.2* |
| **Z6** | 0.9 | 0.9 | 0.1 | *18.0* | *17.1* | *17.1* |
| **Z7** | -3.3 | -1.9 | 1.4 | *16.8* | *20.0* | *18.6* |
| **Z8** | -2.4 | -1.9 | 0.6 | *20.4* | *22.8* | *22.2* |
| **Z9** | -2.3 | -1.9 | 0.4 | *20.4* | *22.6* | *22.2* |
| **Z10** | -3.4 | -1.1 | 2.3 | *18.2* | *21.6* | *19.3* |
| **mean** | **-2.4** | **-1.4** | **1.0** | ***18.5*** | ***20.9*** | ***19.9*** |

### Inversion within the LS Z chromosome

When plotting the ES and LS contigs against chromosome 1 of Wapato2018A, two contigs of LS but not of ES were split and showed an inverse mapping to the Wapato2018 reference, strongly indicated two distant breakpoints and internal inversion within the Z chromosome of LS (Figure 5 A-B). These breakpoints were located on the LS contigs c1153 and c136 at the positions 527,862 (BP1) and 352,589 (BP2), respectively, and with corresponding locations on the ES contigs c110 and c158 (Figure 5 C-F). Specific read-through reads at these BP were identified for the LS BP1 and BP2 but not for ES, confirming the physical existence of these BP.

**Figure 5.**
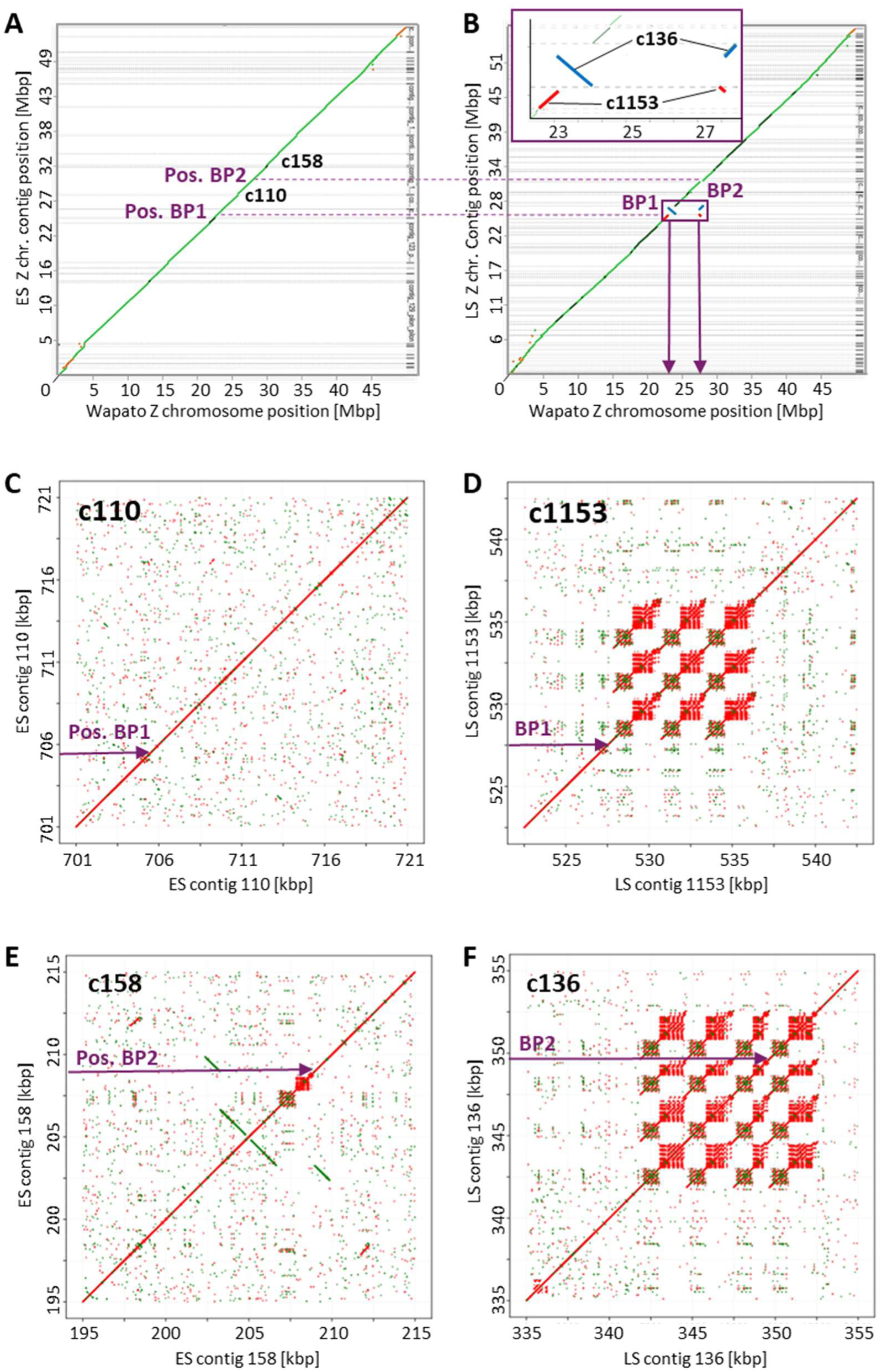
Comparisons of Z chromosome of ES and LS. (A)Dot plot of Z chromosomal ES contigs vs. Wapato2018A Z chromosome. (B) Dot plot of Z chromosomal LS contigs vs Wapato2018A Z chromosome. Insert represents magnification of predicted inversion within the Z chromosome of LS. Emphasized are the contigs c1153 (red) and c136 (blue), which indicate breakpoints (BP1, BP2) with contig fragment mapping to distant and inverted regions of the Z chromosome of Wapato as well as of ES, where the corresponding positions (Pos.) of breakpoints BP1 and BP2 were located on contig c100 and c158, respectively. (C-F) Dot plot analyses (window size 10) of breakpoint regions for ES (BP1: c110, BP2: c158) and LS (BP1: c1153; BP2 c136). Regions neighbouring the predicted breakpoints were mapped against itself to visualize extended repeat regions (red dots) and inverted repeat (green dots) bordering the predicted inversion in LS (D, E) vs. ES, (C, E).

Though the D-Genies dot plot mapper aligned the contigs in between the contigs c1153 and c136 along the Wapato2018A chr1, it is evident that their arrangement must also be inverse extending the inverse sequence parts of c1153 and c136, otherwise further breakpoints would be needed. The two break point BP1 and BP2 were mapped to the position 23,065,361 to abt. 27,515,000 (±500 bp), respectively. The BP2 could not be exactly mapped to Wapato2018A since the BP2 position in ES and LS contain some repetitive sequences, which are not present in the Wapato2018A Z chromosome at all. Thus, it can be concluded that the Z chromosome of LS harbours an inversion of at least 4.45 Mb. Mapping of the upstream and downstream sequences at the BP1 and BP2 of LS revealed an extensive repeat signature sequence of more than 10 kb at each breakpoint, which is not present at the corresponding ES positions (Fig. 3.5 C-F). It is predicted that the inversion region carries the *cycle* and *pdp* clock genes (Fig. 3.3).

### QTL detection on the autosomes

A separate QTL scan was performed using female-informative backcrosses in which heterozygous F1 C females (female ES x male LS) had been crossed with homozygous ES males (= F1 A) (Oehlmann et al., 2025). In total, 137 larvae of two CA families were tested using informative markers on 18 autosomes (Table 2). Both families were derived from the same grandparental lineage and were analysed together. Differences between male and female F2 offspring were assessed. In total, only chromosome 4 exceeded the p = 0.01 significance level (1000 permutation tests), showing a QTL peak of a LOD = 8.08 for both sexes combined and a LOD = 7.6 for males and LOD = 3.9 for females (Figure 6 A).

**Figure 6:**
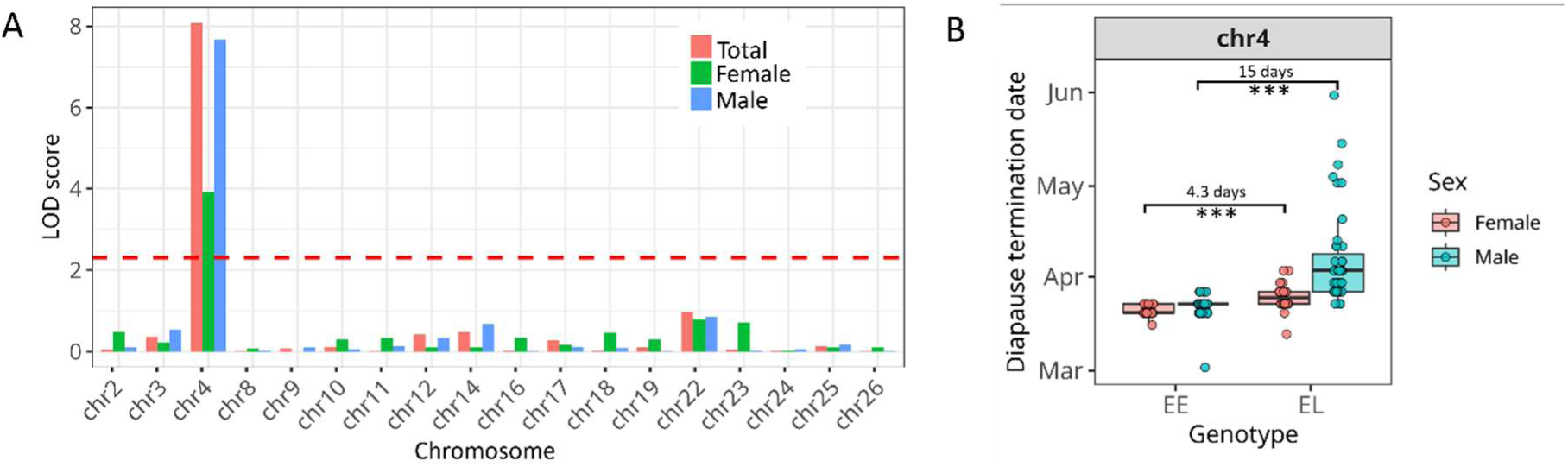
(A) QTL scan over 18 autosomes using one marker per chromosome on non-segregating female informative backcrosses. The LOD significance threshold (red dashed line) was determined by 1000 permutation tests at α = 0.01. Only the line for the analysis of males and females is shown (LOD = 2.3). Separating the analysis gives an α = 0.01 for females at LOD = 2.6 and an α = 0.01 for males at LOD = 2.3. All values above the threshold are statistically highly significant. (B) Effect plot of chromosome 4 of female (red dots) and male individuals (turquoise dots) and separated according to genotype (EE = two ES alleles, EL = one ES and one LS allele). Significance level was assessed using a pairwise t-test with a Bonferroni corrected p-value (p < 0.001). Differences in mean pupation dates between genotypes are shown.

For the autosomal markers, only two genotype classes are possible; either two ES autosomal alleles (EE) or one ES and one LS allele (EL) (Figure 1, Figure 6 B). These markers provided a consistent pattern in which chromosome 4 alone influenced the time of diapause termination (Supplementary Figure S26). For chromosome 4, individuals that carry the EE genotype did not terminate diapause later than end of March. It appears that the EE genotype is preventing a late diapause termination, while the EL genotype is allowing it (Figure 6 B, Supplementary Figure S26). Here, no dominance of the E allele can be observed. Furthermore, the L allele on chromosome 4 delayed the mean of diapause termination time in females by 4.3 days and in males by 15 days. These differences were statistically significant (t-test, p < 0.001). Thus, the effect of the L allele seems to be stronger in males than in females, opposing to the effect seen on the Z chromosome. This observation could also be related to the interaction with the Z chromosomes, as all males are heterozygous (Z_E_Z_L_) and thus carry and the Z chromosomal LS allele, whereas the hemizygous females are Z_E_W, carrying only the Z chromosomal ES allele. Together, these patterns support the hypothesis that chromosome 4 interacts either additive or epistatically with the Z chromosome and influences the timepoint of diapause termination in a sex dependent manner.

### Discovery of a paralog of the *timeless* gene

Following the finding of a significant effect of chromosome 4 on diapause termination time, this chromosome was screened for different clock genes using the Wapato2018A reference genome. Highly similar matches from the same gene, but less similar matches for paralog genes due to amino acid substitutions and indel mutations were expected. The chromosome locations giving near-perfect matches are given in Table 3. Indeed, none of the clock genes mapped to chromosome 4, though chromosome 4 showed clear evidence of a paralog of *timeless*, with lower amino acid identity over the 11 exons in the BLAST output (averaging 78.7% amino acid identity over the entire coding sequence) (Table 4, Table 5). We denoted this gene as *Cp*-*paratim*, <u>para</u>log of *<u>tim</u>eless*. Its predicted amino acid sequence is represented in GenBank by XP_061706729.1. This prediction is based on the GenBank genome annotation (GCF_033807575.1-RS_2023_12) but is not supported by cDNA sequence, so it may not contain accurate UTR sequences.

**Table 4:** Clock genes mapped onto the *C. pomonella* Wapato2018A genome using TBLASTN on NCBI.

| **Query** |  |  | **Subject** |  |  |  |  |  |  |  |
| **Gene** | **GenPept** | **length (aa)** | **chr** | **Start (bp)** | **Stop (bp)** | **strand** | **chr-second hit** | **start-second hit** | **stop-second hit** | **strand-second hit** |
|---|---|---|---|---|---|---|---|---|---|---|
| ***clock clk kaput*** | XP_061705666.1 | 631 | 1 | 15,822,792 | 15,804,803 | minus |  |  |  |  |
| ***period*** | XP_061705896.1 | 1117 | 1 | 16,705,276 | 16,672,786 | minus |  |  |  |  |
| ***cycle*** | XP_061707840.1 | 656 | 1 | 23,941,799 | 23,966,856 | plus |  |  |  |  |
| ***pdp1*** | XP_061707989.1 | 267 | 1 | 24,021,662 | 24,195,526 | plus |  |  |  |  |
| ***cry2*** | XP_061712952.1 | 516 | 1 | 36,402,858 | 36,410,769 | plus |  |  |  |  |
| ***timeless*** | XP_061707874.1 | 1244 | 5 | 10,461,492 | 10,441,249 | minus | **4** | **4,495,799** | **4,528,080** | **plus** |
| ***cwo clockwork orange*** | XP_061728292.1 | 428 | 7 | 4,963,640 | 5,014,500 | plus |  |  |  |  |
| ***cry1*** | XP_061712938.1 | 536 | 10 | 4,213,164 | 4,201,448 | minus |  |  |  |  |
| ***dco doubletime*** | XP_061713394.1 | 341 | 10 | 14,031,167 | 14,040,694 | plus |  |  |  |  |
| ***shaggy*** | XP_061718011.1 | 425 | 15 | 7,553,334 | 7,593,731 | plus |  |  |  |  |
| ***jetlag*** | XP_061718848.1 | 272 | 16 | 18,329,137 | 18,330,317 | plus |  |  |  |  |
| ***casein kinase*** | XP_061723348.1 | 341 | 21 | 5,534,632 | 5,556,400 | plus |  |  |  |  |
| ***vrille*** | XP_061724818.1 | 364 | 23 | 5,058,641 | 5,059,732 | plus |  |  |  |  |
| ***slimb*** | XP_061726151.1 | 485 | 25 | 7,981,853 | 7,972,402 | minus |  |  |  |  |

**Table 5:** Comparison of *Cp*-*paratim* in Wapato2018A, ES and LS. CDS = coding sequence, nt = nucleotide, aa = amino acid.

| Assembly | Chr | Gene length (nt) | CDS length (nt) | CDS length (aa) | No. Exons | nt identity compared to Wapato [%] | aa identity compared to Wapato [%] |
|---|---|---|---|---|---|---|---|
| Wapato2018A | 4 | 33,113 | 4,330 | 1,442 | 16 | 100 | 100 |
| ES | 4 | 32,982 | 4,330 | 1,442 | 16 | 89.9 | 82.5 |
| LS | 4 | 32,982 | 4,330 | 1,442 | 16 | 89.2 | 81.8 |

The list of species in the Olethreutinae subfamily that have both *timeless* and *paratim* can be found in Supplementary Table S7. The tribes Bactrini, Eucosmini, Grapholitini and Olethreutini have predicted amino acid sequences of *paratim*. However, some species of Grapholitini and Olethreutini do not show *paratim* hits in the available genome sequences. As of 30/09/2025, the tribes Enharmiini, Endothiini, Gatesclakeanini and Microsini do not have genome sequences available.

Blasting the amino acid sequences with TBLASTN revealed, that in the subfamily Tortricinae none of the species searched in tribes Archipini, Ceracini, Cnephasiini, Cochylini, Euliini, or Tortricini had both *timeless* and *paratim*. The following tribes of Tortricinae had no species with genome sequences in GenBank on the date of search: Atterini, Epitymbiini, Phricanthini, Schoenotenini, and Sparganothini. In the subfamily Chlidanotini, neither tribe Hilarographini nor tribe Polyorthini had any species with genome sequences in GenBank. To summarize, both *paratim* and *timeless* were found only in the subfamily Olethreutinae; and in all species in the tribes Bactrini and Eucosmini, but only some species in the tribes Grapholitini and Olethreutini.

Investigation of a few species of the Grapholitini suggested that *paratim* and *timeless* occurred on separate chromosomes, but in the Eucosmini they occurred on opposite ends of the same chromosome (data not shown). When *paratim* was searched for in the genomes of *B. mori*, *Manduca sexta*, and several other noctuids, evidence was found only for the presence of *timeless*.

*Timeless* has an ancient paralog, *timeout*, that diverged early in the evolution of eukaryotes (Gu et al., 2014; Rubin et al., 2006). The maximum-likelihood phylogenetic tree of predicted amino acid sequences of *timeless*, *timeout* and *paratim* from five species of *Cydia* sp. and *B. mori*, showed a split off of *Cydia paratim* from *Cydia timeless* before the genus *Cydia* separated into different species and after the separation of the Noctuidae and Tortricidae families (Figure 7).

**Figure 7:**
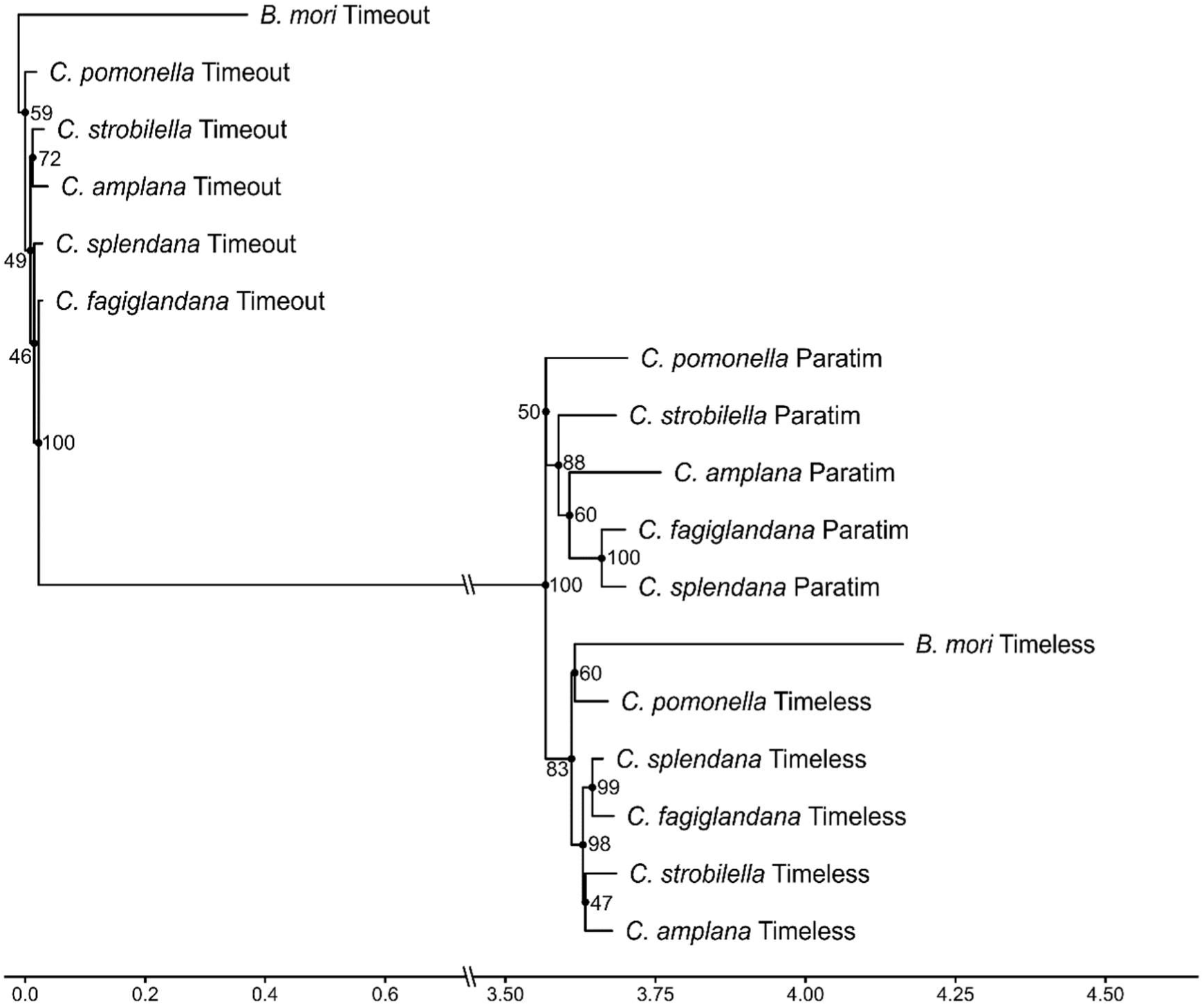
Maximum-likelihood phylogenetic tree of predicted amino acid sequences of Timeless, Timeout and Paratim homologs from several *Cydia* species and *Bombyx mori*. The branch lengths were calculated as the estimated number of amino acid substitutions per site. Numbers indicate percentage of bootstrap support (1000 replicates).

Alignments of Timeless and Paratim amino acid sequences in the five *Cydia* species show a high degree of conservation in most regions of the predicted protein sequence except for the C termini (Supplementary Figure S27).

The nucleic acid and predicted protein sequences of *Cp-paratim* of Wapato2018A, ES and LS did not show any difference in codon length and number of exons (Table 5). Whereas the nucleotide and amino acid identities of *Cp-paratim* of ES and LS were nearly identical to each other, they differed from Wapato2018A by about 89% and 82%, respectively (Table 5).

The exon structure of the *Cp*-*timeless* and *Cp*-*paratim* are very similar and all *Cp-paratim* exons of Wapato2018A, the ES and the LS have the same size (Table 6). The first two exons of *Cp-timeless* are annotated as 5’ UTR (untranslated regions), and are not present in the *Cp-paratim* predictions, while the coding sequence occurs within 16 exons in all sequences. *Cp*-*paratim* exons 2, 3, 4, 7, 8, 9, 12, 13, and 14 are identical in size to corresponding exons in *Cp-timeless*. All other *Cp-paratim* exons, except exon 1 and exon 16, differ from *Cp-timeless* by multiples of three nucleotides, presumably reflecting the conservation of exon phases after gene duplication producing *Cp-paratim* and its divergence from *Cp-timeless*.

**Table 6:** Size comparison of exons of *Cp-timeless* of Wapato2018A (XM_061851888.1) and *Cp-paratim* of Wapato2018A (XM_061850745.1), and of *ES and LS*.

| *Cp-timeless* exon number | *Wapato Cp-timeless* predicted exon size (nt) | *Cp-paratim* exon number | *Wapato/ES/LS Cp-paratim* predicted exon size (nt) | Exon size difference between *Cp-timeless* and *Cp-paratim* |
|---|---|---|---|---|
| 1 | 104 | - |  |  |
| 2 | 158 | - |  |  |
| 3 | 104 | 1 | 573 | 469 |
| 4 | 548 | 2 | 548 | 0 |
| 5 | 154 | 3 | 154 | 0 |
| 6 | 245 | 4 | 245 | 0 |
| 7 | 296 | 5 | 272 | -24 |
| 8 | 385 | 6 | 361 | -24 |
| 9 | 192 | 7 | 192 | 0 |
| 10 | 101 | 8 | 101 | 0 |
| 11 | 199 | 9 | 199 | 0 |
| 12 | 227 | 10 | 170 | -57 |
| 13 | 467 | 11 | 458 | -9 |
| 14 | 201 | 12 | 201 | 0 |
| 15 | 181 | 13 | 181 | 0 |
| 16 | 105 | 14 | 105 | 0 |
| 17 | 165 | 15 | 267 | 96 |
| 18 | 1897 | 16 | 458 | -1439 |

## Discussion

In this study, the contributions of individual chromosomes on diapause termination of the codling moth were investigated using the outcome of previous crossings and back crossings between an early (ES) and a late (LS) pupating selection line. This recent study suggested the involvement of Z chromosome and further autosomal factors. For QTL mapping of chromosomes affecting diapause termination, a method based on genome-wide BUSCO genes was developed to identify markers in order to distinguish between ES and LS alleles. This method was targeting ISPs next to highly conserved exon sequences which could be distinguished by PCR amplification followed by gel electrophoresis. Ten ISP markers were identified for the fine mapping of the Z chromosome and one marker was designed for each of 18 chromosomes, while for nine chromosomes no suitable marker could be found yet.

Testing five families with a maximum of 241 Individuals revealed a highly uneven recombination frequency along the Z chromosome. Unexpectedly, the chromosome showed long stretches with little to no recombination limiting the resolution for QTL detection. Nevertheless, a significant effect of the Z chromosome on diapause termination was confirmed due to the exceeding of the significance threshold LOD. The ends of the chromosome had an elevated recombination rate, with a strong focus on the first quarter of the Z chromosome. Patterns of uneven recombination have been previously observed on sex chromosomes, mainly due to inversion, in which the chromatid pairing between the two strands is producing lethal chromosomal arrangements in the next meiosis and no viable offspring (Käfer, 2022; Strickberger, 1968). As a consequence, regions that are inverted do not appear to recombine. These regions are consequently protected from gene flow by the reduced recombination with the non-inverted chromosome and the recombination rate is increased elsewhere on the chromosome (Noor et al., 2001; Rieseberg, 2001; Stevison et al., 2011). In *Helicoverpa armigera* a supergene caused by a ∼6 Mb inversion on the Z chromosome was found in a diapausing strain, when comparing to a non-diapausing strain, including the clock genes *period*, *clock* and *cycle.* Knocking out those genes, showed again that clock genes are essential for diapause (Jin et al., 2024). In regions, where one chromatid is inverted and the other on not (=inversion heterozygosity), there can be an accumulation of differentiation between individuals. It was reported, that in the long term, recessive deleterious mutations can accumulate within the inverted region, favouring the heterozygote karyotype (Berdan et al., 2021; Jay et al., 2021). This might be a hint on the low survival found in the LS x LS crosses underlying this study and shown in Oehlmann et al., 2025. The discovery of an inversion on the Z chromosome of LS in this study is congruent with these results. Even though the inversion spans less of the Z chromosome compared to the observed recombination rates, it might be the reason for the reduced recombination found in male-informative crossings. It has to be noted, that the BUSCO scores indicate a substantial number of potential technical challenges in the assembly, that can lead to false detections of structural rearrangements, though the identified breakpoints were physically present in the reads of LS but not in ES.

Furthermore, the analysis included families form different grandparental lineages. While AC2, AC3, AC4 and AC5 originated from the same grandparental cross, AC15 had different grandparents. To ensure that potential genetic differences between these grandparents do not infer with the QTL analysis, the two sets of families were analysed separately. Interestingly, there was a difference: while for family AC2, AC3, AC4 and AC5 a strong Z contribution was found, the QTL analysis of AC15 was not exceeding the significance threshold. The pupation curves looked fairly similar, with a slight shift of AC15 females into the late direction. This might hint a different genetic background for the similar phenotype playing a role in diapause termination. In quantitative traits, several genes can influence the phenotype by an additive effect. There is a possibility that family AC15 received their phenotype by a different set of genes than the families AC2, AC3, AC4 and AC5. Since it is known, that one or more autosomes do have an effect on diapause termination (Oehlmann et al., 2025), there is a potential that also those have a dominant effect on diapause termination in this family. Unfortunately, there were no autosomes scored in male-informative backcrosses.

In the families AC2, AC3, AC4 and AC5 a strong Z chromosomal effect was highly significant for females, but fell below the significant threshold for males. Consequently, the genes on the Z chromosome only affect female diapause termination in this specific genotype composition. The data shows a mean effect of over 20 days delay in diapause termination by females carrying a single LS derived Z chromosome, compared to all other genotype compositions. This is comparable with the effect described by (Kozak et al., 2019) for *Ostrinia nubilalis*, who, coincidently, also analysed only females and located the biggest effect on the Z chromosome. They localized the effect close to two genes, *period* and *pigment-dispersing factor receptor (pdfr)*. Even though the 1.5-LOD interval denies an exact localization on the Z chromosome in our analysis, the peak of the QTL analysis falls somewhere in between Z4 and Z5 (when males and females are analysed together), where also *period* is located, which might be a candidate gene for diapause termination in codling moth. Furthermore, *clock* located in this region as well. However, the unexpected low recombination rate impaired the QTL mapping, leaving the identification of the involved Z chromosomal factor elusive.

For the postulated autosomal factor on diapause termination in CM (Oehlmann et al., 2025), a major QTL was unambiguously mapped on chromosome 4. Autosomal inheritance of diapause has been observed in several species. Monogenetic autosomal inheritance of diapause induction was observed in the spider mite *Tetranychus peraricola* (Suwa & Gotoh, 2006) and in the flesh fly *Sarcophaga bullata* (Han & Denlinger, 2008). Polygenetic inheritance was reported in the Potato beetle *Leptinotarsa decemlineata* (Lehmann et al., 2016) and the cotton bollworm *Helicoverpa* armigera (Chen et al., 2012), but never was this autosome mentioned. Autosomal and Z chromosomal effects on diapause induction occur in at least two other lepidopteran species, *Pieris napi* (Pruisscher et al., 2017) and *Parage gegeria* (Pruisscher et al., 2018). Similar to the observed Z chromosomal effect, the autosomal effect in this analysis was stronger in males compared with females. Males differed in their mean diapause termination date by 15 days, while females only differed in their mean diapause termination date by 4 days.

Interestingly, chromosome 4 carries a newly discovered paralog of *timeless,* named *Cp-paratim.* In many lepidoptera, both *timeless* and *period* are involved in the diapause system through the circadian clock system (Meuti & Denlinger, 2013). Period and Timeless interact with Cryptochrome 2 to form negative feedback loops on the expression of *period, timeless and cryptochrome 2*. In this system, it is conceivable that a paralog of Timeless, the protein of *Cp-paratim*, might compete with Timeless on the interaction with the other clock genes. There is a possibility that this potential competing interaction might be shaping the diapause termination phenotype in some, yet unknown, way. Future functional assays, including transcription and expression profiling across developmental stages and diapause states, as well as further gene function studies, will be necessary to determine how *Cp-paratim* contributes to circadian or diapause timing mechanisms.

This discovery of *paratim* in *C. pomonella* and other Olethreutinae species is crucial for understanding of clock gene evolution in Lepidoptera. While *timeless* and its paralog *timeout* are widely conserved among eukaryotes (Cai & Chiu, 2022; Gu et al., 2014; Lowrey & Takahashi, 2004), the presence of an additional paralog, termed *Cp-paratim*, appears to be restricted to particular lineages within the Tortricidae family.

Phylogenetic analysis of *timeless*, *timeout* and *paratim* supported the monophyly of each gene family, mirroring the expected species relationships. This finding is consistent with an ancient duplication within the subfamily Olethreutinae and some other tortricids followed by divergence, rather than recent or ongoing gene conversion. In addition, there is a strong sequence conservation across most exons, with increased divergence observed in the C-terminal domains of the putative protein. The exon-intron architectures of *timeless* and *paratim* were highly similar, with differences occurring in multiples of three nucleotides suggesting that functional coding has been maintained since the duplication event.

Given the highly significant association of chromosome 4 with diapause termination in *C. pomonella*, the identification of *Cp*-*paratim* there hints to a possible clock gene candidate which may contribute to diapause phenotypes. Though the differences of *Cp*-*paratim* in the ES and the LS was not substantial and the exon structure seemed to be highly conserved between the two strains, it will be interesting to see when and how *Cp*-*paratim* is regulated and possibly contributes to diapause regulation. Elucidating the role of this gene in Olethreutinae may provide new insight into the evolution of seasonal adaptation in Lepidoptera.

## Conclusion

Diapause termination is influenced by the Z chromosome and chromosome 4 in *C. pomonella*. In the specific backcrosses done in this study, the Z chromosome is solely affecting females while the autosome has a stronger effect on males in diapause termination. The novel clock gene *Cp-paratim* on chromosome 4 is a potential driver for diapause termination through yet unresolved mechanisms.

## Data availability statement

The data of this study is publicly available at the European Nucleotide Archive under the BioProject PRJEB121153.

## Acknowledgments

The research was funded through institutional sources through the Laimburg Research Centre and the Julius Kühn-Institute, and the Max-Planck-Gesellschaft.

## Author contributions

Conceptualization: C.O., L.D., P.N., D.G.H., J.T.W., R.Z., J.A.J., K.J. Formal analysis: C.O., D.H., L.D., J.J. Funding acquisition: J.A.J., K.J. Investigation: C.O., D.H., L.D., J.J. Methodology: C.O., D.H., L.D., J.J. Project administration: J.A.J., K.J. Supervision: J.A.J., P.N., D.G.H., K.J., J.T.W. Visualization: C.O., D.H., L.D., J.J. Writing – original draft: C.O. Writing – review & editing: C.O., L.D., P.N., D.G.H., J.T.W., R.Z., J.A.J., K.J.

