## Supplementary material for "Genetic mapping of diapause termination in *Cydia pomonella*": Supplemntary data

*to whom correspondence should be sent: Christian.oehlmann@julius-kuehn.de

Table S1: Mapping statistics for ES and LS Illumina reads mapped against Wapato2018A *Cp-paratim* sequence. Data concerning only the exons are written in brackets.

| | ES | LS |
| --- | --- | --- |
| Number of mapping reads | 47,603 (3622) | 55,317 (3948) |
| Average length [bp] | 138 (139) | 139 (140) |
| Average Phred Quality Score [Q] | 33.3 (33.3) | 33.2 (33.3) |
| Properly paired reads [%] | 95.7 (96.1) | 95.7 (95.9) |

Table S2: BLAST search results for *timeless* across different species of Olethreutinae and Tortricinae. The table includes the query description, maximum and total scores, query coverage, E-value, percentage identity (%), accession length, and accession number. The presence of *timeless* or *paratim* is indicated, along with the corresponding subfamily and tribe.

| Description | Maximum Score | Total Score | Query Coverage | E value | %Identity | Acc. Length | Accession Number | timeless or paratim | Subfamily | Tribe |
|---|---|---|---|---|---|---|---|---|---|---|
| Bactra lancealana genome assembly, contig: SUPER_3 | 238 | 1401 | 81% | 3e-62 | 57.34 | 35057711 | CBDAKX010000003.1 | timeless and paratim | Olethreutinae | Bactrini |
| Epiblema cirsiana genome assembly, contig: HAP2_SCAFFOLD_5 | 229 | 1294 | 78% | 4e-58 | 41.94 | 24972096 | CAYFWO010000005.1 | **paratim** | Olethreutinae | Eucosmini |
| Epiblema cirsiana genome assembly, contig: HAP2_SCAFFOLD_6 | 48.5 | 48.5 | 4% | 0.008 | 50.94 | 24887520 | CAYFWO010000006.1 | incomplete | Olethreutinae | Eucosmini |
| Epiblema cirsiana genome assembly, contig: HAP2_SCAFFOLD_7 | 221 | 1094 | 71% | 1e-55 | 61.14 | 23759877 | CAYFWO010000007.1 | timeless | Olethreutinae | Eucosmini |
| Epiblema costipunctana genome assembly, contig: HAP2_SCAFFOLD_5 | 225 | 1149 | 69% | 8e-57 | 63.93 | 74534839 | CAXYQK010000005.1 | timeless | Olethreutinae | Eucosmini |
| Epiblema costipunctana genome assembly, contig: HAP2_SCAFFOLD_8 | 224 | 1320 | 80% | 1e-56 | 61.17 | 35261545 | CAXYQK010000008.1 | **paratim** | Olethreutinae | Eucosmini |
| Epiblema foenella genome assembly, contig: atg000016l_1 | 197 | 1030 | 72% | 4e-48 | 58.47 | 6747378 | CAUVZO010000016.1 | **paratim** | Olethreutinae | Eucosmini |
| Epiblema foenella genome assembly, contig: atg000127l_1 | 224 | 1275 | 73% | 2e-56 | 61.75 | 2117244 | CAUVZO010000125.1 | timeless | Olethreutinae | Eucosmini |
| Epiblema scutulana genome assembly, contig: SUPER_5 | 230 | 1294 | 78% | 2e-58 | 61.7 | 25332681 | CBAAEY010000005.1 | **paratim** | Olethreutinae | Eucosmini |
| Epiblema scutulana genome assembly, contig: SUPER_7 | 219 | 1126 | 69% | 5e-55 | 62.84 | 23671985 | CBAAEY010000007.1 | timeless | Olethreutinae | Eucosmini |
| Epinotia bilunana genome assembly, contig: atg000213l_1 | 232 | 1281 | 76% | 4e-59 | 62.23 | 1657193 | CAMRIQ010000213.1 | timeless | Olethreutinae | Eucosmini |
| Epinotia bilunana genome assembly, contig: atg000404l_1 | 216 | 1118 | 69% | 4e-54 | 55.77 | 943262 | CAMRIQ010000401.1 | **paratim** | Olethreutinae | Eucosmini |
| Epinotia brunnichana genome assembly, contig: atg000266l_1 | 214 | 949 | 54% | 2e-53 | 85.12 | 665038 | CAWLCA010000257.1 | timeless | Olethreutinae | Eucosmini |
| Epinotia brunnichana genome assembly, contig: atg000443l_1 | 218 | 284 | 18% | 2e-54 | 61.62 | 1444471 | CAWLCA010000430.1 | incomplete | Olethreutinae | Eucosmini |
| Epinotia brunnichana genome assembly, contig: atg001013l_1 | 328 | 1320 | 77% | 1e-89 | 72.57 | 169636 | CAWLCA010000958.1 | **paratim** | Olethreutinae | Eucosmini |
| Epinotia demarniana genome assembly, contig: atg000394l_1 | 224 | 1283 | 73% | 1e-56 | 60.64 | 1485236 | CAMBUM010000384.1 | timeless | Olethreutinae | Eucosmini |

| | | | | | | | | | | |
|---|---|---|---|---|---|---|---|---|---|---|
| Epinotia demarniana genome assembly, contig: atg000929l_1 | 223 | 865 | 60% | 3e-56 | 58.38 | 181131 | CAMBUM010000899.1 | **paratim** | Olethreutinae | Eucosmini |
| Epinotia nisella genome assembly, contig: atg000022l_1 | 234 | 1293 | 76% | 1e-59 | 60.41 | 14411968 | CAKOAM010000022.1 | timeless | Olethreutinae | Eucosmini |
| Epinotia nisella genome assembly, contig: atg000041l_1 | 219 | 1230 | 73% | 4e-55 | 58.51 | 6216262 | CAKOAM010000041.1 | **paratim** | Olethreutinae | Eucosmini |
| Epinotia ramella genome assembly, contig: atg000444l_1 | 233 | 1268 | 75% | 3e-59 | 62.23 | 1192641 | CANPUX010000444.1 | **paratim** | Olethreutinae | Eucosmini |
| Epinotia ramella genome assembly, contig: atg000467l_1 | 189 | 1074 | 67% | 8e-46 | 66.9 | 476168 | CANPUX010000467.1 | timeless | Olethreutinae | Eucosmini |
| Epinotia tenerana genome assembly, contig: atg000493l | 233 | 1262 | 74% | 3e-59 | 62.23 | 221902 | CBDDEX010000493.1 | timeless | Olethreutinae | Eucosmini |
| Epinotia tenerana genome assembly, contig: atg003369l | 217 | 1071 | 67% | 3e-54 | 58.85 | 98524 | CBDDEX010003369.1 | **paratim** | Olethreutinae | Eucosmini |
| Eucosma cana genome assembly, contig: atg000007l_1 | 333 | 1249 | 75% | 2e-91 | 68.85 | 13416904 | CATOHF010000007.1 | timeless | Olethreutinae | Eucosmini |
| Eucosma cana genome assembly, contig: atg000047l_1 | 221 | 1048 | 67% | 2e-55 | 63.89 | 4020190 | CATOHF010000047.1 | **paratim** | Olethreutinae | Eucosmini |
| Notocelia uddmanniana genome assembly, contig: atg000024l_1 | 335 | 1346 | 80% | 5e-92 | 67.45 | 813258 | CAJHZV010000024.1 | timeless | Olethreutinae | Eucosmini |
| Notocelia uddmanniana genome assembly, contig: atg000502l_1 | 216 | 1250 | 83% | 7e-54 | 58.95 | 1601256 | CAJHZV010000497.1 | **paratim** | Olethreutinae | Eucosmini |
| Rhopobota naevana genome assembly, contig: SUPER_5 | 234 | 1405 | 79% | 2e-59 | 60.94 | 23022776 | CBFFIT010000005.1 | timeless | Olethreutinae | Eucosmini |
| Rhyacionia pinicolana genome assembly, contig: RL_11 | 222 | 1344 | 80% | 6e-56 | 59.57 | 28474775 | CAYJYC010000003.1 | **paratim** | Olethreutinae | Eucosmini |
| Rhyacionia pinicolana genome assembly, contig: RL_5 | 214 | 1128 | 72% | 2e-53 | 61.2 | 35890084 | CAYJYC010000002.1 | timeless | Olethreutinae | Eucosmini |
| Adoxophyes honmai DNA, scaffold114 | 231 | 1158 | 70% | 1e-58 | 58.97 | 189270 | BHDV01000012.1 | timeless | Tortricinae | Archipini |
| Aphelia paleana genome assembly, contig: SUPER_2 | 216 | 1120 | 73% | 4e-54 | 58.15 | 20968368 | CAXSIV010000003.1 | timeless | Tortricinae | Archipini |
| Archips crataeganus genome assembly, contig: H_1 | 235 | 1150 | 69% | 4e-60 | 60.33 | 809971 | CANUEO010000746.1 | timeless | Tortricinae | Archipini |
| Archips xylosteana genome assembly, contig: atg000140l_1 | 235 | 1150 | 71% | 6e-60 | 60.33 | 1591096 | CANOAV010000140.1 | timeless | Tortricinae | Archipini |
| Cacoecimorpha pronubana genome assembly, contig: SUPER_2 | 238 | 1170 | 69% | 6e-61 | 61.41 | 22603614 | CAXWSQ010000002.1 | timeless | Tortricinae | Archipini |
| Choristoneura fumiferana isolate Glfc:IPQL:Cfum chromosome 3 | 234 | 1178 | 70% | 1e-59 | 63.04 | 23795337 | JALGPW010000019.1 | timeless | Tortricinae | Archipini |
| Choristoneura rosaceana isolate ObliqueBandedLeafRoller02 h1tg000035l_1 | 233 | 1155 | 68% | 2e-59 | 63.04 | 9413628 | JAZBNJ010000030.1 | timeless | Tortricinae | Archipini |

| | | | | | | | | | | |
|---|---|---|---|---|---|---|---|---|---|---|
| Choristoneura rosaceana isolate ObliqueBandedLeafRoller02 h2tg000036l_1 | 233 | 1155 | 70% | 2e-59 | 63.04 | 6223133 | JAZBNK010000036.1 | timeless | Tortricinae | Archipini |
| Clepsis dumicolana genome assembly, contig: atg006244l_1 | 242 | 618 | 35% | 3e-62 | 57.55 | 16725 | CAVNVI010005178.1 | timeless | Tortricinae | Archipini |
| Clepsis dumicolana genome assembly, contig: atg006948l_1 | 242 | 615 | 38% | 3e-62 | 57.55 | 20204 | CAVNVI010005652.1 | timeless | Tortricinae | Archipini |
| Clepsis rurinana genome assembly, contig: SUPER_1 | 276 | 1123 | 69% | 6e-73 | 51.66 | 16376928 | CBCOOT010000002.1 | timeless | Tortricinae | Archipini |
| Epiphyas postvittana genome assembly, contig: SUPER_3 | 251 | 1155 | 71% | 7e-65 | 61.93 | 18288137 | CAYAQU010000004.1 | timeless | Tortricinae | Archipini |
| Lozotaenia forsterana genome assembly, contig: SUPER_1 | 228 | 1115 | 70% | 1e-57 | 60.11 | 27419923 | CBDFJS010000001.1 | timeless | Tortricinae | Archipini |
| Pandemis cinnamomeana genome assembly, contig: atg000093l_1 | 245 | 1154 | 70% | 4e-63 | 62.5 | 206164 | CAKOAJ010000093.1 | timeless | Tortricinae | Archipini |
| Pandemis corylana genome assembly, contig: atg001118l_1 | 248 | 868 | 51% | 3e-64 | 63.04 | 57546 | CASBRI010001024.1 | timeless | Tortricinae | Archipini |
| Pandemis heparana genome assembly, contig: h2tg000026l_1 | 247 | 1249 | 74% | 9e-64 | 63.04 | 12564772 | CAWLCE010000026.1 | timeless | Tortricinae | Archipini |
| Ptycholoma lecheana genome assembly, contig: HAP2_SCAFFOLD_3589 | 235 | 598 | 33% | 5e-60 | 61.41 | 10554 | CBFFKR010003568.1 | timeless | Tortricinae | Archipini |
| Ptycholoma lecheana genome assembly, contig: SUPER_1 | 164 | 553 | 36% | 4e-38 | 58.27 | 19905652 | CBFFKR010000001.1 | timeless | Tortricinae | Archipini |
| Syndemis musculana genome assembly, contig: SUPER_4 | 219 | 1053 | 70% | 7e-55 | 56.52 | 20035765 | CBFFIS010000004.1 | timeless | Tortricinae | Archipini |
| Acleris cristana genome assembly, contig: atg000512l_1 | 222 | 1230 | 74% | 5e-56 | 57.53 | 787211 | CAOCGT010000506.1 | timeless | Tortricinae | Ceracini |
| Acleris emargana genome assembly, contig: atg000117l_1 | 226 | 1245 | 73% | 3e-57 | 58.6 | 1472094 | CAKMJO010000117.1 | timeless | Tortricinae | Ceracini |
| Acleris ferrugana genome assembly, contig: SUPER_1 | 223 | 1158 | 72% | 2e-56 | 58.6 | 17787026 | CBCORA010000001.1 | timeless | Tortricinae | Ceracini |
| Acleris holmiana genome assembly, contig: atg004962l_1 | 228 | 296 | 18% | 9e-58 | 59.14 | 65869 | CASGGH010004320.1 | timeless | Tortricinae | Ceracini |
| Acleris hyemana genome assembly, contig: SUPER_1 | 221 | 1077 | 66% | 1e-55 | 56.99 | 23636206 | CBDADT010000001.1 | **paratim** | Tortricinae | Ceracini |
| Acleris hyemana genome assembly, contig: SUPER_2 | 233 | 1212 | 69% | 1e-59 | 59.68 | 22649690 | CBDADT010000002.1 | timeless | Tortricinae | Ceracini |
| Acleris laterana genome assembly, contig: atg002907l_1 | 224 | 1203 | 75% | 7e-57 | 57.07 | 55216 | CAWYPS010002762.1 | timeless | Tortricinae | Ceracini |
| Acleris literana genome assembly, contig: atg000251l_1 | 231 | 1196 | 70% | 7e-59 | 59.68 | 1759856 | CAMPPK010000245.1 | timeless | Tortricinae | Ceracini |
| Acleris logiana genome assembly, contig: HAP2_SCAFFOLD_2 | 223 | 1153 | 69% | 2e-56 | 58.06 | 22294337 | CAYFAB010000002.1 | timeless | Tortricinae | Ceracini |

| | | | | | | | | | | |
|---|---|---|---|---|---|---|---|---|---|---|
| Acleris logiana genome assembly, contig: HAP2_SCAFFOLD_4 | 213 | 952 | 64% | 4e-53 | 50.96 | 20706435 | CAYFAB010000004.1 | **paratim** | Tortricinae | Ceracini |
| Acleris sparsana genome assembly, contig: atg000075l_1 | 226 | 1206 | 73% | 4e-57 | 58.06 | 4074913 | CAKLPS010000075.1 | timeless | Tortricinae | Ceracini |
| Acleris umbrana genome assembly, contig: RL_4 | 225 | 1240 | 73% | 6e-57 | 58.06 | 23191480 | CAYELL010000002.1 | timeless | Tortricinae | Ceracini |
| Acleris umbrana genome assembly, contig: RL_8 | 207 | 975 | 70% | 2e-51 | 54.84 | 22734545 | CAYELL010000004.1 | **paratim** | Tortricinae | Ceracini |
| Aleimma loeflingiana genome assembly, contig: RL_4 | 247 | 1388 | 79% | 9e-64 | 64.36 | 17986703 | CAXSAN010000002.1 | timeless | Tortricinae | Ceracini |
| Cnephasia asseclana genome assembly, contig: SUPER_1 | 361 | 1370 | 78% | 2e-101 | 58.62 | 11850148 | CBFEST010000001.1 | timeless | Tortricinae | Cnephasiini |
| Cnephasia stephensiana genome assembly, contig: RL_8 | 311 | 1388 | 78% | 4e-85 | 69.82 | 19535651 | CAXYFT010000003.1 | timeless | Tortricinae | Cnephasiini |
| Eana incanana genome assembly, contig: HAP2_SCAFFOLD_2 | 301 | 1371 | 78% | 5e-82 | 60.48 | 16285323 | CBAAEU010000002.1 | timeless | Tortricinae | Cnephasiini |
| Aethes cnicana genome assembly, contig: h2tg001448l_1 | 232 | 1251 | 74% | 1e-59 | 62.3 | 313931 | CAXARM010001398.1 | timeless | Tortricinae | Coxhylini |
| Aethes tesserana genome assembly, contig: RL_6 | 243 | 1299 | 80% | 4e-63 | 65.03 | 21521716 | CAXWRS010000003.1 | timeless | Tortricinae | Coxhylini |
| Agapeta zoegana genome assembly, contig: RL_14 | 248 | 1402 | 77% | 2e-77 | 65.96 | 41631556 | CAXLOG010000007.1 | timeless | Tortricinae | Coxhylini |
| Neocochylis molliculana genome assembly, contig: SUPER_3 | 254 | 1385 | 77% | 1e-66 | 65.96 | 13359506 | CAZZSF010000003.1 | timeless | Tortricinae | Coxhylini |
| Aethes cnicana genome assembly, contig: h2tg001448l_1 | 232 | 1251 | 74% | 1e-59 | 62.3 | 313931 | CAXARM010001398.1 | timeless | Tortricinae | Euliini |
| Aethes tesserana genome assembly, contig: RL_6 | 243 | 1299 | 80% | 4e-63 | 65.03 | 21521716 | CAXWRS010000003.1 | timeless | Tortricinae | Euliini |
| Agapeta zoegana genome assembly, contig: RL_14 | 248 | 1402 | 77% | 2e-77 | 65.96 | 41631556 | CAXLOG010000007.1 | timeless | Tortricinae | Euliini |
| Neocochylis molliculana genome assembly, contig: SUPER_3 | 254 | 1385 | 77% | 1e-66 | 65.96 | 13359506 | CAZZSF010000003.1 | timeless | Tortricinae | Euliini |
| Acleris cristana genome assembly, contig: atg000512l_1 | 222 | 1230 | 74% | 5e-56 | 57.53 | 787211 | CAOCGT010000506.1 | timeless | Tortricinae | Tortricini |
| Acleris emargana genome assembly, contig: atg000117l_1 | 226 | 1245 | 73% | 3e-57 | 58.6 | 1472094 | CAKMJO010000117.1 | timeless | Tortricinae | Tortricini |
| Acleris ferrugana genome assembly, contig: SUPER_1 | 223 | 1158 | 72% | 2e-56 | 58.6 | 17787026 | CBCORA010000001.1 | timeless | Tortricinae | Tortricini |
| Acleris holmiana genome assembly, contig: atg001973l_1 | 169 | 552 | 34% | 1e-39 | 54.14 | 55277 | CASGGH010001830.1 | timeless exon6-11 | Tortricinae | Tortricini |
| Acleris holmiana genome assembly, contig: atg004962l_1 | 228 | 296 | 18% | 9e-58 | 59.14 | 65869 | CASGGH010004320.1 | timeless exon1-2 | Tortricinae | Tortricini |
| Acleris holmiana genome assembly, contig: atg005329l_1 | 194 | 364 | 21% | 1e-47 | 72.73 | 20081 | CASGGH010004607.1 | timeless exon3-5 | Tortricinae | Tortricini |

| | | | | | | | | | | |
|---|---|---|---|---|---|---|---|---|---|---|
| Acleris hyemana genome assembly, contig: SUPER_1 | 221 | 1077 | 66% | 1e-55 | 56.99 | 23636206 | CBDADT010000001.1 | paratim | Tortricinae | Tortricini |
| Acleris hyemana genome assembly, contig: SUPER_2 | 233 | 1212 | 69% | 1e-59 | 59.68 | 22649690 | CBDADT010000002.1 | timeless | Tortricinae | Tortricini |
| Acleris laterana genome assembly, contig: atg002907l_1 | 224 | 1203 | 75% | 7e-57 | 57.07 | 55216 | CAWYPS010002762.1 | timeless | Tortricinae | Tortricini |
| Acleris literana genome assembly, contig: atg000251l_1 | 231 | 1196 | 70% | 7e-59 | 59.68 | 1759856 | CAMPPK010000245.1 | timeless | Tortricinae | Tortricini |
| Acleris logiana genome assembly, contig: HAP2_SCAFFOLD_2 | 223 | 1153 | 69% | 2e-56 | 58.06 | 22294337 | CAYFAB010000002.1 | timeless | Tortricinae | Tortricini |
| Acleris logiana genome assembly, contig: HAP2_SCAFFOLD_4 | 213 | 952 | 64% | 4e-53 | 50.96 | 20706435 | CAYFAB010000004.1 | timeless | Tortricinae | Tortricini |
| Acleris sparsana genome assembly, contig: atg000075l_1 | 226 | 1206 | 73% | 4e-57 | 58.06 | 4074913 | CAKLPS010000075.1 | timeless | Tortricinae | Tortricini |
| Acleris umbrana genome assembly, contig: RL_4 | 225 | 1240 | 73% | 6e-57 | 58.06 | 23191480 | CAYELL010000002.1 | timeless | Tortricinae | Tortricini |
| Acleris umbrana genome assembly, contig: RL_8 | 207 | 975 | 70% | 2e-51 | 54.84 | 22734545 | CAYELL010000004.1 | paratim | Tortricinae | Tortricini |
| Aleimma loeflingiana genome assembly, contig: RL_4 | 247 | 1388 | 79% | 9e-64 | 64.36 | 17986703 | CAXSAN010000002.1 | timeless | Tortricinae | Tortricini |
| Tortrix viridana genome assembly, contig: atg000031l_1 | 314 | 1352 | 77% | 2e-85 | 66.11 | 1721106 | CAUJLC010000031.1 | timeless | Tortricinae | Tortricini |

Table S3: Z-chromosomal and autosomal markers designed for QTL analysis. The table lists the marker names, corresponding chromosomes (with chromosome 1 = Z chromosome), GenBank accession numbers, and BUSCO target IDs used for marker design. It also includes the exon numbers flanking the target intron, intron lengths in ES and LS, forward and reverse primer positions and sequences, expected amplicon length in the reference genome, and expected size difference between ES and LS. Additionally, the table specifies which families were tested for each marker and the number of individuals analysed per marker.

| Marker | Chromosome | GenBank Chromosome | BUSCO Target_Id | pre_exon | post_exon | Length intron ES | length intron_LS | forward pos | forward seq | reverse pos | Reverse seq | expected length Wapato | expected size difference ES and LS | Family | Individuals |
|---|---|---|---|---|---|---|---|---|---|---|---|---|---|---|---|
| Z1 | 1 | CM066344.1 | 4414at7088_1 | 7 | 8 | 445 | 577 | 1717151 | TCATGAGCATGCACCTGGAC | 1717795 | CCACGAGGGGCTTTTGGC | 644 | 132 | CA2, CA3, CA4, CA5 | 151 |
| Z2 | 1 | CM066344.1 | 578at7088_4 | 9 | 10 | 1265 | 651 | 5727362 | AGCCACGACATACCCACTTG | 5728088 | GTCGTAGGCCTCCATGTAGC | 726 | 614 | CA2, CA3, CA4, CA5, CA15 | 240 |
| Z3 | 1 | CM066344.1 | 3447at7088_2 | 8 | 9 | 688 | 890 | 8469775 | GCCTCAACCTCGTGACTTGT | 8470514 | TTGTACGGGAAGCTACCTGC | 739 | 202 | CA2, CA3, CA4, CA5, CA15 | 240 |
| Z4 | 1 | CM066344.1 | 1346at7088_5 | 0 | 1 | 925 | 1048 | 14499771 | AAGGCAGTTGGAGGAAGACA | 14500892 | ACAGACCACCTCAAGATCGG | 1121 | 123 | CA2, CA3, CA4, CA5, CA15 | 239 |
| Z5 | 1 | CM066344.1 | 6572at7088 | 3 | 4 | 267 | 353 | 17489221 | GAGATACAGGCCTGCCACC | 17489629 | CCACATCTTCGCGTATCTGGA | 408 | 86 | CA2, CA3, CA4, CA5, CA15 | 241 |
| Z6 | 1 | CM066344.1 | 11456at7088_1 | 1 | 2 | 1559 | 1759 | 27945889 | TCCATCAACAATGCTGTGCA | 27947736 | ACCTGCTTATTTTCCTCTTCACG | 1847 | 200 | CA2, CA3, CA4 | 113 |
| Z7 | 1 | CM066344.8 | 10650at7088_1 | 2 | 3 | 1012 | 1477 | 32353307 | TGTCCAATATCGCACCATCGT | 32354373 | GGGACGATTTACCCCGCTTT | 1066 | 465 | CA2, CA3, CA4, CA5, CA15 | 237 |
| Z8 | 1 | CM066344.1 | 5147at7088_4 | 0 | 1 | 550 | 72 | 37075141 | CCACCCCAATAGCTCCTTTGT | 37075265 | GGACTCATCAAGCTGGATGC | 124 | 478 | CA2, CA3, CA4, CA5, CA15 | 241 |
| Z9 | 1 | CM066344.1 | 1950at7088_9 | 9 | 10 | 346 | 434 | 40960905 | CTTACTGCTGCTATTTATAGAACAGT | 40961384 | GCGACAGTCCCTAAGTGGAA | 479 | 88 | CA2, CA3, CA4, CA5, CA15 | 241 |
| Z10 | 1 | CM066344.1 | 10916at7088 | 3 | 4 | 625 | 571 | 44927241 | TGGTCGTCATTGCCCATGAT | 44927876 | GGAACAGGACCAGCTGCAA | 635 | 54 | CA2, CA3, CA4, CA5, CA15 | 241 |
| **Autosomal marker** | | | | | | | | | | | | | | | |
| Chr2 | 2 | CM066345.1 | 5194at7088_4 | 2 | 3 | 1484 | 863 | 3427483 | CGTCGCGTTAGCATGCTTAA | 3429022 | TCGGCTGAATTTCTCTTCGC | 1539 | 621 | AC11, AC14 | 137 |
| Chr3 | 3 | CM066346.1 | 307at7088_1 | 3 | 4 | 676 | 745 | 15370273 | TGACCAACGTGTCAGAGGTG | 15371000 | GTCGAACACCGTGGTTCCTA | 727 | 69 | AC11, AC14 | 137 |
| Chr4 | 4 | CM066347.1 | 163at7088_1 | 28 | 29 | 882 | 658 | 9652570 | GCATCTTCAAATATGACAAAAGCCA | 9653284 | TCCGGGATGTACACGTTTGT | 714 | 224 | AC11, AC14 | 137 |

| | | | | | | | | | | | | | | | |
|---|---|---|---|---|---|---|---|---|---|---|---|---|---|---|---|
| Chr8 | 8 | CM066351.1 | 6047at7088_1 | 5 | 6 | 743 | 1070 | 18959253 | GTTCTGCAGCAGACCAGTCT | 18960370 | TCCTGGAGAAAATATTTCAGGGTGA | 1117 | 327 | AC11, AC14 | 137 |
| Chr9 | 9 | CM066352.1 | 5219at7088_3 | 11 | 12 | 407 | 1012 | 2786623 | TGATGAACGCACCGAGGATT | 2787082 | CGCGTCACTTCCTTGCCA | 459 | 605 | AC11, AC14 | 137 |
| Chr10 | 10 | CM066353.1 | 8812at7088 | 3 | 4 | 650 | 258 | 12415966 | CCAGGTAGAAGCTGACGTGG | 12416668 | TGCCATCTATCCCAAGACTGC | 702 | 392 | AC11 | 61 |
| Chr11 | 11 | CM066354.1 | 15635at7088_5 | 0 | 1 | 937 | 832 | 5504275 | CCGTCGTTGCGGTAGTAGTT | 5505179 | CGGCGTCTTACCCCAGGT | 904 | 105 | AC11, AC14 | 137 |
| Chr12 | 12 | CM066355.1 | 2599at7088_1 | 6 | 7 | 289 | 376 | 6231955 | TTCACCGTGGAAGCCCTTTG | 6232319 | GGGACACGCATACTAGACAGG | 364 | 87 | AC11, AC14 | 137 |
| Chr14 | 14 | CM066357.1 | 10562at7088_1 | 1 | 2 | 662 | 741 | 11468177 | TGAAGACCCTTATATTAGAGCTTTCCA | 11468976 | CTCACACAGGCGGAGGAAAT | 799 | 79 | AC11, AC14 | 137 |
| Chr16 | 16 | CM066359.1 | 8151at7088_1 | 2 | 3 | 1111 | 1342 | 6397475 | GACCAGATCGATGAGAACCTCA | 6398752 | CCGTCTCGGCTTCTTTTTCT | 1277 | 231 | AC11, AC14 | 136 |
| Chr17 | 17 | CM066360.1 | 3345at7088_3 | 2 | 3 | 638 | 279 | 17518883 | TGCGACTTAGACCTCACCAC | 17519569 | ATGCTGTTCAGCCATCCCTG | 686 | 359 | AC11, AC14 | 137 |
| Chr18 | 18 | CM066361.1 | 6683at7088_6 | 5 | 6 | 1119 | 508 | 9883541 | TGCTTCCGACTTGTGGGTTG | 9884110 | GGGTTAGTAACAATTCACGAGTGT | 569 | 611 | AC11, AC14 | 137 |
| Chr19 | 19 | CM066362.1 | 13220at7088_1 | 1 | 2 | 1304 | 1027 | 13838601 | GGTCTTCGACGCGTTTCTCA | 13839700 | AGCGAGGGAAAACAGCCTTA | 1099 | 277 | AC11, AC14 | 137 |
| Chr22 | 22 | CM066365.1 | 12123at7088_0 | 2 | 3 | 670 | 486 | 6080002 | TTTGCTGTTGCTGCACCAC | 6080540 | GTCAAACCGAGCAAGCCAAG | 538 | 184 | AC11, AC14 | 137 |
| Chr23 | 23 | CM066366.1 | 5341at7088_0 | 1 | 2 | 151 | 605 | 13309208 | CTCTCGCTCTTGCTCGGG | 13309856 | GGGAGGCTGGGGCTGATG | 648 | 454 | AC11, AC14 | 136 |
| Chr24 | 24 | CM066367.1 | 10107at7088_1 | 4 | 5 | 437 | 1964 | 9245835 | GACTCTCGGCTGCCATCG | 9246572 | TGAGCGACACGAAAAATAGATTC | 737 | 1527 | AC11, AC14 | 137 |
| Chr25 | 25 | CM066368.1 | 4504at7088_2 | 1 | 2 | 950 | 1272 | 2049362 | CGAAGACTCCTACGCACCTG | 2050688 | AGATGATGACGAGGTTAGTATACGT | 1326 | 322 | AC11, AC14 | 137 |
| Chr26 | 26 | CM066369.1 | 6269at7088_1 | 5 | 6 | 1115 | 750 | 417358 | GGCACACCCTGTACATAAACT | 418150 | GTGCTGCCTTGCAATGGAC | 792 | 365 | AC11 | 61 |

Table S4: Location of marker Z1 to Z10 in the *Bombyx mori* reference genome. Marker Z1-Z6 are located on *B. mori* chromosome 1 (= Z chromosome), while marker Z7-Z10 are located on *B. mori* chromosome 15.

| **Marker** | **Chromosome** | **Start on *B. mori* chromosome** |
| --- | --- | --- |
| Z1 | BmChr01 | 2.940 Mb |
| Z2 | BmChr01 | 3.870 Mb |
| Z3 | BmChr01 | 6.612 Mb |
| Z4 | BmChr01 | 10.938 Mb |
| Z5 | BmChr01 | 13.502 Mb |
| Z6 | BmChr01 | 15.465 Mb |
| Z7 | BmChr15 | 11.964 Mb |
| Z8 | BmChr15 | 8.714 Mb |
| Z9 | BmChr15 | 5.628 Mb |
| Z10 | BmChr15 | 2.891Mb |

Table S5: Evaluation of alternative marker orders on the Z chromosome using the ripple() function in R/qtl. Alternative marker orders were evaluated for all families combined and for individual crossing families using the ripple function. Markers without genotype information (Z6) in individual crossing families (CA5, CA15) were retained in the marker order but provided no informative recombination data for the respective families. Marker positions are color-coded according to their initial order. LOD scores indicate the relative support for each alternative marker order compared with the initial order, while map lengths are reported in centimorgans (cM).

| **Family** | **combination** | **Order of markers Z1 to Z10** | | | | | | | | | | **LOD** | **Length cM** |
|---|---|---|---|---|---|---|---|---|---|---|---|---|---|
| | Initial | Z1 | Z2 | Z3 | Z4 | Z5 | Z6 | Z7 | Z8 | Z9 | Z10 | | 88.15 |
| All families | 1 | 1 | 2 | 3 | 4 | 5 | 7 | 6 | 8 | 9 | 10 | 6.84E-04 | 88.16 |
| | 2 | 1 | 2 | 3 | 4 | 5 | 7 | 8 | 6 | 9 | 10 | 6.84E-04 | 88.16 |
| | 3 | 1 | 2 | 3 | 4 | 5 | 7 | 6 | 9 | 8 | 10 | 6.84E-04 | 88.16 |
| | 4 | 1 | 2 | 3 | 4 | 5 | 7 | 8 | 9 | 6 | 10 | 6.84E-04 | 88.16 |
| | 5 | 1 | 2 | 3 | 4 | 5 | 7 | 9 | 8 | 6 | 10 | 6.84E-04 | 88.16 |
| | 6 | 1 | 2 | 3 | 4 | 5 | 7 | 9 | 6 | 8 | 10 | 6.84E-04 | 88.16 |
| CA2 | Initial | Z1 | Z2 | Z3 | Z4 | Z5 | Z6 | Z7 | Z8 | Z9 | Z10 | | 89.37 |
| | 1 | 1 | 2 | 3 | 4 | 5 | 9 | 6 | 8 | 7 | 10 | 1.62E+00 | 95.63 |
| | 2 | 1 | 2 | 3 | 4 | 5 | 9 | 8 | 6 | 7 | 10 | 1.62E+00 | 95.63 |
| | 3 | 1 | 2 | 3 | 4 | 5 | 6 | 9 | 8 | 7 | 10 | 1.62E+00 | 95.63 |
| | 4 | 1 | 2 | 3 | 4 | 5 | 8 | 9 | 6 | 7 | 10 | 1.62E+00 | 95.63 |
| | 5 | 1 | 2 | 3 | 4 | 5 | 6 | 8 | 9 | 7 | 10 | 1.62E+00 | 95.63 |
| | 6 | 1 | 2 | 3 | 4 | 5 | 8 | 6 | 9 | 7 | 10 | 1.62E+00 | 95.63 |
| CA3 | Initial | Z1 | Z2 | Z3 | Z4 | Z5 | Z6 | Z7 | Z8 | Z9 | Z10 | | 66.97 |
| | 1 | 1 | 3 | 2 | 4 | 5 | 6 | 7 | 8 | 9 | 10 | 0 | 66.97 |
| | 2 | 1 | 2 | 3 | 4 | 6 | 5 | 7 | 8 | 9 | 10 | 0 | 66.97 |
| | 3 | 1 | 2 | 3 | 4 | 5 | 7 | 6 | 8 | 9 | 10 | 0 | 66.97 |
| | 4 | 1 | 2 | 3 | 4 | 7 | 5 | 6 | 8 | 9 | 10 | 0 | 66.97 |
| | 5 | 1 | 2 | 3 | 4 | 6 | 7 | 5 | 8 | 9 | 10 | 0 | 66.97 |

| | | | | | | | | | | | | | |
|---|---|---|---|---|---|---|---|---|---|---|---|---|---|
| | 6 | 1 | 2 | 3 | 4 | 7 | 6 | 5 | 8 | 9 | 10 | 0 | 66.97 |
| | 7 | 1 | 2 | 3 | 4 | 5 | 6 | 8 | 7 | 9 | 10 | 0 | 66.97 |
| | 8 | 1 | 2 | 3 | 4 | 5 | 8 | 6 | 7 | 9 | 10 | 0 | 66.97 |
| | 9 | 1 | 2 | 3 | 4 | 5 | 7 | 8 | 6 | 9 | 10 | 0 | 66.97 |
| | 10 | 1 | 2 | 3 | 4 | 5 | 8 | 7 | 6 | 9 | 10 | 0 | 66.97 |
| | 11 | 1 | 2 | 3 | 4 | 6 | 5 | 8 | 7 | 9 | 10 | 0 | 66.97 |
| | 12 | 1 | 2 | 3 | 4 | 8 | 5 | 6 | 7 | 9 | 10 | 0 | 66.97 |
| | 13 | 1 | 2 | 3 | 4 | 7 | 5 | 8 | 6 | 9 | 10 | 0 | 66.97 |
| | 14 | 1 | 2 | 3 | 4 | 8 | 5 | 7 | 6 | 9 | 10 | 0 | 66.97 |
| | 15 | 1 | 2 | 3 | 4 | 6 | 8 | 5 | 7 | 9 | 10 | 0 | 66.97 |
| | 16 | 1 | 2 | 3 | 4 | 8 | 6 | 5 | 7 | 9 | 10 | 0 | 66.97 |
| | 17 | 1 | 2 | 3 | 4 | 7 | 8 | 5 | 6 | 9 | 10 | 0 | 66.97 |
| | 18 | 1 | 2 | 3 | 4 | 8 | 7 | 5 | 6 | 9 | 10 | 0 | 66.97 |
| | 19 | 1 | 2 | 3 | 4 | 6 | 7 | 8 | 5 | 9 | 10 | 0 | 66.97 |
| | 20 | 1 | 2 | 3 | 4 | 6 | 8 | 7 | 5 | 9 | 10 | 0 | 66.97 |
| | 21 | 1 | 2 | 3 | 4 | 7 | 6 | 8 | 5 | 9 | 10 | 0 | 66.97 |
| | 22 | 1 | 2 | 3 | 4 | 8 | 6 | 7 | 5 | 9 | 10 | 0 | 66.97 |
| | 23 | 1 | 2 | 3 | 4 | 7 | 8 | 6 | 5 | 9 | 10 | 0 | 66.97 |
| | 24 | 1 | 2 | 3 | 4 | 8 | 7 | 6 | 5 | 9 | 10 | 0 | 66.97 |
| | 25 | 1 | 2 | 3 | 4 | 5 | 6 | 7 | 9 | 8 | 10 | 0 | 66.97 |
| | 26 | 1 | 2 | 3 | 4 | 5 | 6 | 9 | 7 | 8 | 10 | 0 | 66.97 |
| | 27 | 1 | 2 | 3 | 4 | 5 | 6 | 8 | 9 | 7 | 10 | 0 | 66.97 |
| | 28 | 1 | 2 | 3 | 4 | 5 | 6 | 9 | 8 | 7 | 10 | 0 | 66.97 |
| | 29 | 1 | 2 | 3 | 4 | 5 | 7 | 6 | 9 | 8 | 10 | 0 | 66.97 |
| | 30 | 1 | 2 | 3 | 4 | 5 | 9 | 6 | 7 | 8 | 10 | 0 | 66.97 |
| | 31 | 1 | 2 | 3 | 4 | 5 | 8 | 6 | 9 | 7 | 10 | 0 | 66.97 |
| | 32 | 1 | 2 | 3 | 4 | 5 | 9 | 6 | 8 | 7 | 10 | 0 | 66.97 |
| | 33 | 1 | 2 | 3 | 4 | 5 | 7 | 9 | 6 | 8 | 10 | 0 | 66.97 |
| | 34 | 1 | 2 | 3 | 4 | 5 | 9 | 7 | 6 | 8 | 10 | 0 | 66.97 |
| | 35 | 1 | 2 | 3 | 4 | 5 | 8 | 9 | 6 | 7 | 10 | 0 | 66.97 |

| | | | | | | | | | | | | | |
|---|---|---|---|---|---|---|---|---|---|---|---|---|---|
| | 36 | 1 | 2 | 3 | 4 | 5 | 9 | 8 | 6 | 7 | 10 | 0 | 66.97 |
| | 37 | 1 | 2 | 3 | 4 | 5 | 7 | 8 | 9 | 6 | 10 | 0 | 66.97 |
| | 38 | 1 | 2 | 3 | 4 | 5 | 7 | 9 | 8 | 6 | 10 | 0 | 66.97 |
| | 39 | 1 | 2 | 3 | 4 | 5 | 8 | 7 | 9 | 6 | 10 | 0 | 66.97 |
| | 40 | 1 | 2 | 3 | 4 | 5 | 9 | 7 | 8 | 6 | 10 | 0 | 66.97 |
| | 41 | 1 | 2 | 3 | 4 | 5 | 8 | 9 | 7 | 6 | 10 | 0 | 66.97 |
| | 42 | 1 | 2 | 3 | 4 | 5 | 9 | 8 | 7 | 6 | 10 | 0 | 66.97 |
| CA4 | Initial | Z1 | Z2 | Z3 | Z4 | Z5 | Z6 | Z7 | Z8 | Z9 | Z10 | | 27.61 |
| | 1 | 1 | 4 | 2 | 3 | 5 | 6 | 7 | 8 | 9 | 10 | 2.59E-09 | 27.61 |
| | 2 | 1 | 4 | 3 | 2 | 5 | 6 | 7 | 8 | 9 | 10 | 2.59E-09 | 27.61 |
| CA5 | Initial | Z1 | Z2 | Z3 | Z4 | Z5 | Z6 | Z7 | Z8 | Z9 | Z10 | | 55.37 |
| | 1 | 1 | 2 | 4 | 6 | 3 | 5 | 7 | 8 | 9 | 10 | 8.47E-02 | 58.93 |
| | 2 | 1 | 2 | 6 | 4 | 3 | 5 | 7 | 8 | 9 | 10 | 8.47E-02 | 58.93 |
| | 3 | 1 | 2 | 4 | 3 | 6 | 5 | 7 | 8 | 9 | 10 | 8.47E-02 | 58.93 |
| | 4 | 1 | 2 | 4 | 3 | 5 | 6 | 7 | 8 | 9 | 10 | 8.47E-02 | 58.93 |
| CA15 | Initial | Z1* | Z2 | Z3 | Z4 | Z5 | Z6 | Z7 | Z8 | Z9 | Z10 | | 19.92 |
| | 1 | | 1 | 2 | 4 | 5 | 3 | 6 | 7 | 8 | 9 | 1.92E+00 | 21.54 |
| | 2 | | 1 | 2 | 4 | 3 | 5 | 6 | 7 | 8 | 9 | 1.92E+00 | 21.54 |
| | 3 | | 1 | 5 | 2 | 4 | 3 | 6 | 7 | 8 | 9 | 1.92E+00 | 21.54 |
| | 4 | | 1 | 2 | 4 | 3 | 6 | 5 | 7 | 8 | 9 | 1.92E+00 | 21.54 |
| | 5 | | 1 | 2 | 5 | 4 | 3 | 6 | 7 | 8 | 9 | 1.92E+00 | 21.54 |

* Z1 was not informative for family CA15 and was not tested

Table S6: Test for Mendelian inheritance of markers. Given are the marker names, the corresponding chromosome, the relative occurrence of each genotype, the p value of the $chi^2$ test on Mendelian inheritance and the Bonferroni adjusted p-value.

| Marker | chr | EE | EL | EY | LY | P value | adjusted P value Bonferroni | Mendelian inheritance |
|---|---|---|---|---|---|---|---|---|
| A45.8 | chr2 | 54.74 | 45.26 | 0 | 0 | 0.267 | 1.000 | Y |
| A46.2 | chr3 | 59.85 | 40.15 | 0 | 0 | 0.021 | 0.590 | Y |
| A47.5 | chr4 | 51.09 | 48.91 | 0 | 0 | 0.798 | 1.000 | Y |
| A51.8 | chr8 | 45.99 | 54.01 | 0 | 0 | 0.347 | 1.000 | Y |
| A52.4 | chr9 | 54.01 | 45.99 | 0 | 0 | 0.347 | 1.000 | Y |
| A53.5 | chr10 | 45.9 | 54.10 | 0 | 0 | 0.522 | 1.000 | Y |
| A54.4 | chr11 | 48.91 | 51.09 | 0 | 0 | 0.797 | 1.000 | Y |
| A55.4 | chr12 | 59.12 | 40.88 | 0 | 0 | 0.032 | 0.915 | Y |
| A57.2 | chr14 | 45.26 | 54.74 | 0 | 0 | 0.266 | 1.000 | Y |
| A59.4 | chr16 | 51.47 | 48.53 | 0 | 0 | 0.731 | 1.000 | Y |
| A60.4 | chr17 | 51.82 | 48.18 | 0 | 0 | 0.669 | 1.000 | Y |
| A61.2 | chr18 | 47.45 | 52.55 | 0 | 0 | 0.549 | 1.000 | Y |
| A62.6 | chr19 | 55.47 | 44.53 | 0 | 0 | 0.200 | 1.000 | Y |
| A65.9 | chr22 | 37.96 | 62.04 | 0 | 0 | 0.004 | 0.134 | Y |
| A66.10 | chr23 | 46.32 | 53.68 | 0 | 0 | 0.391 | 1.000 | Y |
| A67.8 | chr24 | 43.07 | 56.93 | 0 | 0 | 0.104 | 1.000 | Y |
| A68.5 | chr25 | 41.61 | 58.39 | 0 | 0 | 0.049 | 1.000 | Y |
| A69.1 | chr26 | 42.62 | 57.38 | 0 | 0 | 0.249 | 1.000 | Y |
| Z1 | Z | 20.00 | 29.33 | 27.33 | 23.33 | 0.209 | 1.000 | Y |
| Z2 | Z | 25.85 | 25.42 | 28.81 | 19.92 | 0.146 | 1.000 | Y |
| Z3 | Z | 25.00 | 26.67 | 27.50 | 20.83 | 0.310 | 1.000 | Y |
| Z4 | Z | 26.78 | 25.52 | 27.20 | 20.50 | 0.313 | 1.000 | Y |
| Z5 | Z | 25.73 | 26.14 | 28.22 | 19.92 | 0.177 | 1.000 | Y |
| Z6 | Z | 22.12 | 30.09 | 28.32 | 19.47 | 0.199 | 1.000 | Y |
| Z7 | Z | 27.43 | 25.32 | 27.85 | 19.41 | 0.151 | 1.000 | Y |
| Z8 | Z | 26.16 | 24.89 | 28.69 | 20.25 | 0.171 | 1.000 | Y |
| Z9 | Z | 25.73 | 26.14 | 28.22 | 19.92 | 0.177 | 1.000 | Y |
| Z10 | Z | 25.73 | 26.14 | 28.63 | 19.50 | 0.123 | 1.000 | Y |

Table S7: List of species in the Olethreutinae subfamily that were investigated for *timeless* and *paratim.*

| Tribe | Species | Occurence of *paratim* |
|---|---|---|
| Bactrini | *Bactra lancealana* | yes |
| Eucosmini | *Epiblema cirsiana* | yes |
| | *Epiblema costipunctana* | yes |
| | *Epiblema foenella* | yes |
| | *Epiblema scutulana* | yes |
| | *Epinotia bilunana* | yes |
| | *Epinotia brunnichana* | yes |
| | *Epinotia demarniana* | yes |
| | *Epiblema nisella* | yes |
| | *Epinotia ramella* | yes |
| | *Epinotia tenerana* | yes |
| | *Eucosma cana* | yes |
| | *Notocelia uddmanniana* | yes |
| | *Rhyacionia pinicolana* | yes |
| Grapholitini | *Cydia amplana* | yes |
| | *Cydia fagiglandana* | yes |
| | *Cydia pomonella* | yes |
| | *Cydia splendana* | yes |
| | *Cydia strobilella* | yes |
| | *Lathronympha strigana* | yes |
| | *Thaumatotibia leucotreta* | yes |
| | *Grapholita jungiella* | no |
| | *Pammene aurita* | no |
| | *Pammene fasciana* | no |
| | *Pammene giganteana* | no |
| | *Pammene regiana* | no |
| | *Pammene rhediella* | no |
| Olethreutini | *Celypha lacunana* | yes |
| | *Celypha striana* | yes |
| | *Orthotaenia undulana* | yes |
| | *Apotomis betuletana* | no |
| | *Apotomis capreana* | no |
| | *Apotomis turbidana* | no |
| | *Eudemis profundana* | no |
| | *Hedya pruniana* | no |
| | *Hedya salicella* | no |
| Enharmiini | | no genome sequences at Sept 30,2025 |
| Endothiini | | no genome sequences at Sept 30, 2025 |
| Gatesclarkeanini | | no genome sequences at Sept 30, 2025 |
| Microcorsini | | no genome sequences at Sept 30, 2025 |

The Figures S1 to S24 show the pupation curves of all families of the crossing and backcrossing experiments. Note that family designation of all backcrosses were switched for formal reasons when compared to the laboratory notes, i.e. family AC in this document corresponds to family CA in the laboratory notes, and so on.

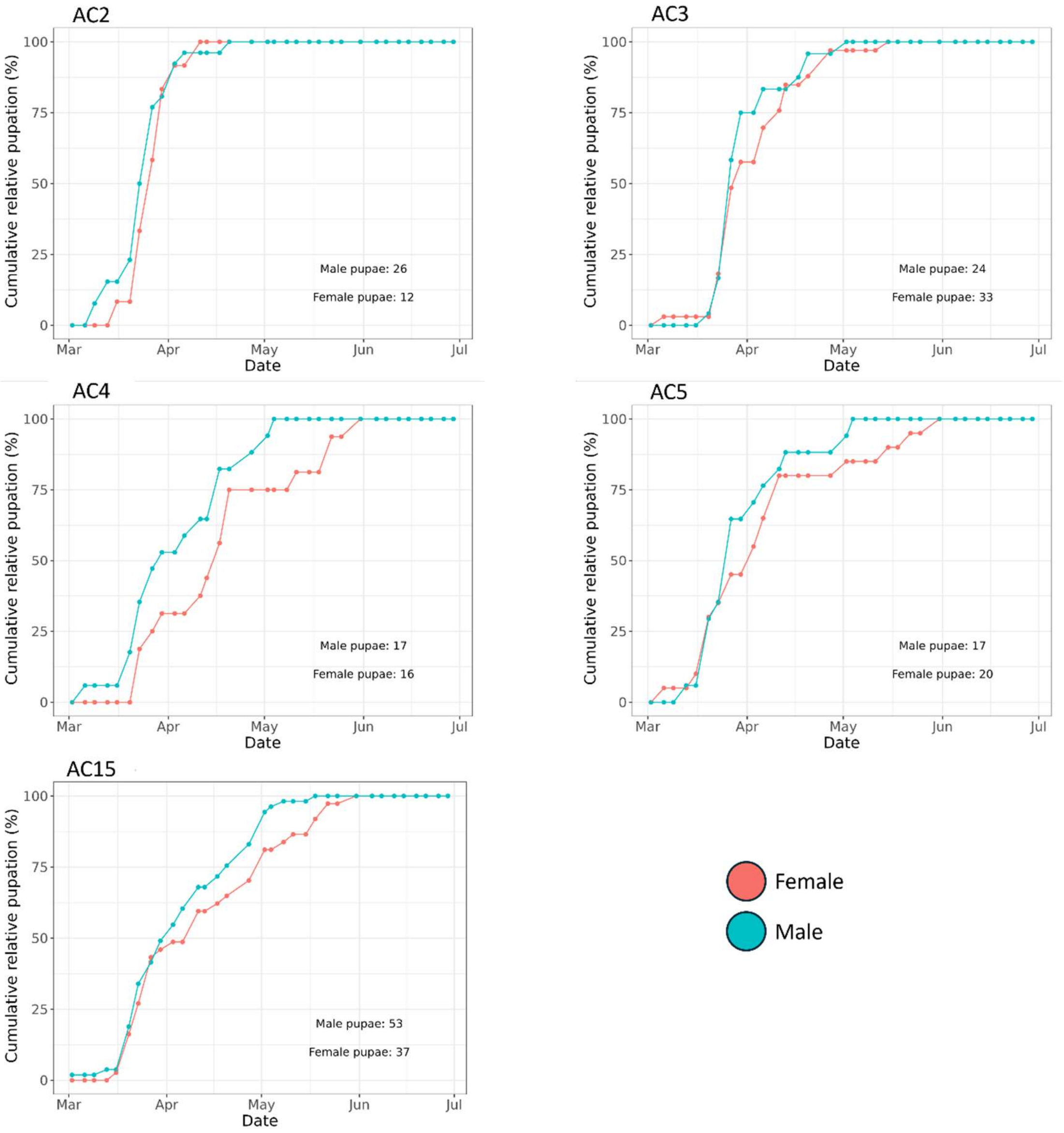

Figure S1: Cumulative relative pupation (%) of family AC2, AC3, AC4, AC5 and AC15 used for testing Z chromosomal involvement in diapause termination. Note: AC15 derived from a different grandparental P crossing than the other 4 families. Females are shown in red, males are shown in turquoise. Given are the number of pupated individuals in the family.

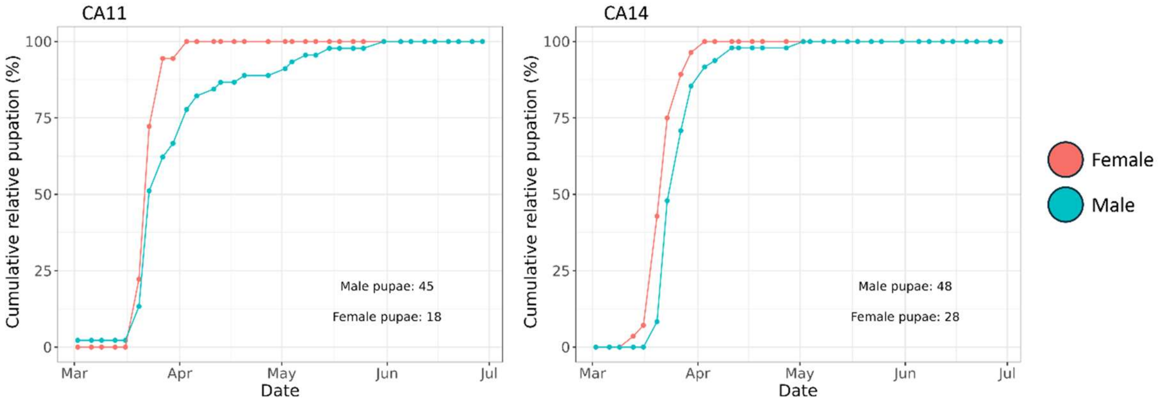

Figure S2: Cumulative relative pupation (%) of family CA11 and CA14 used for testing autosomal involvement in diapause termination. Females are shown in red, males are shown in turquoise. Given are the number of pupated individuals in the family.

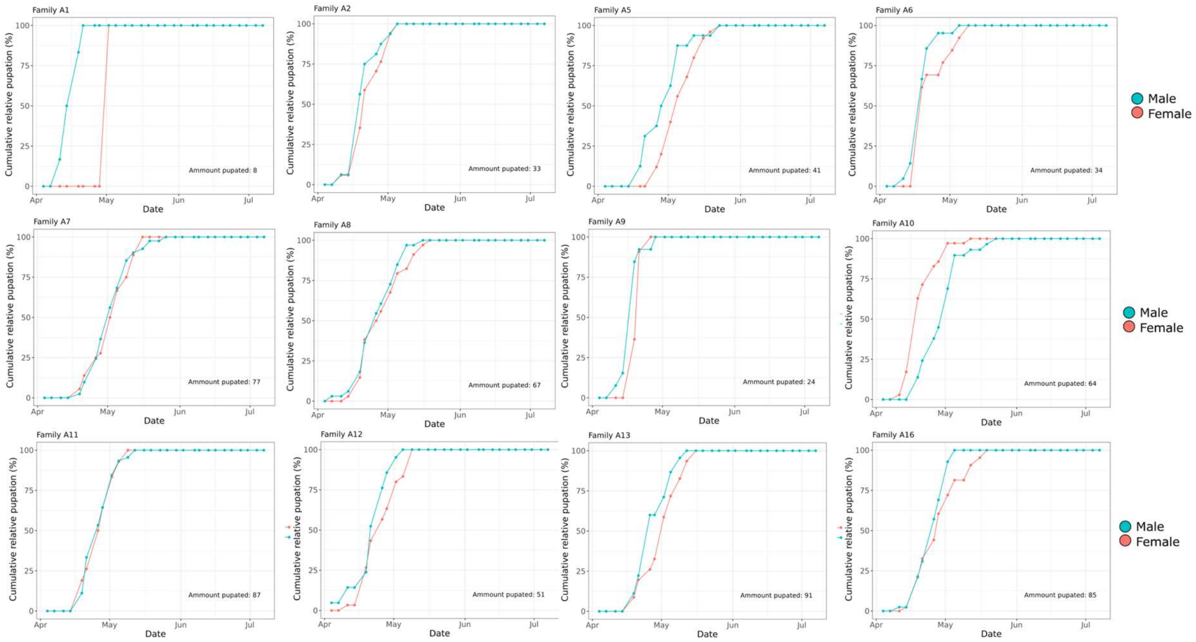

Figure S3: Pupation curve of the family A1 to A16. Males are given in turquoise while females are given in red. Number of pupated individuals is given in the plot.

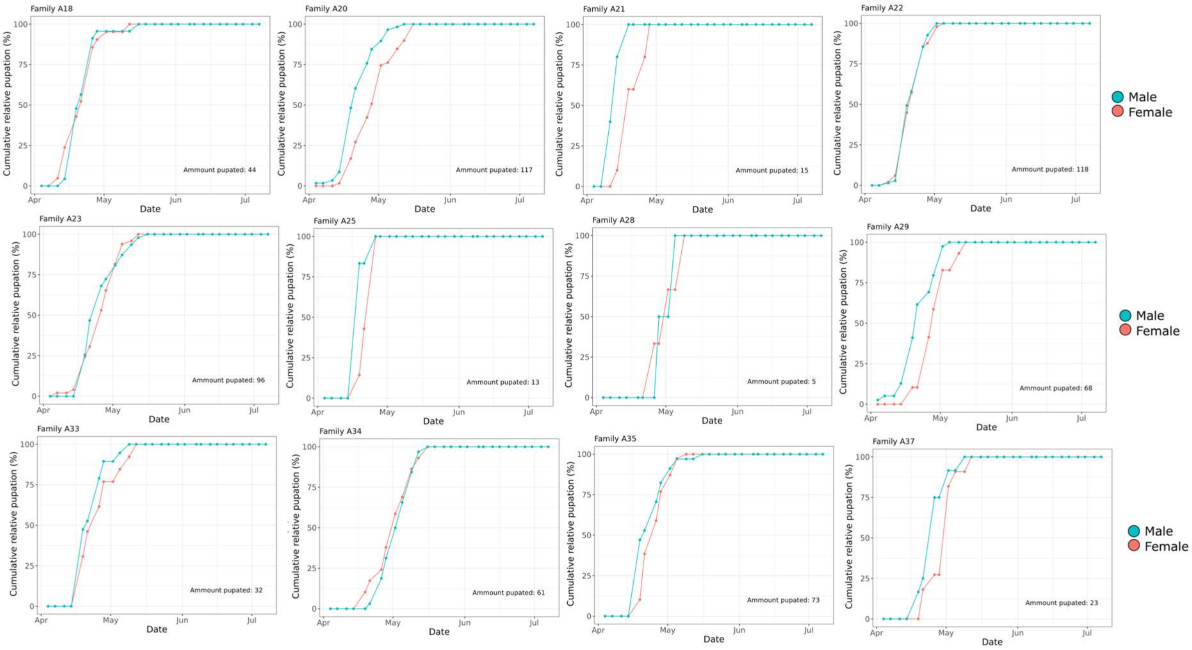

Figure S4: Pupation curve of the family A18 to A37. Males are given in turquoise while females are given in red. Number of pupated individuals is given in the plot.

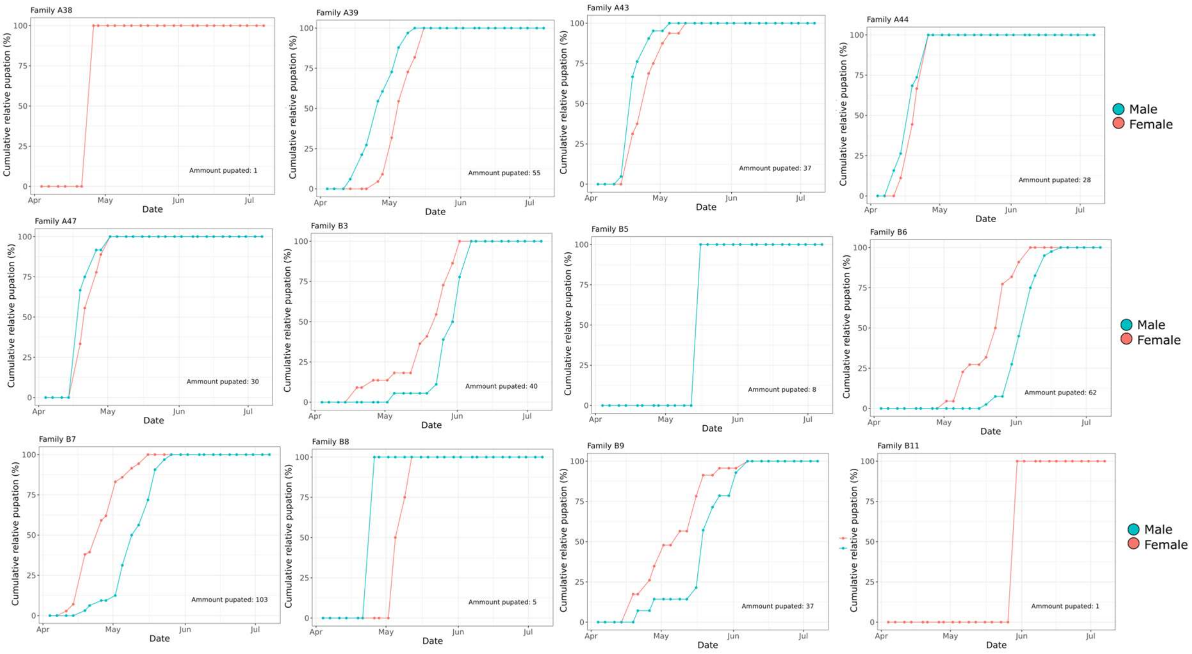

Figure S5: Pupation curve of the family A38 to B11. Males are given in turquoise while females are given in red. Number of pupated individuals is given in the plot.

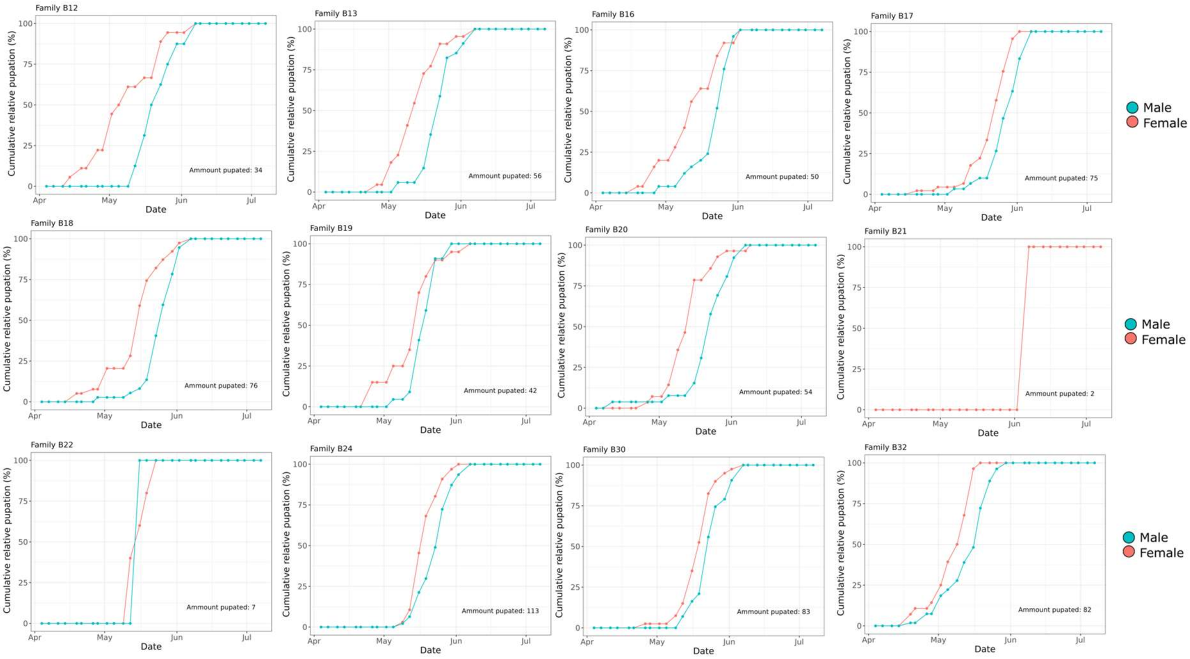

Figure S6: Pupation curve of the family B12 to B32. Males are given in turquoise while females are given in red. Number of pupated individuals is given in the plot.

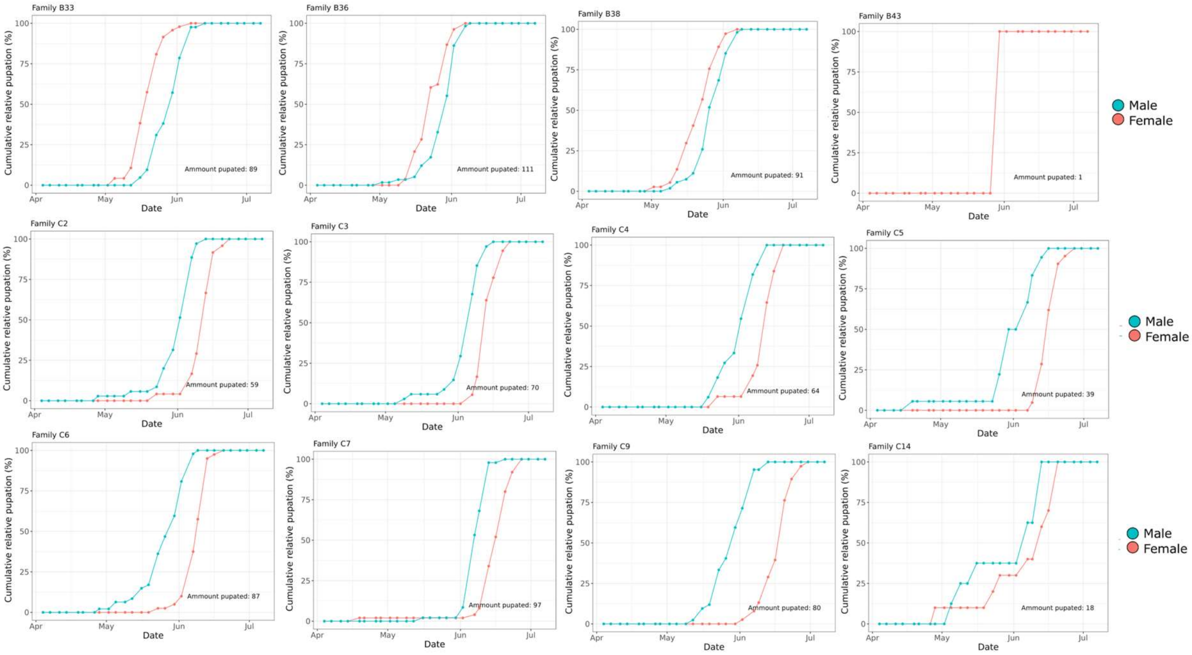

Figure S7: Pupation curve of the family B33 to C14. Males are given in turquoise while females are given in red. Number of pupated individuals is given in the plot.

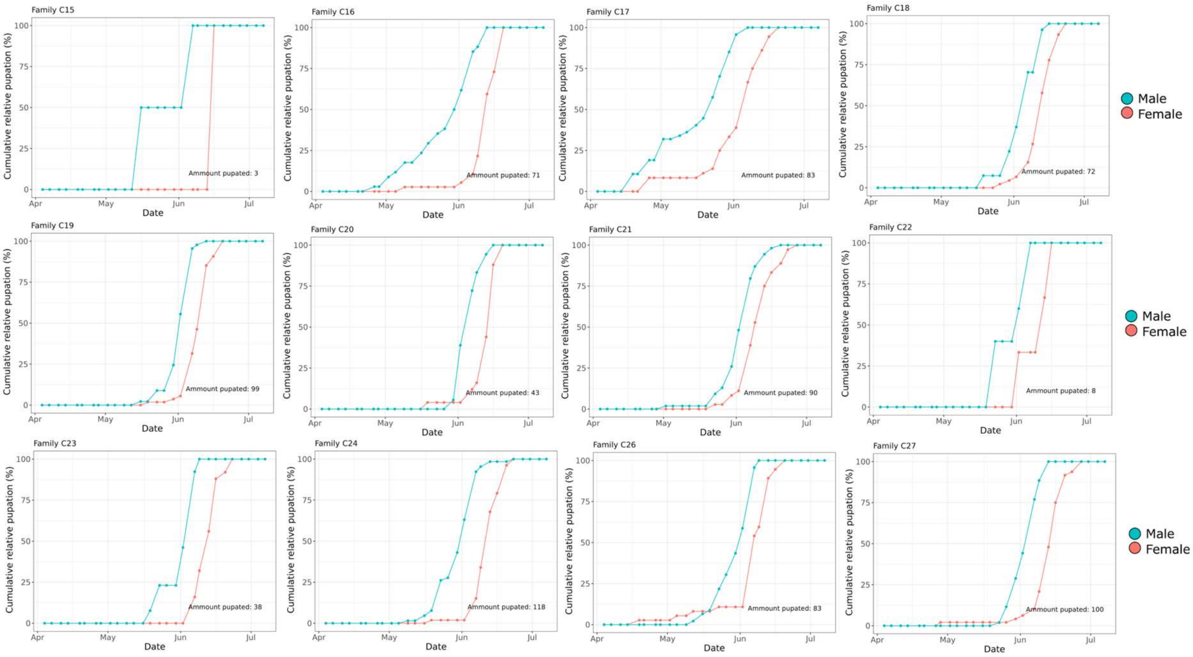

Figure S8: Pupation curve of the family C15 to C27. Males are given in turquoise while females are given in red. Number of pupated individuals is given in the plot.

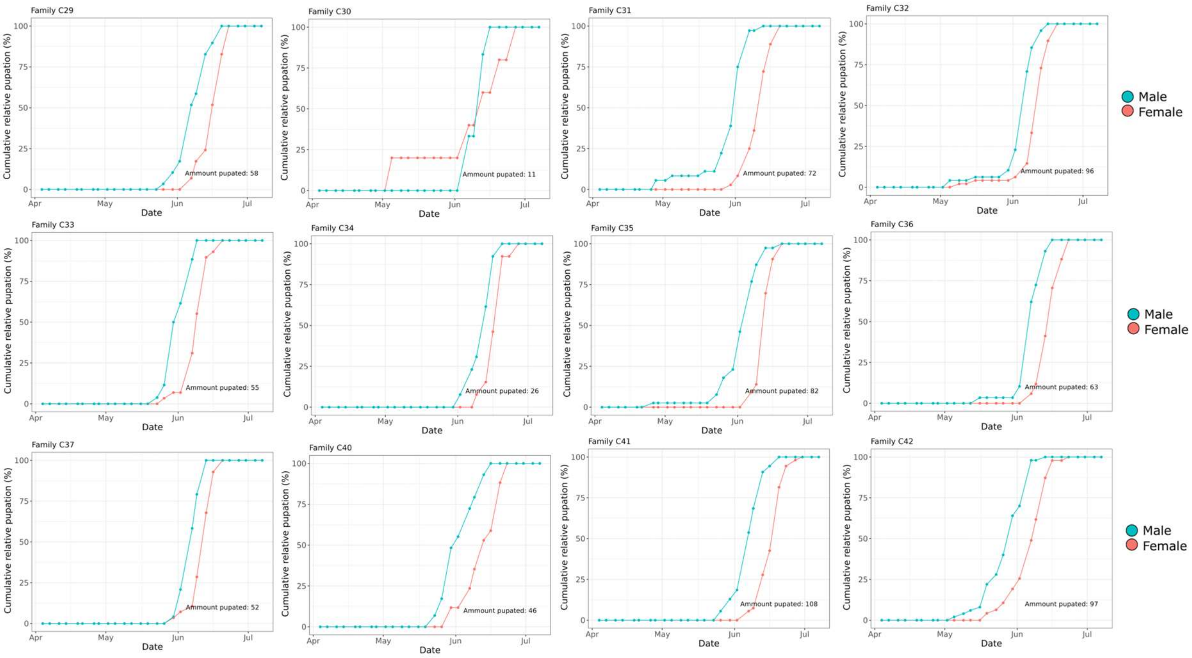

Figure S9: Pupation curve of the family C29 to C42. Males are given in turquoise while females are given in red. Number of pupated individuals is given in the plot.

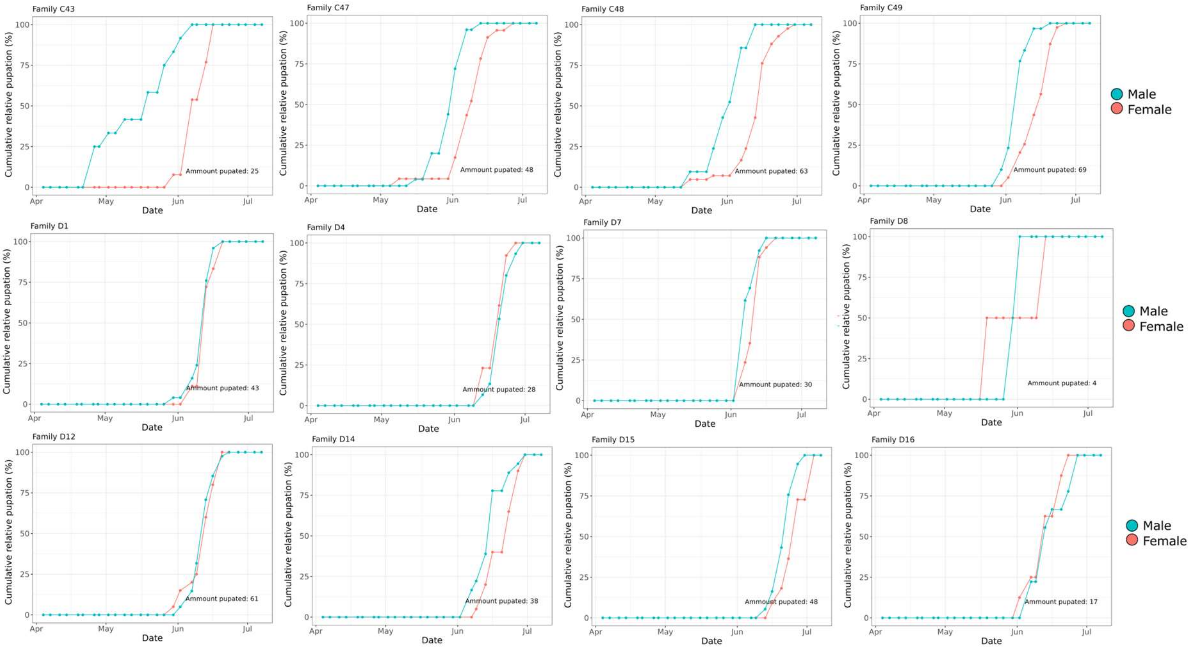

Figure S10: Pupation curve of the family C43 to D16. Males are given in turquoise while females are given in red. Number of pupated individuals is given in the plot.

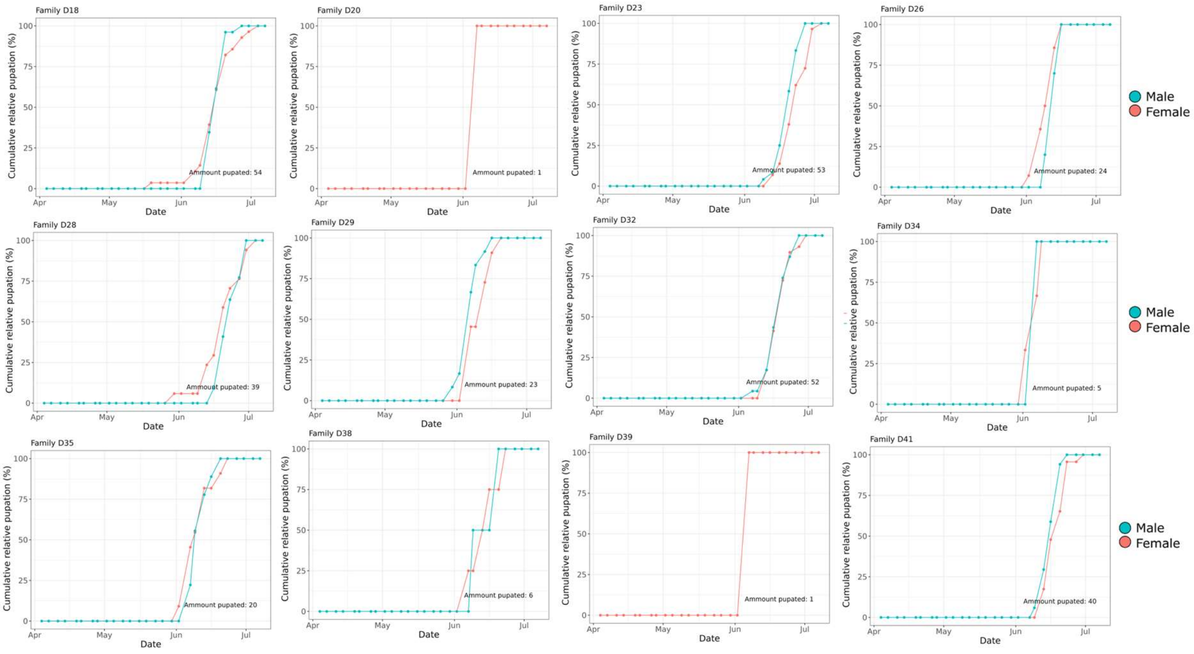

Figure S11: Pupation curve of the family D18 to D41. Males are given in turquoise while females are given in red. Number of pupated individuals is given in the plot.

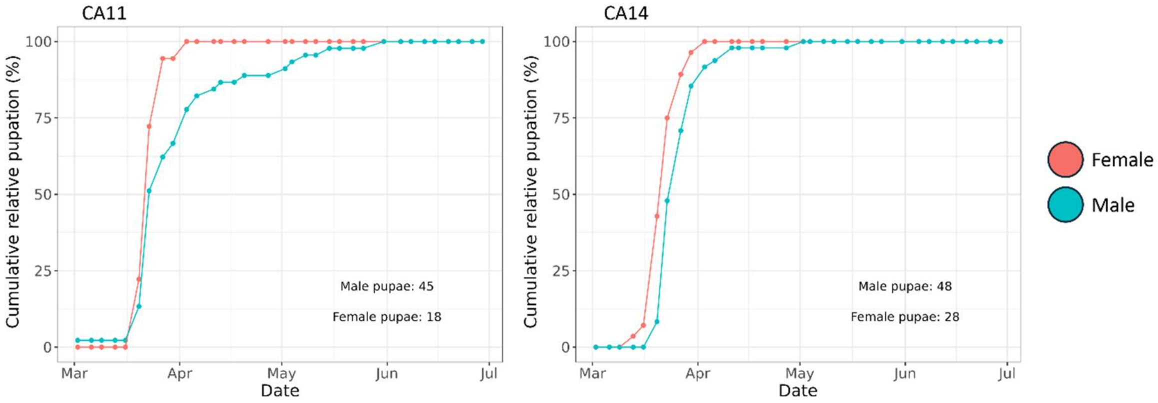

Figure S12: Cumulative relative pupation (%) of family CA11 and CA14 used for testing autosomal involvement in diapause termination. Females are shown in red, males are shown in turquoise. Given are the number of pupated individuals in the family.

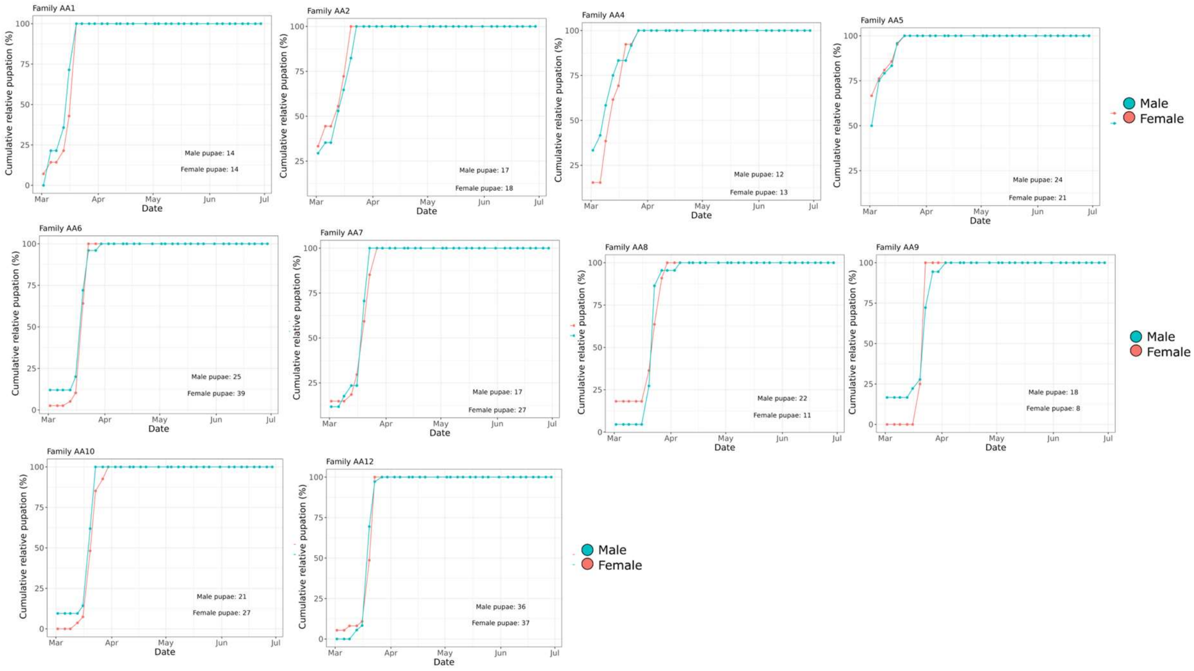

Figure S13: Pupation curve of family AA. Males are shown in turquoise and females in red. The plot indicates the number of individuals that have pupated.

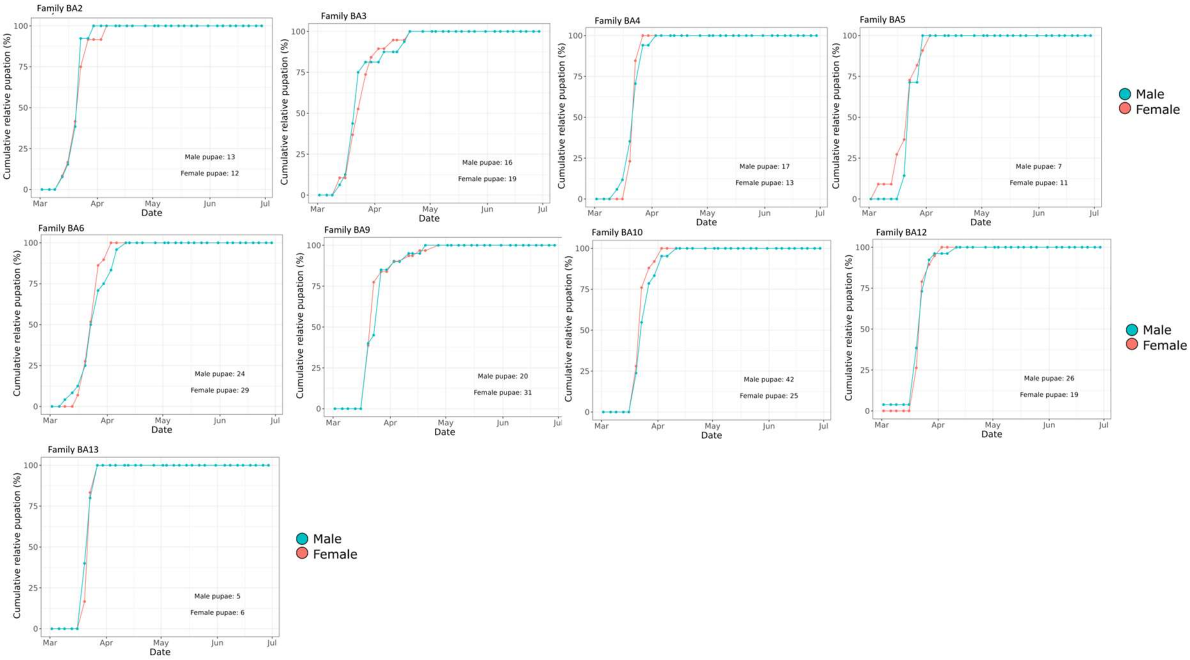

Figure S14: Pupation curve of family BA. Males are shown in turquoise and females in red. The plot indicates the number of individuals that have pupated.

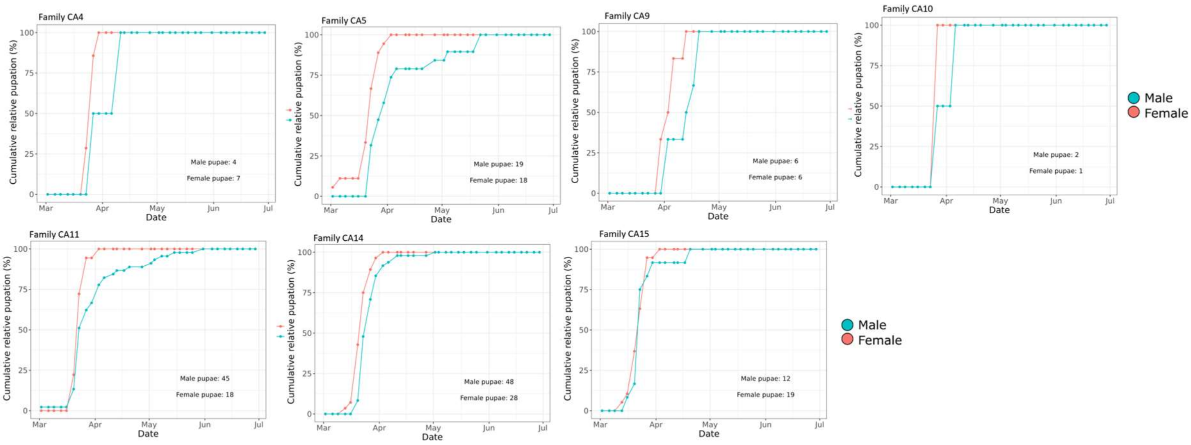

Figure S15: Pupation curve of family CA. Males are shown in turquoise and females in red. The plot indicates the number of individuals that have pupated.

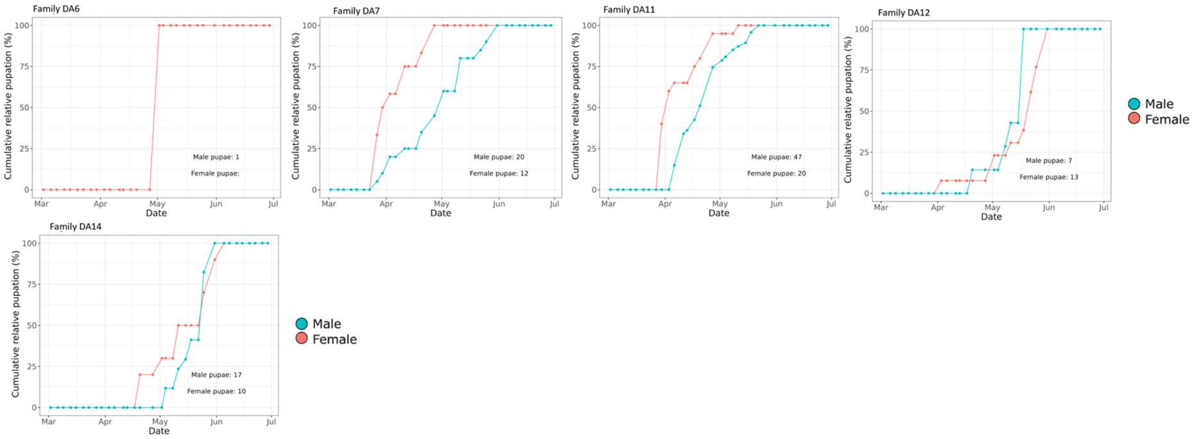

Figure S16: Pupation curve of family DA. Males are shown in turquoise and females in red. The plot indicates the number of individuals that have pupated.

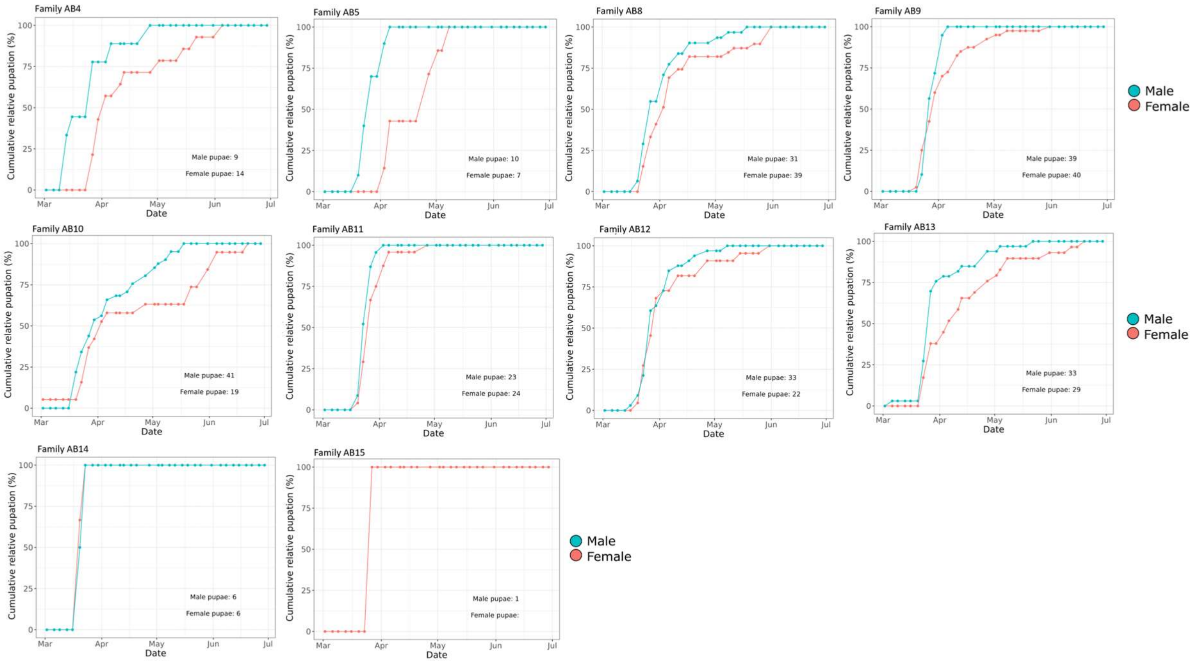

Figure S17: Pupation curve of family AB. Males are shown in turquoise and females in red. The plot indicates the number of individuals that have pupated.

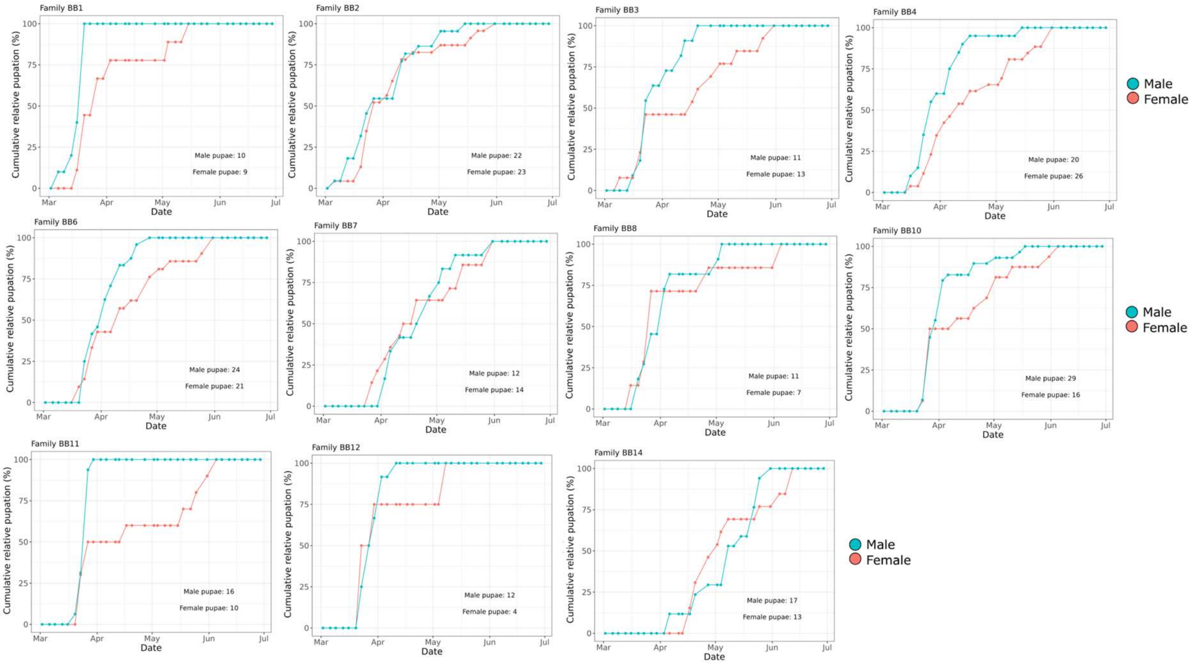

Figure S18: Pupation curve of family BB. Males are shown in turquoise and females in red. The plot indicates the number of individuals that have pupated.

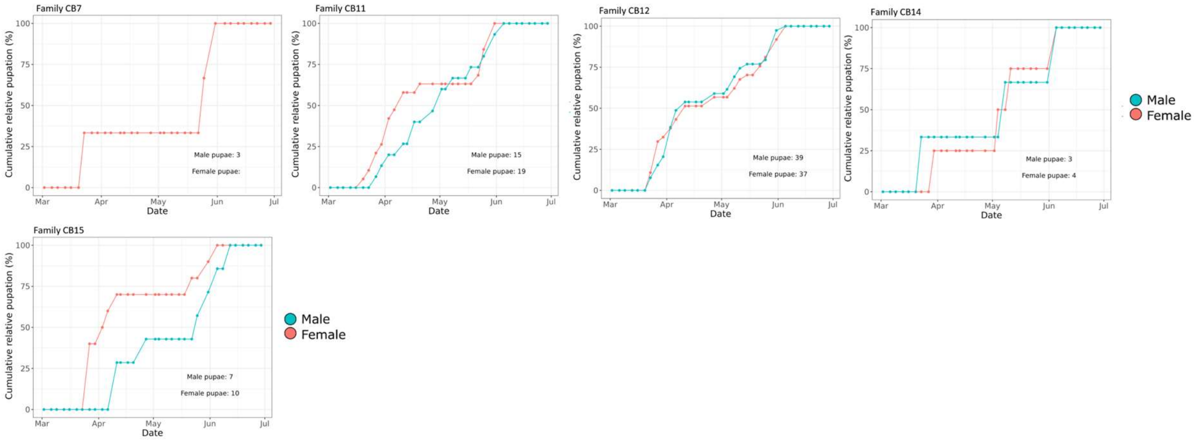

Figure S19: Pupation curve of family CB. Males are shown in turquoise and females in red. The plot indicates the number of individuals that have pupated.

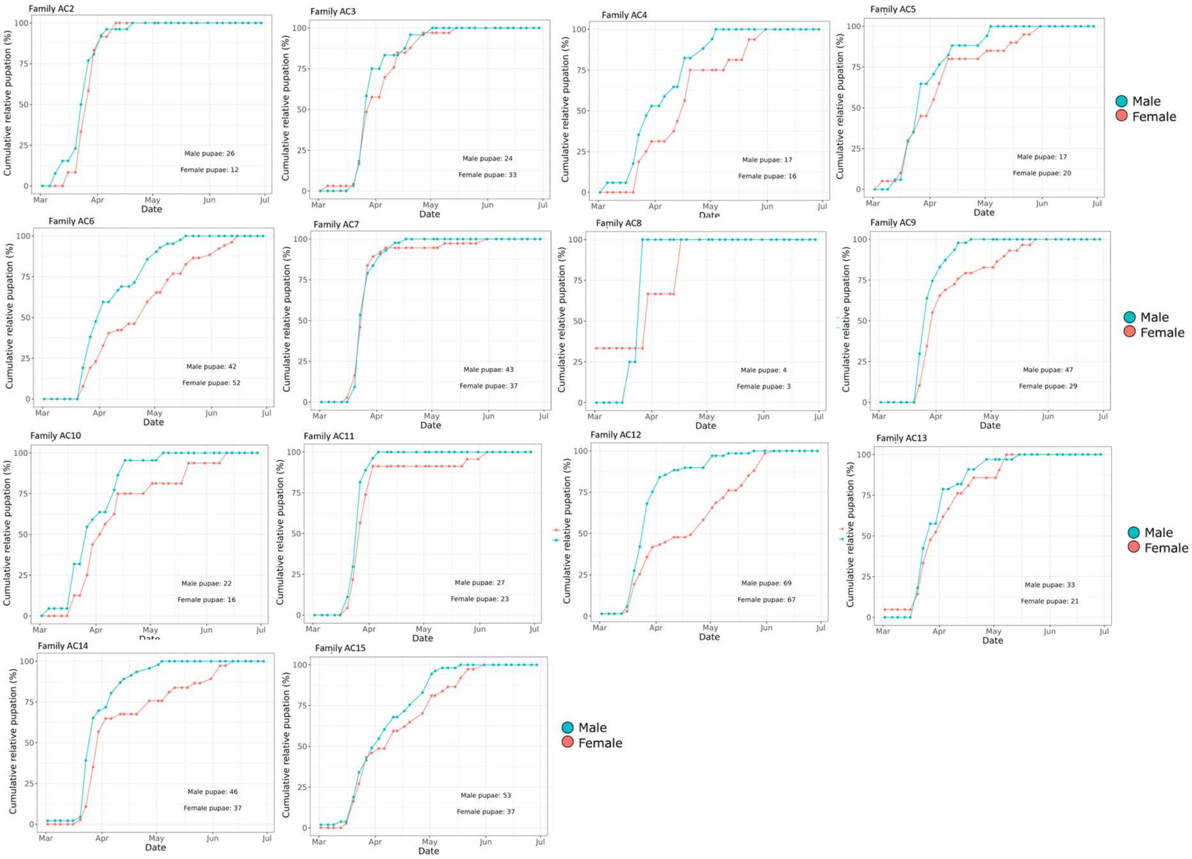

Figure S20: Pupation curve of family AC. Males are shown in turquoise and females in pink. The plot indicates the number of individuals that have pupated..

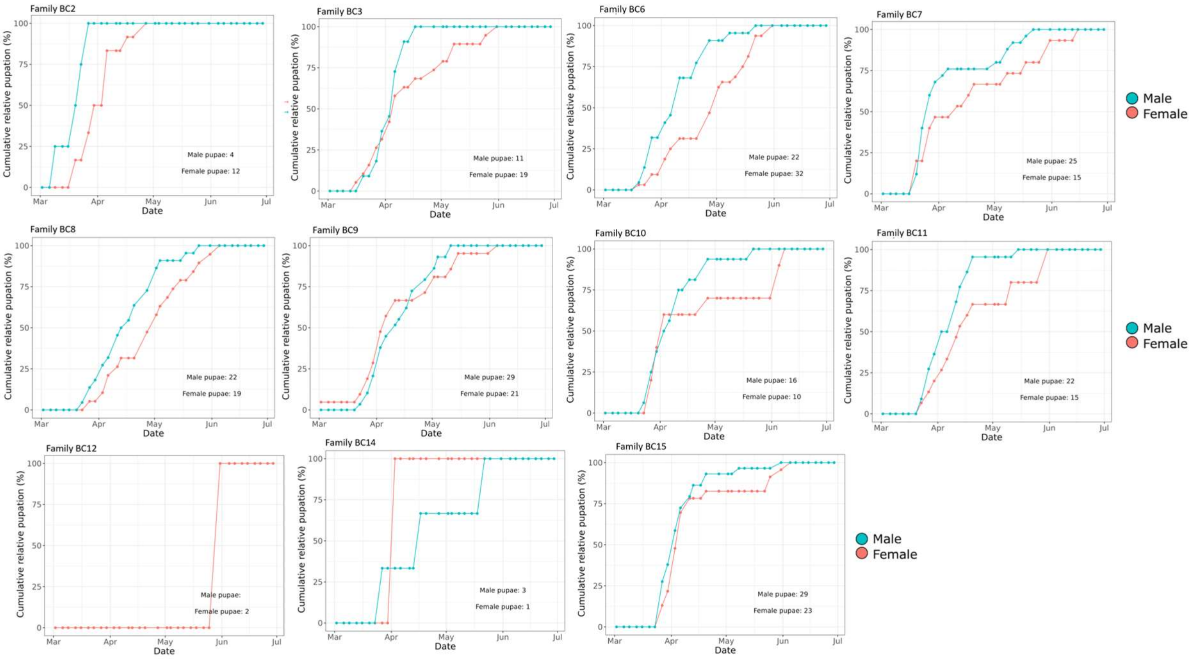

Figure S21: Pupation curve of family BC. Males are shown in turquoise and females in pink. The plot indicates the number of individuals that have pupated.

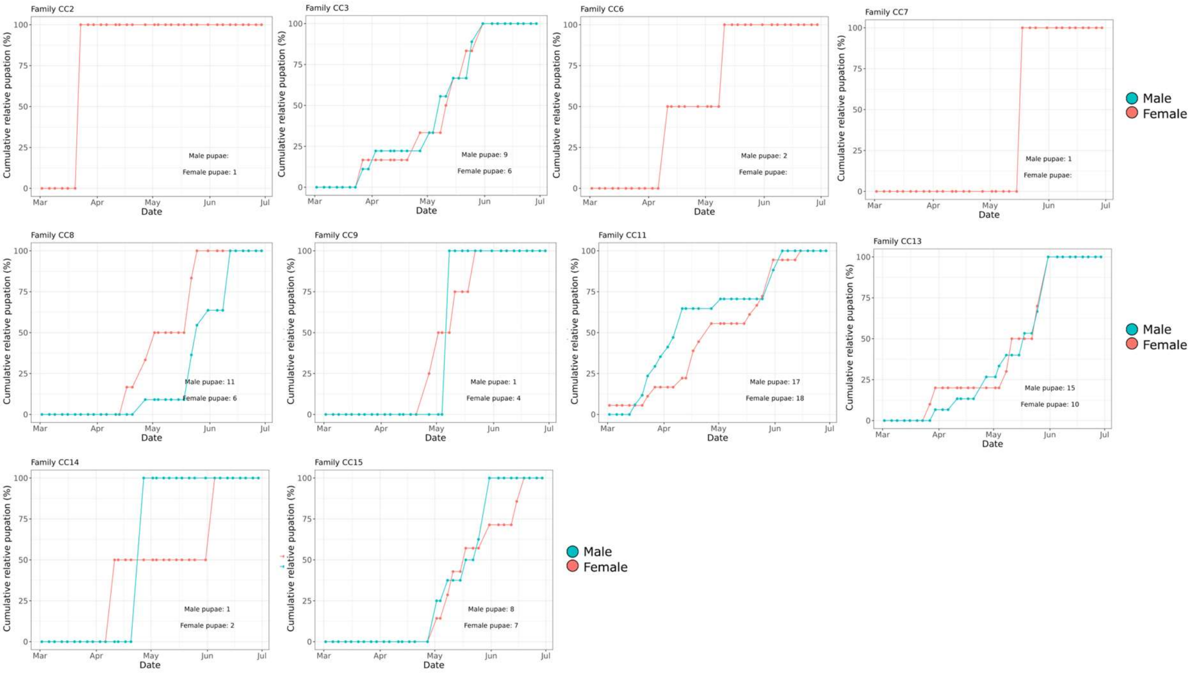

Figure S22: Pupation curve of family CC. Males are shown in turquoise and females in red. The plot indicates the number of individuals that have pupated.

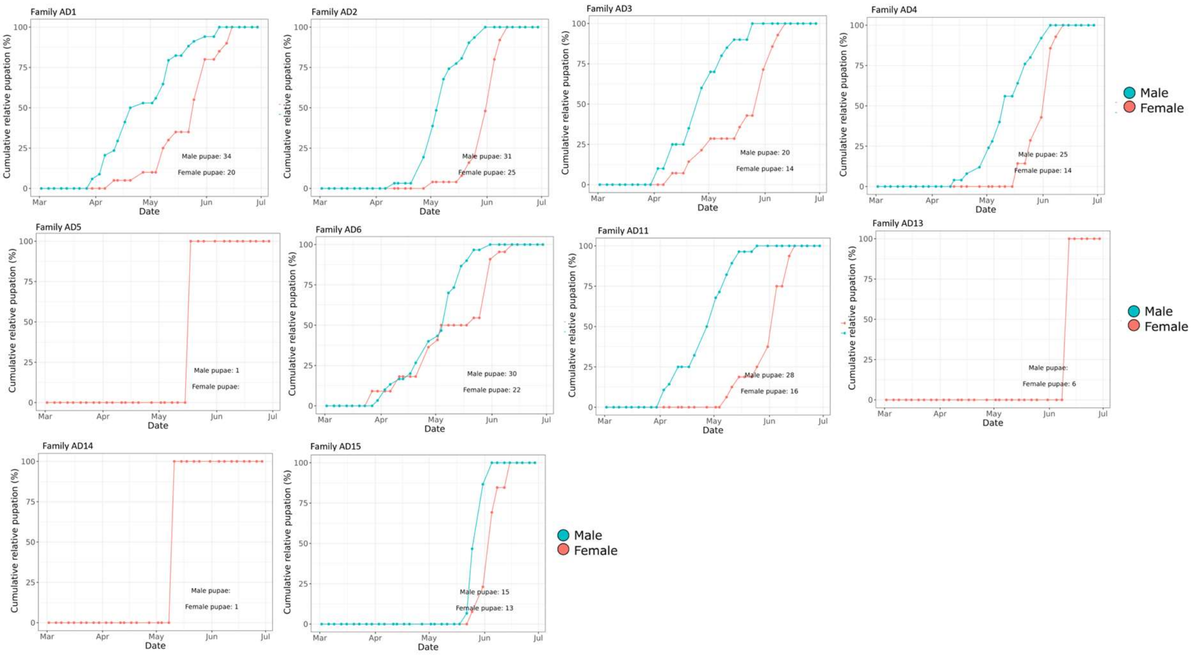

Figure S23: Pupation curve of family AD. Males are shown in turquoise and females in pink. The plot indicates the number of individuals that have pupated.

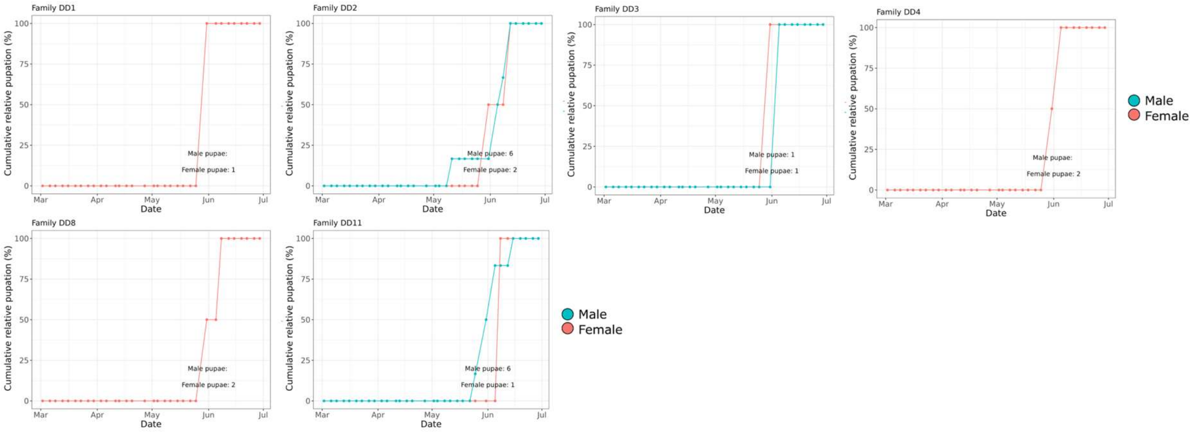

Figure S24: Pupation curve of the DD family. Males are given in turquoise while females are given in red. Number of pupated individuals is given in the plot.

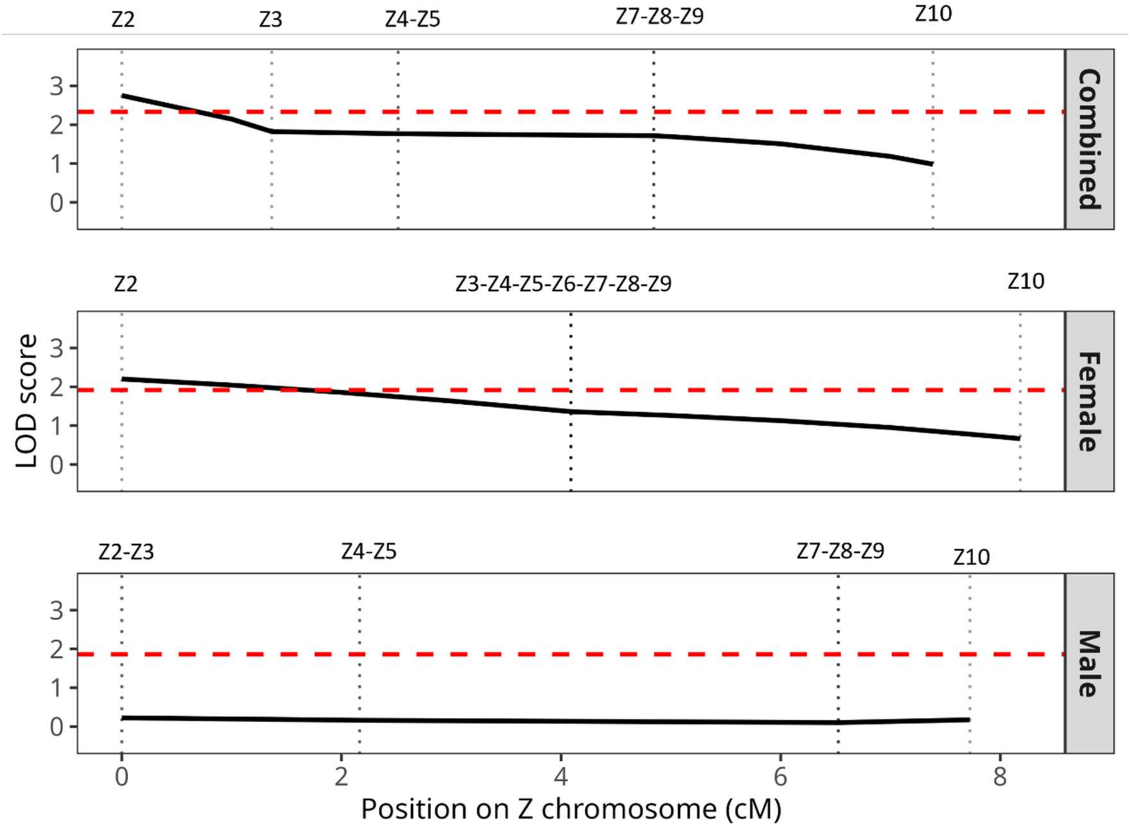

Figure S25: LOD (Logarithm of the Odds) score of the markers Z2 to Z10 on the Z chromosome of offspring of family AC15, with males and females combined (upper panel) and females and males separated (two lower panels). The red line indicates the 0.01 significance level, tested by 1000 permutation tests. Markers which do not segregate in the crosses are connected through a dash (-).

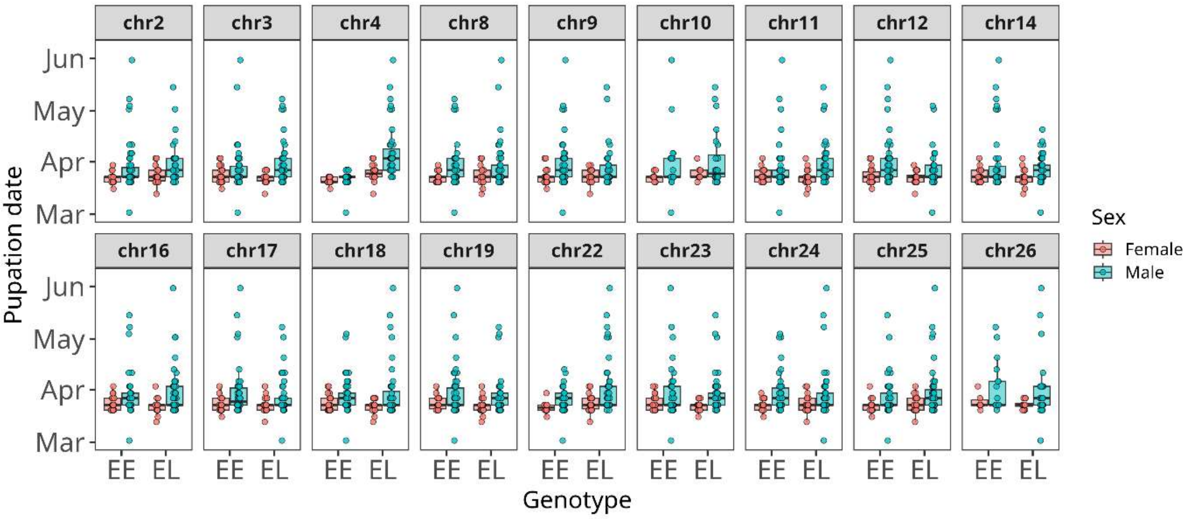

Figure S26: Boxplot of autosomal genotype contribution to the phenotype (pupation after diapause). Two genotypes were possible (EE = homozygous ES allele, EL = heterozygous of the ES and the LS allele). Each dot represents a single individual of family CA11 and CA14. Females are shown in red, males are shown in turquoise.

```
C.pomonella-timeless         MEWVLSSPQIHSIFSNLGFMHADGYHVNDNCNAALETILNNILTEDKYLRTYRRSISCGQ
C.amplana-timeless           MEWVLRSPQIHSIFSNLGFMHTDGYHVNDNCNAALETILHNIITEDKYLRTYRRSISFGQ
C.fagiglandana-timeless      MEWVLKSPQIHSIFSNLGFMHADGYHVNDNCNAALETILHNIITEDKYLRTYRRSISFGQ
C.splendana-timeless         MEWVLRSPQIHSIFSNLGFMHADGYHVNDNCNAALETILHNIITEDKYLRTYRRSISFGQ
C.strobilella-timeless       MEWVLRSPKIHSIFSNLGFMHADGYHINDNCNAALETILHNIITEDKYLRTYRRSISFGQ

C.pomonella-paratim          MEWVLRSSQFYSTFSNLGFMHAGGYHVNDNCNAALETILYNIITEDKYLRTYRRNISFGQ
C.amplana-paratim            MEWVVKNPQFHSLFSNLGFKHAGGYHVNDNCNAALETILHNIITEDKYLRTYRRNINIGQ
C.fagiglandana-paratim       MEWVLKSPQVHSVFSNLGFMHAGAYHINDNCNAALETILHNILTEDKYLRTYRRSINFGR
C.splendana-paratim          MEWVLKSTQIHSVFSNLGFMHAGGYHVNDNCNAALETILHNILTEDKYLRTYRRSINFGR
C.strobilella-paratim        MEWVLRSPQIHSIFSNLGFMHAGGYHVNDNCNADLETILHNILTEDKYLRTYRRSISFGQ
                             ****: ..:.:* ****** *:..**:****** ***** **:***********.*. *.

C.pomonella-timeless         NIKKDLIPLLIHAKEEKTIELLVRILVNLSIPIECLLSVEVTSQSDFGLHTVFEINQLLT
C.amplana-timeless           NIKKDLIPLLIHAKEDKTIELLVRILVNLSIPIECLLSVEVTSQSDFGLHIVFEINQLLT
C.fagiglandana-timeless      NIKKDLIPLLIHAKEDKTIELLVRILVNLSIPIECLLSVEVTSQSDFGLHIVFEINQLLT
C.splendana-timeless         NIKKDLIPLLIHAKEDKTIELLVRILVNLSIPIECLLSVEVTSQSDFGLHIVFEINQLLT
C.strobilella-timeless       NIKKDLIPLLIHAKEDKTIELLVRILVNLSIPIECLLSVEVTSQSDFGLHIVFEINQLLT

C.pomonella-paratim          NIKKDSIPLLIHAKEEKTIELLVRILVNLSIPIECLLSVEVTSQSDIGSHIVFEINQLLT
C.amplana-paratim            NIKKDLIPLLIHAKEDTTIELLVRILVNLSIPIECLLSVEVTSQSGFGLHMIFELNQLLT
C.fagiglandana-paratim       FIKKALIPLLIHAKEDKTIELLVRILVNLSIPIECLLSVEITSQSDFGLHIVFELNQLLT
C.splendana-paratim          FIKNAIIPLLIHAKEDKTIELLVRILVNLSIPIECLLSVEITSQSDFGLHIVFELNQLLT
C.strobilella-paratim        NIKKDLIPLLIHAKEDKTIELLVRILVNLSIPIECLLSVEVTSQSDFGLHIVFEINQLLT
                              **:  *********:.***********************:****.:* * :**:*****

C.pomonella-timeless         ATKVAFTGPQATKVVVDFLKKNVYPDQPKVSPAQCTNISNSLLLLRNILHIPEDVKSPIS
C.amplana-timeless           ATKAAFTGPRATKVVVDFLKKNVDPGQPEVSPEQCTNISNSLLLLRNILHIPEDVKSPIS
C.fagiglandana-timeless      ATKAAFTGPRATKVVVDFLKKNVDPGQAIVSPEQCTNISNSLLLLRNILHIPEDFKSPIP
C.splendana-timeless         ATKAAFTGPRATKVVVDFLKKNVDPGQAVVSPEQCTNISNSLLLLRNILHIPEDVKSPIS
C.strobilella-timeless       ATKAAFTGPRATKVVVDFLKKNVDPGQLKVSPEQCTNISNSLLLLRNILHIPEDVKSHIS

C.pomonella-paratim          AAKVAFTGPQATKVVVDFLKKNVDPDQPKVSPEQCTNINDGLLLLRNILHIPEDVKSPIS
C.amplana-paratim            AAKTAFTGPKTTKVVVDFLKKNVDPDQPNVSLEQCTNISNSLLLFRNILHIPEEGESPIS
C.fagiglandana-paratim       AAKAAFTGPQATKVVVDFLKKNVDPDQPKVSLERCTNISNSLLLLRNILHIPEDVQSPFS
C.splendana-paratim          AAKAAFTGPQATKVVVDFLKKNVGPDQQKVSLERCTNISNSLLLLRNILHIPEDFESPIS
C.strobilella-paratim        AAKAAFTGPRATKVVVDFLKKNVDPNQPRVSLEQCDNISNILLLLRNILHIPDNVESLIS
                             *:*.*****.:************ *.*  **  .* **.: ***:*******:: :* :.
```

```
C.pomonella-timeless         G-NNGSGHAVQNQILWNMFSQSVDKVLIKLMIIPEATNWGVTMVQLIALMYKDQHVITLH
C.amplana-timeless           G-NNGSGHAVQNQILWNMFSQSVEKVLIKLMIIPEATNWGVTMVQLIALMYKDQHVVTLH
C.fagiglandana-timeless      G-NNGSGHAVQNQILWNMFSQSVEKVLIKLMIIPEATNWGVTMVQLIALMYKDQHVVTLH
C.splendana-timeless         G-NNGPGHAVQNQILWNMFSQSVEKVLIKLMIIPEATNWGVTMVQLIALMYKDQHVVTLH
C.strobilella-timeless       G-NNESGHAVQNQILWNMFSQSVEKVLIKLMIIPEATNWGVTMVQLIALMYKDQHVVTLH

C.pomonella-paratim          G-NNGSDHAVQNQILWNIFSQGVDKVLIKLMIIPEATNWGVTMVQLVALMYKDQRVVTLH
C.amplana-paratim            G-NHGSGHAVQNQILWNMFGQNVDKVLIKLMIIPEATNWGATMVQLVALMYKDQRVVTLH
C.fagiglandana-paratim       G-NNGSGHAVQNQILWNMFSQNVDKVLIKLMIIPESTNWGVTMVQLVALMYKDQRVVTLH
C.splendana-paratim          G-NNGSGHAVQNQILWNMFSQNVDKVLIKLMIIPEVTNWGVTMVQLVALMYKNQRVVTLH
C.strobilella-paratim        GKNNGSGHAVQNQILWNMFSQSVDKVLIKLMIIPEATNWGVTMVQIVALMYKDQRVVKLH
                             * *: ..**********:*.*.*:*********** ****.****::*****:*.*:.**

C.pomonella-timeless         KLLNMWLESCNSESSEDNESNTSPPDRGSEDSSPMMTSDPTSDSSDTGGSGKS-------
C.amplana-timeless           KLLNMWLESCNSESSEDNESNTSPPDRGSEDSSPMLTSDPTSDSSDTGGSGKS-------
C.fagiglandana-timeless      KLLNMWLESCNSESSEDNESNTSPPDRGSEDSSPMLTSDPTSDSSDTGGSGKS-------
C.splendana-timeless         KLLNMWLESCNSESSEDNESNTSPPDRGSEDSSPMLTSDPTSDSSDTGGSGKS-------
C.strobilella-timeless       KLLNMWLESCNSESSEDNESNTSPPDRGSEDSSPMLTSDPTSDSSDTGGSRKS-------

C.pomonella-paratim          KLLNMWLESCNSESSEDNESNTFPPDKGSADSSLMLTSDPTSDSSDLIGTKKS-------
C.amplana-paratim            KLLNTWLESCHSESSEDNESNTSPWDKGSEDSSPMLTSDPTSDSLDPVLT----------
C.fagiglandana-paratim       KLLNMWLESCNSESSEDNESNTSPLERGSEDSSLMLTSDPTSDSSDPVGSAKS-------
C.splendana-paratim          KLLNMWLESCNSESSEDNESNTSPLDRGSEDSSPMLTSD----SSDPVGFEKS-------
C.strobilella-paratim        KLLNMWLESCNSESSEDNESNTSPLDRGSEDSSPMLTSDSSDPVCDCHLSLYCFGHWFRN
                             **** *****:*********** * :.** *** *:***      *

C.pomonella-timeless         ---NDEPNSETNVWGTSENNTMKDENQQFQPPLPDENDIHMRDQ---DAST--GDENMKS
C.amplana-timeless           ---NDEPNSETNGWGTSENITMKDENQQFLPLLPDESDIHMRDQ---DAST--GDENMKS
C.fagiglandana-timeless      ---NDEPNSETNGWGTSENITMKDDNQEFLSPLPDENDIHMRDQ---DQDTFVGDENMKS
C.splendana-timeless         ---NDEPNSETNGWGTSENITMKDENQQFLPPLPVENDIHMRDQ---DAST--SDENMKS
C.strobilella-timeless       ---NDEPNSDTNGWATSENITMKDENQQFLLPLPDENDIDMRDQ---DAST--GDKNMKS

C.pomonella-paratim          ---NDEPNSETNGWGTSENNTMKDVNQQFQPPLPDDNDIHMRDQ---GAST--GDENMKF
C.amplana-paratim            ---MNQIRRPMDGECPETMNTMKYYNQQFQPPLPDENDIHMRDQ---DAST--GDENMKS
C.fagiglandana-paratim       ---NDEPNSETNGWGMSENNTVKDENQQF----PDENDIHMRDL---DASI--SDENMKS
C.splendana-paratim          ---NDGPNSETNGWGISENNTMKDQNQQFQHPLPNDNDIHMRDQDIRDAST--GDENMKS
C.strobilella-paratim        NILNDEPNSETNGWGMSENNTIKDVNQQFQPPLPDENDIHMRDQ---HAST--GDGNMKS
                                 :  .   :    .   *:*  **:*    * :.** ***      .   .* ***
```

```
C.pomonella-timeless         DNDNEEKVVFEDLPTEPSN-QQPSKTEKKGKGMISENSDCGYGTQIENQESISTSSNDDE
C.amplana-timeless           --DNEEKLMSEDLPTETSNSQQPAKAEKKGKGIISENSDCGYGTQIENQESISTSSNDDE
C.fagiglandana-timeless      --DNEEKVMSEDLPTETSNNQQPAKAEKKGKGIISENSDCGYATQIENQESISTSSNDDE
C.splendana-timeless         --DSEEKAMSEDLPTETSNNQQPAKAEKKGKGIISENSDCGYATQIENQESISTSSNDDE
C.strobilella-timeless       --DNEEKVMSEDLATETSNNQQPVKAEKKGKGIISENSDCGYGTQIENQESISTSSNDDE

C.pomonella-paratim          DTDSEEKVMSVDLLIETSNNQQPAKAEKKWNGLIFE---------LKNQGSISTSSNDDE
C.amplana-paratim            --DNEEKVMSEYAPTETSNDQQSAKAEMKRKGTLYE---------IENQETISTSSNDDE
C.fagiglandana-paratim       --VNEEKVVSEYAPAETSNNQQPTKAEKKGKGKLPE---------IENQGSISTSSNDDE
C.splendana-paratim          --VNEEKVVSEYAPAETSNNQQPTKAEKKGKGKLHE---------IENQGSISTSSNDDE
C.strobilella-paratim        --DNKEKGMSEDLPTETNNNQQPAKAKKNGKGKLSE---------IKNQESFSTSSNDDE
                                .:** :      *..* **. *:: : :* : *         ::** ::********

C.pomonella-timeless         M--PLKKRVHQKPHNPKQRVNTKARTGV-----TLQERRRKKISKRGKANITNVQGLTHQ
C.amplana-timeless           I--PFKKPVHQKPHNPKQRVNTKARTGI-----TLQERKRKKITKRGKANIINVQGLTHQ
C.fagiglandana-timeless      I--PFKKPVHQKPHNPKQRVNTKARTAV-----TLQERKRKKITKRGKANIINVQGLTHQ
C.splendana-timeless         I--PFKKPVHQKPHNPKQRVNTKARTGV-----TLQERKRKKITKRGKANIINVQGLTHQ
C.strobilella-timeless       I--PFKKPVHQKPHNPKQRVNTKARTGV-----TLQERKRKKITKRGKANIINVQGLTHQ

C.pomonella-paratim          I--SLIKPVHRKPHNPKQRVNTKARIGV-----TLQERKHKKITKRGKANIINVQGLTRQ
C.amplana-paratim            I--PFKKPVHQKPHHPKQRVNTKARTSI---ITTLEERKRKKINKRSKANIINIQELNHE
C.fagiglandana-paratim       I--TLKKPVHQKPHNPKQRVNTKARTSNSSNVTTLEERKRKKITKRIKANIINIQGLTHK
C.splendana-paratim          I--SLKKPVHQKPHNPKQRVNTKARTSN---VTTLEERKRKKITKRSKANIINVQGLTHK
C.strobilella-paratim        ILLCFNKPVHQKPHNPKQRVNTKARTGD-----TLQERKRKKINKRGKANIINVQGLTNK
                             :   : * **.***:********** .      **:**..***.** **** *:* *..:

C.pomonella-timeless         TPTDDDISYVLKEFTVDFLLKGYNSLVQTLHSQILTNVLLEIDTSHFFWLVTYFLKFATQ
C.amplana-timeless           TPTDDDISYVLKEFTVDFLLKGYNSLVQTLHSQILTNVLLEIDTSHFFWLVTYFLKFATQ
C.fagiglandana-timeless      TPTDDDISNVLKEFTVDFLLKGYNSLVQTLHSQILTNVLLEIDTSHFFWLVTYFLKFATQ
C.splendana-timeless         TPTDDDISNVIKEFTVDFLLKGYNSLVQTLHSQILTNVLLEIDTSHFFWLVTYFLKFATQ
C.strobilella-timeless       TPTDDDISNVLKEFTVDFLLKGYNSLVQTLHSQILTNVLLEIDTSHFFWLVTYFLKFATQ

C.pomonella-paratim          APTDDDISYVLKEFTVDFLLKGYKSLVQTLHGQILTNVLLEIDTSHFFWLLTYFLKFATQ
C.amplana-paratim            SPTDDDLSYVFKEFTVDFLLKGYNSLVHTLYSQILTNVMLEIDTSHFFWLLTYFLKFATQ
C.fagiglandana-paratim       APTDDDLSYVLKEFTVDFLLKGYNSLVQTLHSQILTNVLLEIDTSHFFWLVTYFLKFAIQ
C.splendana-paratim          APTDDDLSYVLKEFTVDFLLKGYNSLVQTLHSQILTNVLLEIETSHFFWLVTYFLKFAIQ
C.strobilella-paratim        VPTDDDICYVLKEFTVDFLLKGYNSLVQTLHSQILTNLLLEIDTSHFFWLVTYFLKFAIQ
                              *****:. *:************:***:**:.*****::***:*******:******* *
```

```
C.pomonella-timeless         IELDIEQISGVISFDIVSYLTAEGVNLCEQFELAVKLDRNNLKPSSRRLHLVVTAIREFV
C.amplana-timeless           IELDLKQISGVISFDIVSYLTAEGVNLCEQFELAVKLDRNNLKPSSRRLHLVVTAIREFV
C.fagiglandana-timeless      IELDLKQISGVISFDIVSYLTAEGVNLCEQFELAVKLDRNNLKPSSRRLHLVVTAIREFV
C.splendana-timeless         IELDLKQISGVLSFDIVSYLTAEGVNLCEQFELAVKLDRNNLKPSSRRLHLVVTAIREFV
C.strobilella-timeless       IELDLKHISGVISFDIVSYLTAEGVNLCEQFELAVKLDRNNLKPSSRRLHLVVTAIREFI

C.pomonella-paratim          IEVDLVEISDVLSFDIVSYLTAEGVNLCEQFELAVKLDRNNLKIISRPLHLVVTAIREFV
C.amplana-paratim            IELDLQYISGVISFDIVSYLTAEGVNLCEQFELAVKLDRNNWTSSSRRLHLVVTAIREFV
C.fagiglandana-paratim       IEVDLEAISGVLSFDIVSYLTAEGVNLCEQFELDVKLDRNDLKLSSRRLHLVVTAIRELV
C.splendana-paratim          IEVDLEAISGVLSFDIVSYLTAEGVNLCEQFELDVKLDRNDLKLSSRRLHLVVTAIRELV
C.strobilella-paratim        IEVDIEDISGILSFDIISYLTAEGVNLCEQFELDVKLDRNDLTLSSRRLHLVVTAIREFV
                             **:*:  **.::****:**************** ******: .  ** **********::

C.pomonella-timeless         QAIEVYQKIPHICAADKDALIKLQNKMCETNELRSLLVLLLRHYNPKYHSKQYLQDLVVT
C.amplana-timeless           QAIEVYKKCPHICTVDKDALITLQNKMCETDELRSLLVLLLRHYNPKYHSKQYLQDLVVT
C.fagiglandana-timeless      QAIEVYKKIPHICTVDKDALITLQNKMCETDELRLLLVLLLRHYNPKYHSKQYLQDLVVT
C.splendana-timeless         QAIEVYKNFPHICTVDKDALITLQNKMCETDELRLLLVLLLRHYNPKYHSKQYLQDLVVT
C.strobilella-timeless       QAIEVYKKFPHINTVDKDALITLQNKMCETDELRSLLVLLLRHYNPKYHSKQYLQDLVVT

C.pomonella-paratim          KAIEAYKKFPHICTGDKDGLIKLQNKMCETDELRSLLVLLLRHYNPKYHSKQYLQDLAVT
C.amplana-paratim            QTIEVYKKFPHICTVQKDALISLQNKMCEADELRSLLVLLLRHYNPKYHSKQYLKDLVIT
C.fagiglandana-paratim       QAIEMYKKFPHISASDKDTLITLQNKMCETDELRSLLVLLLRHYNPKYNSKQYLQDLVVT
C.splendana-paratim          QAIEMYKKFPHISTGDKDALITLQNKMCETDELRSLLLLLLRHNNPKYNSKQYLQDLVVT
C.strobilella-paratim        QAIEMYKKFPHVSTVDKDALITLQNKMCETDELRSLLVLLLRHYNPKYNSKQYLQDLVVA
                             ::** *:: **: : :** **.*******::*** **:***** ****:*****:**.::

C.pomonella-timeless         NHILLTFLDNAIRNPSYLGSTDIVEHIKQFATPEIMYQYGLLLEDYAVNGAFINDCVFTI
C.amplana-timeless           NHILLTFLDSAMRNPNYTGSTDIAEHIRQFATPEIMYQYGLLLEEYAVNGEFVNDCVFTI
C.fagiglandana-timeless      NHILLTFLDSAMRNPNYTGSTDIVEHIKQFAAPEIMYQYGLLLEDYAVNGEYVNDCVFTI
C.splendana-timeless         NHILLTFLDSAMRNPNYTGSTDIVEHIKQFAAPEIMYQYGLLLEDYAVNGEFVNDCVFTI
C.strobilella-timeless       NHILLTFLDSAMRNPNYTGSTDIVEHIKQFATPEIMYQYGLLLEDYAVNGEFVNDCVFTM

C.pomonella-paratim          NHILLTFLDSAIKNPDYTGSTNIVEHIKQFATPEIMYQYGLLLEDYAVNGEFINDCVFTI
C.amplana-paratim            NHILLTFLDSAMKNPNYTGSTDIVEHIKQFAAPEIICQYGLLLEEYAVNGEFVNDCVFTI
C.fagiglandana-paratim       NHIVLTFLDSAMKNPNYTGSTDIVEHIKQFAAPEIMYQYGLLLEDYAVNGEYVNDCVFTI
C.splendana-paratim          NHILLTFLDGAMKNPNYTGSTDIVEHIRQFAAPEIMYQYALLLEDYAVNGEYVNDCVFTI
C.strobilella-paratim        NHILLTFLDSAMRNENYTGSTDIVEHIKQFATPEIMYQYGLLLEDYAVNGEFVNDCVFTI
                             ***:*****.*:.* .* ***:*.***.***:***: **.****:***** ::******:
```

```
C.pomonella-timeless         MHHVGGELDSLISLYQPKILKTFTSIWKSEFEICDDWSDLIEYVINTFIKKPHALLTIDN
C.amplana-timeless           MHHVGGELDSLISLYQPKILKTFTSIWRSEFEICDDWSDLIEYVINTFIKKPHALLTTDN
C.fagiglandana-timeless      MHHVGGELDSLISLYQPKILKTFTSIWRSEFEICDDWSDLIEYVINTFIKKPHALLTTDN
C.splendana-timeless         MHHVGGELDSLISLYQPKILKTFTSIWRSEFEICDDWSDLIEYVINTFIKKPQALLTIDN
C.strobilella-timeless       MHHVGGDLDSLISLYQPKILKTFTSIWRSEFEICDDWSDLIEYVINTFIKKPHALLTIDN

C.pomonella-paratim          MHHVGGDLDSLSSLYQPRILKTFTDIWKSEFEVCDDWSDLIQYVINTFTKKPHALSTIDN
C.amplana-paratim            MHHVAGELDSLTSLYQPKILKTFTYIWKSEFEVCDDWSDLIQYVINTFTRKHEVLLTDSI
C.fagiglandana-paratim       MHHVVGEGDCLTSLYLPKILKTFTSIWKSEFEVCDDWSDLIQYVINTFTN--NSLSTIVN
C.splendana-paratim          MHHVGGELDCLTSLYLPKILKTFTSICQSEFEVCDDWSDLIQYVINTFTR--NSLSTIVN
C.strobilella-paratim        MHHVGGELDSLNTLYQPKILKTFTSIWKSEFEVCDDWSDLIQYVISTFTKKPHALSTIAN
                             **** *: *.* :** *.****** * .****:********:***.** .    * *

C.pomonella-timeless         ---FRMDTQIFDDKKVLTEHQAVVASAKKDLQPAAEAGRKKSVHSSASQSSKKRWTEDEL
C.amplana-timeless           ---FRMDTQIFDDKKVVTEQQAVVASAKKDPQPAAEGGENNSVHSSASHSSKERWTEDEL
C.fagiglandana-timeless      ---FRMDTQIFDEKKVVTELQAVVTSAKKDPQPAAEGGKKKSAHSSASQSSKERWTEEEL
C.splendana-timeless         ---FRMDTQIFDEKKVVTEHQAVVASAKKDPQPAAEGGKKKSVHSSASQSSTERWTEEEL
C.strobilella-timeless       ---FRMDTQIFDDKKVVTEHQEVVASAKKDPQPAAEGGKIKSVHGSASHSSKERWTEDEL

C.pomonella-paratim          ---FRMDT-------------------KKNLQPAAKGGKKKSVRSSASRSSKARWTEDEL
C.amplana-paratim            RHCFRMDTQIFNDKQVLTEYQADVASAKKDFQHAAEGRKKKSVHSSASRSSKERWTKDEL
C.fagiglandana-paratim       ---FRMDT-------------------KKDPQPAAKGGKKRSLHSSASQSSKTRWSEHEQ
C.splendana-paratim          ---FRMDT-------------------KKDPQPAAKGGKKRSLHSSASQSTKTRWSEHEQ
C.strobilella-paratim        ---FRIDT-------------------KKDLESVAKGGKKKSVHSSAGHSSNSRWTEHEL
                                **:**                   **: : .*:.   .* ..**..*:. **:: *

C.pomonella-timeless         STLNWNYLQCNT-HPDVIGEMLRRLKEDGTVKSRDSVIRELYKQNIINKEEYEKLSKFEV
C.amplana-timeless           SSLNWNYLQCNT-HPDVIGEIIRCFKENSTVKSRDSVIRELYKQNIINKEEYEKLSKSEV
C.fagiglandana-timeless      TSLNWNYLQCKT-HPDVIGEIIRCLKEDSTVKSKDSVIRELYKQNIINKEEYEKLSKSEV
C.splendana-timeless         STLNWNYLQCKT-HPDVIGEILRCLKEDSTVKSKDSVIRELYKQNIINKEEYEKLSKSEV
C.strobilella-timeless       SSLNWNYLQCNT-HPDVIGEILRCLKENSTVKSRDSVIRELYKQNIINKQEYEKLSKSEL

C.pomonella-paratim          LALNWSYLQCNA-HADVIGEILRCLKQRGTVKSSDSVIRELYKQNIINKEKYEKLSKSEV
C.amplana-paratim            STLTWNYLKGNNTHPDTIGKILRCLKEYGTVKSRYSVIRELYKQNVINKEEYEKLSKCEV
C.fagiglandana-paratim       SDLNWYYLQCNT-HPDVIGEILRCLKERGTVKSRYSVIRELYKRNIINKEEYEKLSKSEV
C.splendana-paratim          SALNWYYLQCNN-HPDVIGKILRCLKEHGTVKSRYSVIRELYKRNIINKEEYEKLSKSEV
C.strobilella-paratim        SALNWNYLQCNT-HPDVIGEILRCLKEHGTVKSKYSVIRELFMRNIINKQEYEKLSKSEV
                               *.* **: :  *.*.**:::* :*: .****  ******: .*:***::****** *:
```

```
C.pomonella-timeless         KTDKGVKINKEMRDVEIGKLCEQLRQDGKTKCFDWVQQVLLETCYAKLQIEKRYRSECSR
C.amplana-timeless           NTEKGAKMNKEMRDVEIGKLCEQLRKDGKTKCLDWVQQVLLETCYAKLQIEK---SECGT
C.fagiglandana-timeless      KTDKGGKMNKEMRDVEIGKLCEQLRQDGKTKCFDWVQQVLLETCYAKLQIEKRYRSECGS
C.splendana-timeless         NTD---KMNKEMRDVEIGKLCEQLRQDGKTKCFDWVQQVLLETCYAKLQIQKRYCSECGT
C.strobilella-timeless       KTDKGAKMNKEMRDVEIGKLCEHLRQDGKTKCFDWVQQVLYETCYAKLQIEKRYRRKYGT

C.pomonella-paratim          KSD---KMNKEIRNVEIGNLCEQLRQDGKTKCIDWVQKVLLETCYAKLQIEKWYRSECGT
C.amplana-paratim            NAD-TAKMKKEMRDVEIGKFCEQLRQNGKTKYLDWVQQVLLETCYVKLQIEKRYRSECGP
C.fagiglandana-paratim       KADRGAKMNKEMRYVEIGKLCEQLRQDGKTKCLDWVQQVLLETCYAKLQIEKKYRSECGT
C.splendana-paratim          KADRGAKMNKEIRYVEIGKLCEQLRQDGKTKCLDWVQQVLLETCYAKLQIEKKYRSECGT
C.strobilella-paratim        KADKGAKMNNEIRGVNIGKLCEQLRQDGKTKCLDWVQQVLLETCYAKLQIEKRYRRECGT
                             :::   *:::*:* *:**::**:**::**** :****:** ****.****:*    : .

C.pomonella-timeless         TA---DQTGIHQFKLFNQG--FNSPVMSPVSYHALLLNQSVPLVPWNCEQAAMCKDLKFL
C.amplana-timeless           TA----DPGIHQFKLFNQGCLINSPVMSPVSYHALLLNQSVPLVPWNCEQAAMCKDLKFL
C.fagiglandana-timeless      TA---GQAGIHQFKLFNQG--FNSPVMSPVSYHALLLNQSVPLVPWNCEQAAMCKDLKFL
C.splendana-timeless         TA---GQTGIHQFKLFNQG--FNSPVMSPVSYHALLLNQSVPLVPWNCEQAAMCKDLKFL
C.strobilella-timeless       TA---GQTGIHQFKLFNQG--FNSPVMSPVSYHALLLNESVPLVPWNCEQAAMCKDLKFL

C.pomonella-paratim          TA---DQTGIHQFKLFKQG--FNPPVMSPVSYHALLLNQSVPLVPWNCEQAAMCKDLKFL
C.amplana-paratim            TAARAGQTGTRQFKLFNQG--NISPVMSPVSYHALLLNQCVPLVPWNCEQAAMCKDLKFL
C.fagiglandana-paratim       TA---GHTGIHQFKLFNQG--YNSPVMSPVSYHALLLNQSVPLVPWNRGQASMCKDLKFL
C.splendana-paratim          TA---GHTGIDQFKLFNQG--YNSPVMSPVSYHALLLNQSVPLVPWNCEKATMCKDLKFL
C.strobilella-paratim        TA---GQTGIHYFKLFNQGQGFNSPVMSPVSYHALLLNQSMPLVPWTCEQAAICRDLKFL
                             **     .*   ****:**    .**************:.:*****.  :*::*.*****

C.pomonella-timeless         QLLHKLGFQMPVDTGKVFIRIPHVWSAGVLYEVAGRVAVIDTTKLKFSVTDITSSGSKNA
C.amplana-timeless           QLLHKLGFQMPVDTGKVFIRIPHVWSADVLYEVAGRVAVIDTTKLKFSINEVTSSGCKNA
C.fagiglandana-timeless      QLLHKLGFQMPVDTGKVFIRIPHVWSAEVLYEVAGRVAVIDTTKLKFSVSEVTSSGSKNA
C.splendana-timeless         QLLHKLGFQMPVDTGKVFIRIPHVWSADVLYEVAGRVAVIDTTKLKFSVNEITSSGSKNA
C.strobilella-timeless       QLLHKLGFQMPVDTGKVFIRIPHVWSADVLYEVAGRVAVIDTRKLKFSINEITSSGSKNA

C.pomonella-paratim          QLLHKLGFQMPVDAGKVFIRIPQVWSAEVLYEVAGRVAVIDTTKLKFSIADITNSGSKSA
C.amplana-paratim            QLLHKLGFQMPVDTGKVFIRIPHVWSADVLYEVAGKVAVIDTTKLKFSITDITSSGSKNA
C.fagiglandana-paratim       QLLHKLGFQMPVDTGKVFIRIPHVWSADILYEVAGKVAVIDATKLKFSITDITSSGSKNA
C.splendana-paratim          QLLHKLGFQMPVDTGKVFIRIPHVWTADILYEIAGKVAVIDATKLKFSITDITSSGSKNA
C.strobilella-paratim        QLLHKLGFQMPVDTGKVFIRIPHVWTADVLYEVAGKIAVIDTTKLKFSINDITSSGSKNA
                             *************:********:**:* :***:**.:****: *****: ::*.**.*.*
```

```
C.pomonella-timeless         MQQCNSPLSTLT--KDVTSMSAAPENFYQIHKQKHIAAIMNFTPRPGSSFNTDVQNESKR
C.amplana-timeless           TQQCNPPMSPGLP-EEGTSMIAAPDNFYQIQKRKHLAAIMNFTPRPGSSFNTDVQTENKP
C.fagiglandana-timeless      MQQCNSPLSTLT--KDGPSMIAAPENFYQIHKQKHLASIMNFTPTPGSSFHTDVQNESKR
C.splendana-timeless         MQQCNSPLPTLA--KDGTSMIAAPENFYQIHKQKHLASIMNFTPRPGSSFNTDVQNESKR
C.strobilella-timeless       VQQCNSPMSTLTS-KHVTSMIAAPENFYQIHKHKHFVAIMNFTPRPGSSFNTDVQTESKR

C.pomonella-paratim          VQQCNPPLSTTT--KDATPTNSAPDYTYQMHKQKHIAAMMNFTPRPGSSFNTDVQNESKR
C.amplana-paratim            KQQCSSPLSTPT--QDVTSTIAAPENFYQIHKQKHLVAITNYTPRPGTSFHTDVQNESKL
C.fagiglandana-paratim       KQRCNSPLSTPP--SDVISTVTAPDNFYEIHKQKHLAAIMNFTPRPGSSFNTDVQNESNL
C.splendana-paratim          KQRCNSPLSTPT--NDVTSTITAPDNFYQIHKQKHLAAIMNFTPRPGSSFNTDVQNESKL
C.strobilella-paratim        KQQCNSPLTPPPPTKDVTSTIAAPENFYQIHKQKHVAAIMNFTPRPDSSGDTDVRNESKL
                              *.*..*:..    .   .  :**:  *:::*.**..:: *:** *.:*  ***..*.:

C.pomonella-timeless         CWLEVVQQSQDLKLTCTVG--SVLEDVEELAKSKAP------SRPAVQPAAAAPARRDVS
C.amplana-timeless           CWLELVQQSQDLQLTCTVE--SVLEDVEALTKSKAP------STSAVQQAAAAPALPEIR
C.fagiglandana-timeless      CWLEVVQQSQDLQLTCTVG--SVLKNVEELSKSKES------SSSAVQQAAA-PAGPAIL
C.splendana-timeless         CWLEVVQQSQDLQLTCTVG--SVLENVEELTKSKAP------SSSAVQQAAAAPAMPEIE
C.strobilella-timeless       CWLEVVQQSQDLQLTCTVG--SVLEDVEDLTKSKAP------STSAVQQAAAAPALPEIE

C.pomonella-paratim          SWLAVVQQSQELKLTCIVGRLSVLQDVGDLTKSKVPATVQRAASAPVLPVPFAPVLRAAP
C.amplana-paratim            SWLAVVQQSRELKLTCNVG--SVLENVEELTQSKVP---------AVQRAASAPVLPDL-
C.fagiglandana-paratim       SWLAVVQQAQELKLICNVG--RVLEDVEELTQAKVPTAVQRAASAPVLPAASAPVLQEEC
C.splendana-paratim          SWLAVVQQAQELKLICNVG--SVLEDVEELTQAKVPAAVQRAASAPVLPAASAPVLQEER
C.strobilella-paratim        SWLAVVQQSQELRLTCNVR--SVLEDLEELRQSKVPAAVQRASSAPVLPAASAPVLPTAS
                             .** :***:.:*.* * *    **:::  * ::* .         .*  ..  *.

C.pomonella-timeless         ----------------------------------------QAPCSLPPKDFIA-QL----
C.amplana-timeless           ----------------------------------------------PPEDFIA-QLESNS
C.fagiglandana-timeless      ----------------------------------------------PPKGFIA-QLETHS
C.splendana-timeless         ----------------------------------------------PPKVFIA-QLESHS
C.strobilella-timeless       --------------------------------------------IVPPKDFIA-QLETNC

C.pomonella-paratim          --------------APVLPAASALVLPAASAPILPAASTSVLLEIMPPEDFIT-QL----
C.amplana-paratim            ----------------------------------------------PPKDLVA-------
C.fagiglandana-paratim       SELEDNSSSMEDVEQQTQSKVPAAVQRAASAPVLPAGSAPVLPEVMPPKDCIA-QF----
C.splendana-paratim          ------------------------------------------------------------
C.strobilella-paratim        ------APVLPTASAPVLPTASAPVMPTASAPVLPAASAPVMPEVLPPKDFIAHQL----
```

```
C.pomonella-timeless         SELEDNNSVSETASVASDLTRMYVSDEEEKLEIAL--RPSVAANAPGDG-----DGCAGR
C.amplana-timeless           EELEDNNSVSETASVASDLTRMYVSDEEEKLEVAL--RPSGTADASGDG----EPGRAER
C.fagiglandana-timeless      EELEDNNSVSETASVASDLTRMYVSDEEEKLEIAL--RPGVAANGVAGG----SAGRAER
C.splendana-timeless         EELEDNNSVSETASVASDLTRMYVSDEEEKLEIAL--RPSVTADAIVDG----SAGRAER
C.strobilella-timeless       EELEDNNSVSETASVASDLTRMYVSDEEEKLEIALRPRPGVAANAIA-G----AVARPGS

C.pomonella-paratim          SEVKDNNSDSETESVASELIRMYVSDEEENLEIAL--QPSVTANAICDGQVEVEAGCAGR
C.amplana-paratim            QELEDNNSDIETASVASDLTRMYVSDEEEQLEIAL--RPSVTANATGDG----EAGRSVR
C.fagiglandana-paratim       SELEDNNSDSETESVASDLTRMYVSDEEEKLEIAL--RPSVTANTIGDG----EASRAER
C.splendana-paratim          SELEDNNSDSEAASIASDLTRMYVSDEEEKLETAL--RPSVTANTVGDG----ETGRADR
C.strobilella-paratim        SDLEDNNSDSETESVASDLTRMYVSDEEEKLEIAL--RSSVTANAIDGG----EAGR---
                             .:::****  *: *:**:* *********:** **  ... :*:    *      .

C.pomonella-timeless         -----------AGRAERSAAERPSVYAPTF-
C.amplana-timeless           ----------SAAE-------RPGVYAPTF-
C.fagiglandana-timeless      ----------SAAE-------RPGVYAPTF-
C.splendana-timeless         ----------SAAE-------RPGVYAPTF-
C.strobilella-timeless       TLPLSEQNQTKFSHSILRPPLRLYGDGQQLG

C.pomonella-paratim          ----------PVFRRAYRG--RRSMFLKKA-
C.amplana-paratim            ANAIGDGEAGPLGRRVIRG--RRSKCLKKT-
C.fagiglandana-paratim       ----------PL-RRVIRG--RRSNFLKKT-
C.splendana-paratim          ----------PLHRRVIRG--RRSNILKKA-
C.strobilella-paratim        ----------PLRRRVMRGRRRRSKFQKKT-
```

Figure S27: Amino acid sequence alignment of Timeless and its paralog Paratim from *C. pomonella*, *C. amplana*, *C. fagiglandana*, *C. splendana*, *and C. strobilella* were aligned using MUSCLE v3.8 and displayed in CLUSTAL format. Asterisks (*) indicate fully conserved positions, colons (:) indicate strongly conserved substitutions, and periods (.) indicate weakly conserved substitutions.
